# Contextual protein modelling reveals the multiscale organisation of kinase–substrate compatibility

**DOI:** 10.64898/2026.12.19.775411

**Authors:** Sadiyah Afroz, Arjun Ray

**Affiliations:** Department of Computational Biology, Indraprastha Institute of Information Technology Delhi, New Delhi 110020, India

## Abstract

Protein kinases recognise substrates through sequence motifs and broader protein context, yet how these features contribute to phosphorylation-site recognition and kinase specificity remains poorly understood. Here we develop KinCROSS, a structure-aware cross-attention framework, and map predicted compatibility between 383 human kinases and 464,604 candidate phosphorylation sites. Combining a retrained KinCROSS model with experimental peptide-library profiles improves discrimination of annotated phosphorylation sites over either approach alone. Across the kinome, compatibility profiles exhibit family-associated organisation, while a site-wide component accounts for 51.3% of score variance and is associated with subsequent multi-family annotation and broader phosphoproteomic detection. In retrospective evaluation, integrating KinCROSS scores with historical annotation priors increases top-decile recovery of subsequently added experimental-source annotations from 80.3% to 92.3%. Despite these improvements, kinase and family attribution remain limited, highlighting the distinction between identifying candidate phosphorylation sites and resolving their upstream regulators.

## Introduction

Protein phosphorylation is a central regulatory mechanism in cell signalling, proliferation, differentiation and metabolism. Phosphorylation of specific serine, threonine or tyrosine residues by protein kinases can alter protein activity, stability, localisation and interactions^1–3^. The human genome encodes more than 500 protein kinases^4^, and mass spectrometry has identified hundreds of thousands of phosphorylation sites, which are collated in curated resources^5;6^. Yet only approximately 5% of experimentally validated human phosphosites have been assigned to an upstream kinase ^7^, which leaves most of the phosphorylation network unresolved. Closing this gap is necessary for reconstructing signalling networks, interpreting phosphoproteomic data and understanding kinase-dependent disease mechanisms.

Kinase–substrate specificity arises from intrinsic molecular recognition and from cellular regulation. At the molecular level, recognition depends on the sequence surrounding a phosphosite and its compatibility with the kinase catalytic cleft. In cells, phosphorylation is further shaped by substrate accessibility, distal docking interactions, regulatory cofactors, recruitment and subcellular localisation ^3;8^. Peptide-library profiling has provided systematic maps of intrinsic sequence specificity: Johnson *et al*. characterised 303 human serine/threonine kinases, and Yaron-Barir *et al*. mapped the human tyrosine kinome ^9;10^. Synthetic peptides, however, probe local motifs outside their native protein context, and closely related kinases can share motif preferences while serving distinct cellular programmes. The molecular compatibility of a kinase–substrate pair is therefore distinct from the identity of the enzyme responsible for phosphorylation in a given cell.

Computational approaches address this problem from several directions. Motif- and network-based predictors, including NetPhorest, NetworKIN, GPS 5.0 and KinasePhos 3.0, combine sequence motifs with network or evolutionary information ^11–14^. Deep-learning methods such as MusiteDeep, EMBER and Phosformer learn kinase–site relationships from sequence, and Phosformer-ST uses kinase-domain and peptide inputs and incorporates experimental peptide-library information through multitask learning ^15–18^. Knowledge-graph and context-based approaches add interaction or cellular evidence ^19–21^, DeepKinZero and the DARKIN benchmark address poorly characterised kinases ^22;23^, and KinoPlex integrates predicted structures with measured recognition motifs to estimate phosphosite competency across the proteome ^7^. A recent preprint, AlphaFold Kinome, uses an AlphaFold 3-derived architecture to predict kinase–substrate interactions at serine/threonine phosphorylation sites, providing calibrated interaction probabilities and site-level confidence estimates ^24^. Protein language models, including ESM-2 and the structure-aware SaProt, now offer rich representations of sequence and local structure for such tasks ^25;26^, and have begun to be applied to phosphosite prediction ^27^. Many kinases remain poorly characterised, a gap catalogued by the Dark Kinase Knowledgebase ^28^.

Three questions remain open for proteome-scale phosphorylation prediction. First, do contextual representations learned from full protein sequences simply recapitulate local motifs, or do they operate in a complementary regime to experimentally measured peptide specificity? Second, how is the compatibility landscape organised across catalytic families and across individual phosphosites, and which patterns are shared with experimentally derived specificity profiles rather than being unique to one model? Third, how well do models generalise in candidate-site classification across held-out kinase-family labels, and how does this compare with their ability to distinguish candidate kinases at a fixed site?

Here we present KinCROSS, a cross-attention framework that combines kinase catalytic-domain and phosphosite-centred substrate representations derived from frozen SaProt sequence and 3Di structure tokens (Fig. 1). Trained on 19,757 positive kinase–site records from a curated corpus of 26,125 annotations, KinCROSS was applied to 383 human kinases and 464,604 candidate phosphorylation sites (eligible serine, threonine and tyrosine residues) in 4,007 proteins to generate an atlas of 177.9 million compatibility scores. We show that contextual modelling and peptide-library specificity are complementary (Fig. 2), that family-associated score organisation is shared across methods whereas a site-wide component distinguishes KinCROSS (Fig. 3), that this component is associated with multi-family annotation gain and cellular detection breadth (Fig. 4), that independently trained models discriminate candidate sites across withheld kinase-family labels and KinCROSS complements historical annotation priors (Fig. 5), and that fixed-site attribution remains limited in the tested models (Fig. 6).

**Fig. 1.**
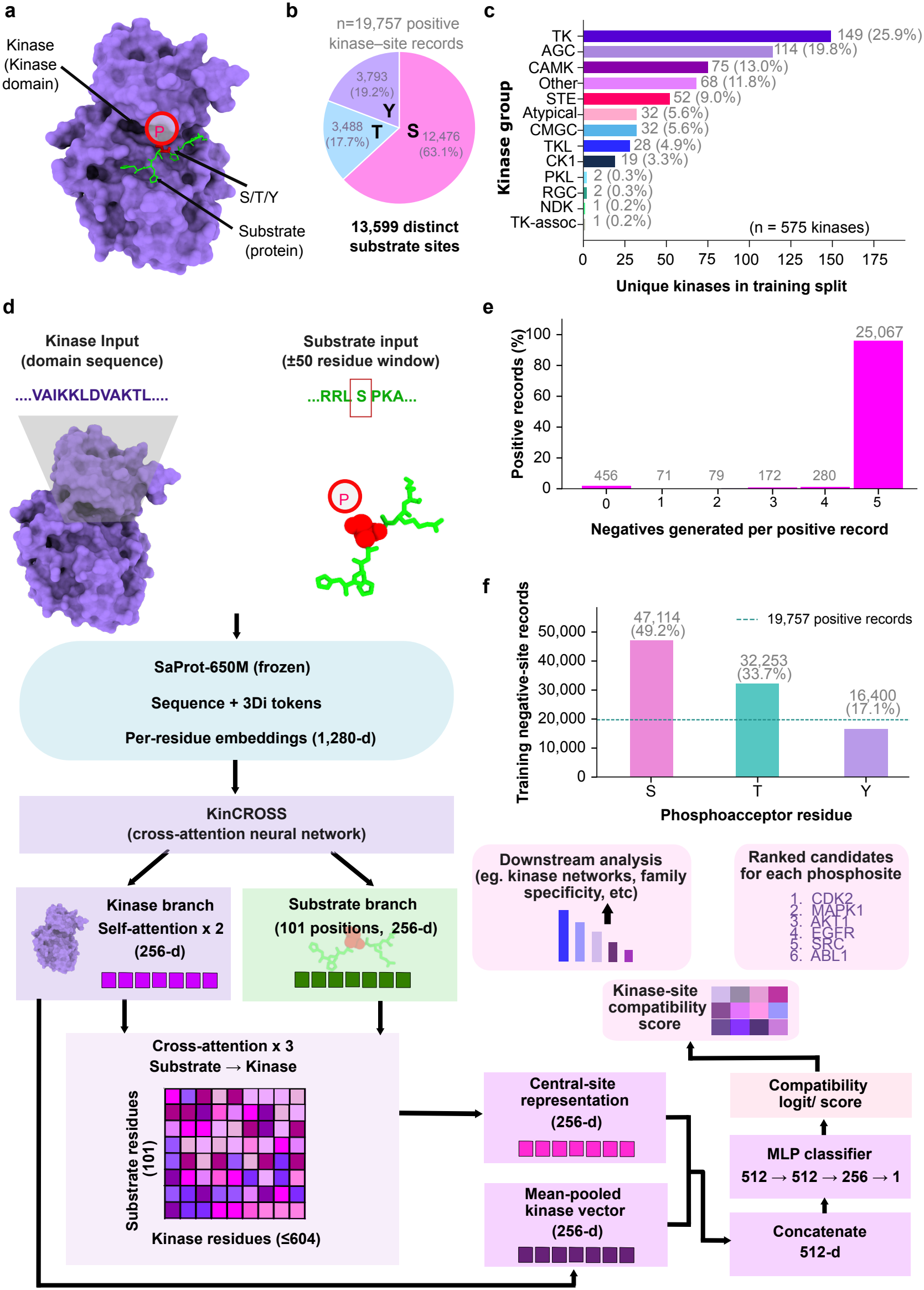
Molecular inputs, training data and KinCROSS architecture. **a,** Illustration of kinase–substrate recognition geometry using the experimental CDK2–cyclin A–peptide complex (PDB 1QMZ ^47^); the rendering is illustrative and no solved complex is required as model input. **b,** Phosphoacceptor composition of 19,757 positive training records: 12,476 serine (63.1%), 3,488 threonine (17.7%) and 3,793 tyrosine (19.2%), at 13,599 distinct substrate sites. **c,** Kinase-group representation among the 575 kinase accessions in the training partition. **d,** KinCROSS architecture. Frozen SaProt-650M sequence and 3Di embeddings (1,280 dimensions) are projected to 256 dimensions for the kinase and for the 101-residue substrate window centred on the candidate site. Two kinase self-attention layers precede three substrate-to-kinase cross-attention layers, and the central-site vector and mean-pooled kinase vector are concatenated and passed through a 512–512–256–1 head to give a compatibility logit. Candidate names and score grids are schematic and do not imply accurate fixed-site kinase attribution. **e,** Number of alternative-site negatives generated per positive record in the full corpus (26,125 records): 0–5 negatives for 456, 71, 79, 172, 280 and 25,067 records, respectively (127,200 in total). **f,** Phosphoacceptor composition of the 95,767 training negatives: 47,114 serine (49.2%), 32,253 threonine (33.7%) and 16,400 tyrosine (17.1%). The dashed line marks the total number of positive training records (19,757). Negatives are unannotated alternative positions, not demonstrated non-substrates.

**Fig. 2.**
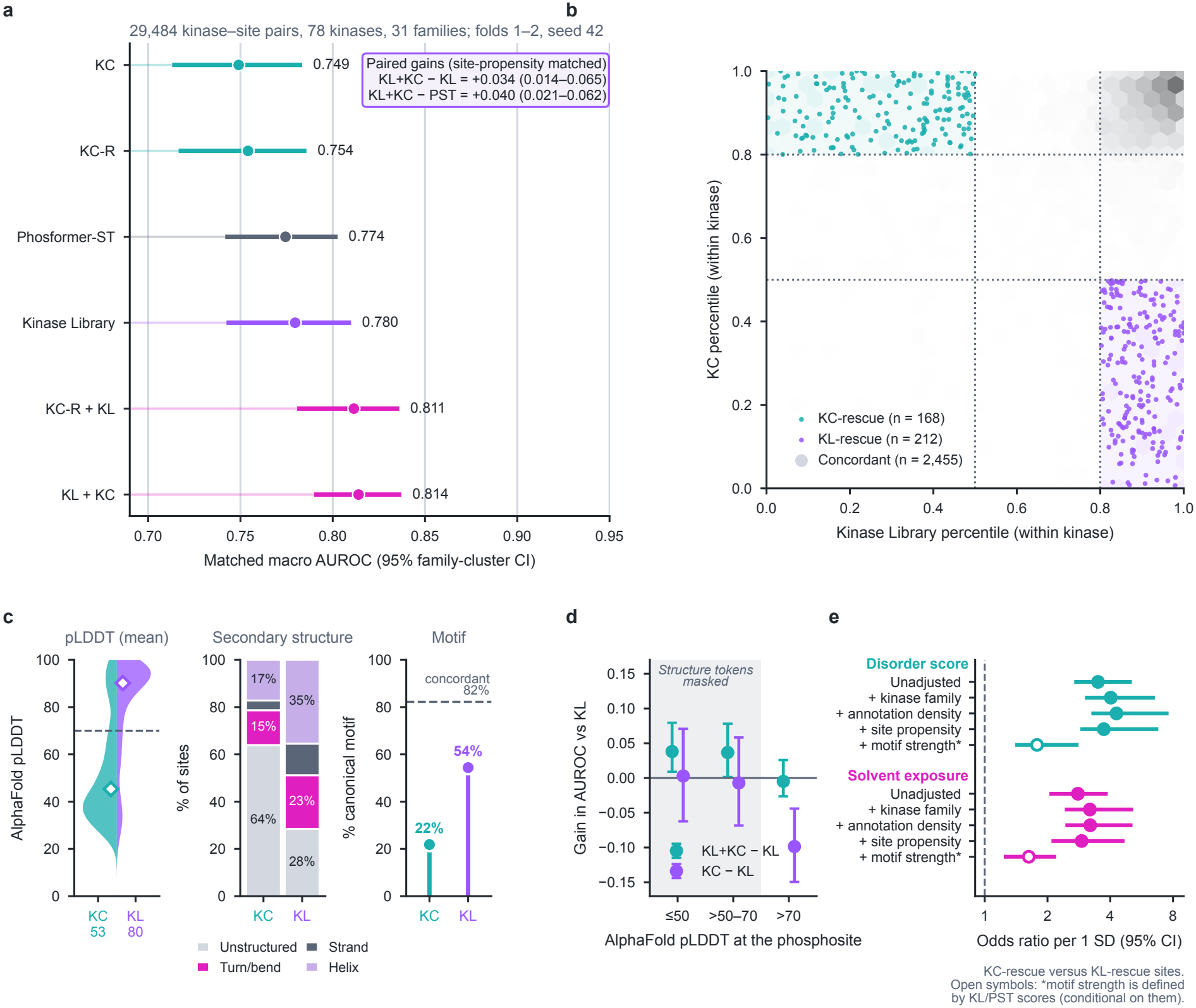
Contextual modelling and peptide-library specificity act in complementary regimes. **a,** Macro AUROC of individual and combined methods on 29,484 matched kinase–site pairs (78 kinases, 31 families), retained from 32,004 common-score pairs by requiring at least ten positive and ten negative records per kinase. KC is a newly trained KinCROSS-architecture control and KC-R is a separately trained model with an additional kinase branch and listwise objective (folds 1–2, seed 42); neither is the released ensemble. Paired improvements of KL+KC over Kinase Library (KL) and Phosformer-ST (PST) are shown with family-clustered 95% confidence intervals. **b,** Within-kinase percentile ranks of annotated positives showing concordant, KC-rescued and KL-rescued groups. Rescue denotes an annotated positive ranked at or above the 80th within-kinase percentile by one method and at or below the 50th percentile by the other, not experimental rescue of phosphorylation. **c,** Structural and motif properties of the groups (pLDDT, secondary structure, canonical group-motif status). **d,** Paired AUROC differences stratified by AlphaFold pLDDT (≤ 50, 50 < pLDDT ≤ 70, > 70). Four sites at exactly pLDDT 70 fall in the middle stratum, although their central structure tokens are not masked. **e,** Odds ratios for disorder and relative solvent accessibility (KC-rescue versus KL-rescue) under sequential adjustment. Error bars are 95% confidence intervals.

**Fig. 3.**
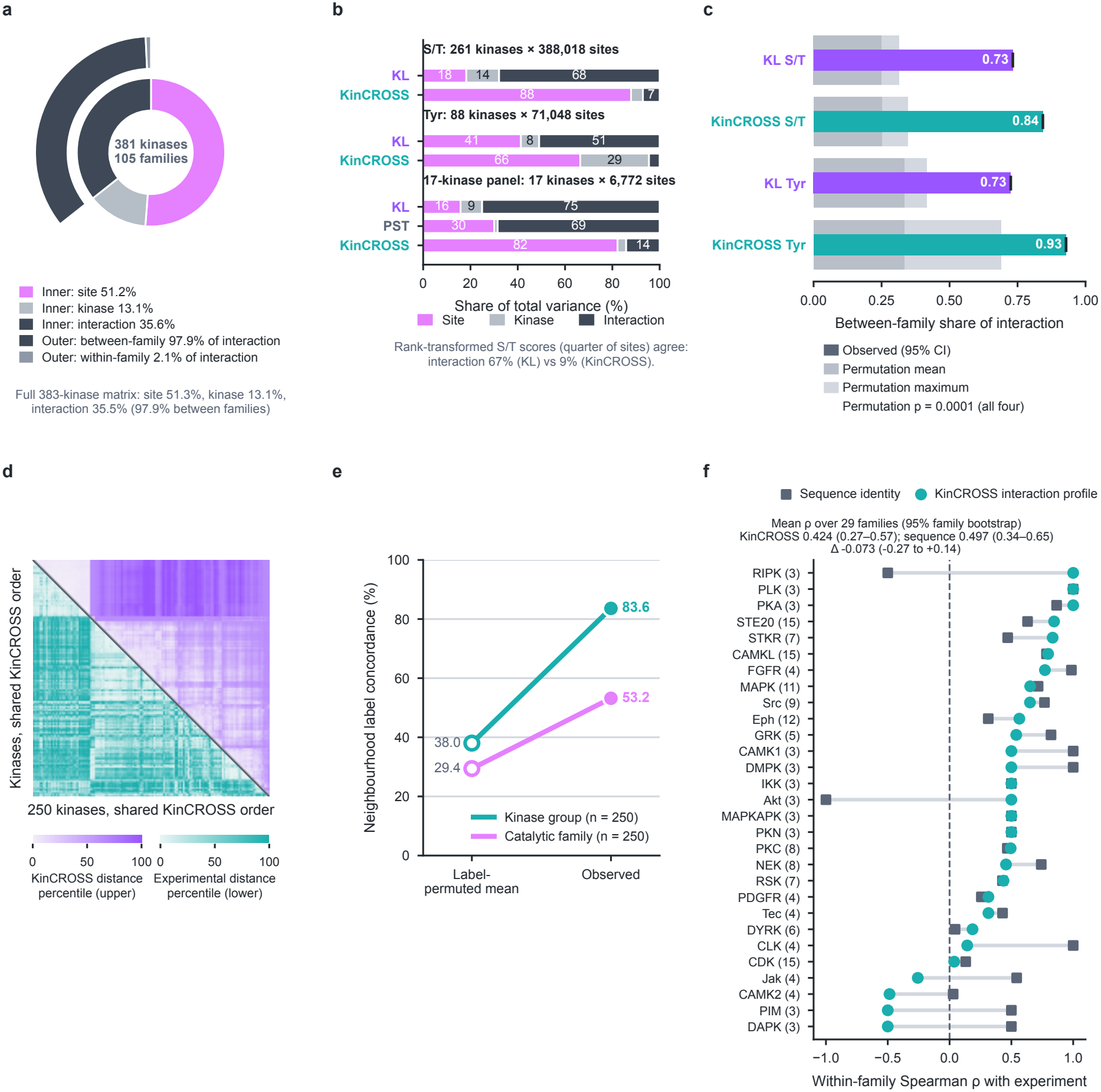
Family-associated score organisation is shared across methods, whereas sitewide compatibility distinguishes KinCROSS. **a,** Nested variance decomposition of the 381 kinases mapped to 105 families (site 51.22%, kinase 13.14%, interaction 35.65%); the outer ring splits interaction variance into between-family (97.92%) and within-family (2.08%) components. Whole-matrix shares (383 kinases) are 51.33%, 13.13% and 35.54%. **b,** Total variance shares for KinCROSS, Kinase Library and Phosformer-ST on matched Ser/Thr, Tyr and 17-kinase matrices (Control B). **c,** Between-family share of interaction variance relative to family-label permutations. **d,** Distances among 250 experimentally matched kinases in a shared average-linkage order. Upper triangle, KinCROSS correlation distance; lower triangle, experimental cosine distance. Each metric is converted to empirical percentiles over 31,125 pairs. **e,** Five-neighbour modal-label concordance for kinase groups and families versus the mean under 200 label permutations. This compares neighbourhood label organisation, not correct attribution of a kinase or family to a site. **f,** Within-family correlation of predicted and experimental distances across 29 families, compared with catalytic-domain sequence identity.

**Fig. 4.**
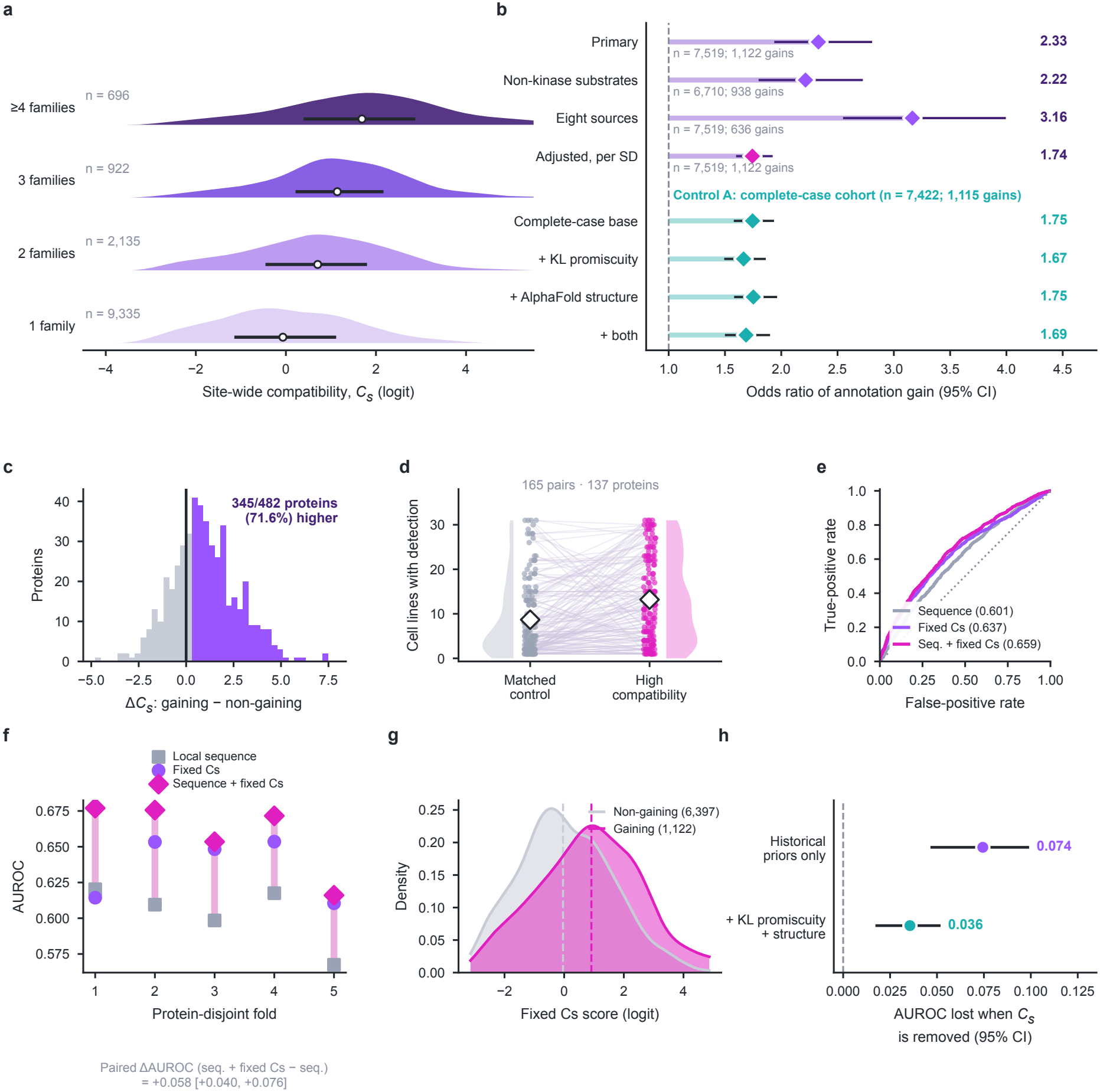
Site-wide compatibility relates to annotation breadth and cellular detection. **a,** Distribution of site-wide compatibility (*C_s_*, mean KinCROSS logit across 383 kinases) for 13,088 sites with one, two, three or at least four annotated catalytic families; dots and bars mark medians and interquartile ranges. **b,** Odds ratios (95% protein-cluster bootstrap intervals) for cross-family annotation gain. Rows give the primary cohort, non-kinase substrates, eight harmonised experimental sources and the adjusted per-s.d. estimate (purple); the complete-case Control A analysis (teal) adjusts additionally for Kinase Library promiscuity, AlphaFold structural features or both. Labels give numbers of sites and gain events. **c,** Within-protein difference in mean *C_s_* (gaining minus non-gaining sites) for 482 proteins; 345 are positive. **d,** Detection across 31 cell lines for 165 matched site pairs from 137 proteins. Connectors join matched sites, half-violins show distributions and diamonds mark means; controls may be reused. **e–g,** Local-sequence control on 7,519 single-family sites (five-fold protein-disjoint cross-validation): ROC curves (**e**), fold-wise AUROC (**f** ) and distribution of the fixed *C_s_* score for gaining and non-gaining sites (**g**) for a 27-feature sequence model (AUROC 0.601), *C_s_* alone (0.637) and their combination (0.659). The paired combined-minus-sequence difference is 0.058 (95% CI 0.040–0.076; 2,000 protein-level resamples of fixed predictions). **h,** Control A ablation: loss of out-of-fold AUROC when *C_s_* is removed from a model containing annotation priors alone (0.074) or priors, Kinase Library promiscuity and structural descriptors (0.036); bars show 95% intervals.

**Fig. 5.**
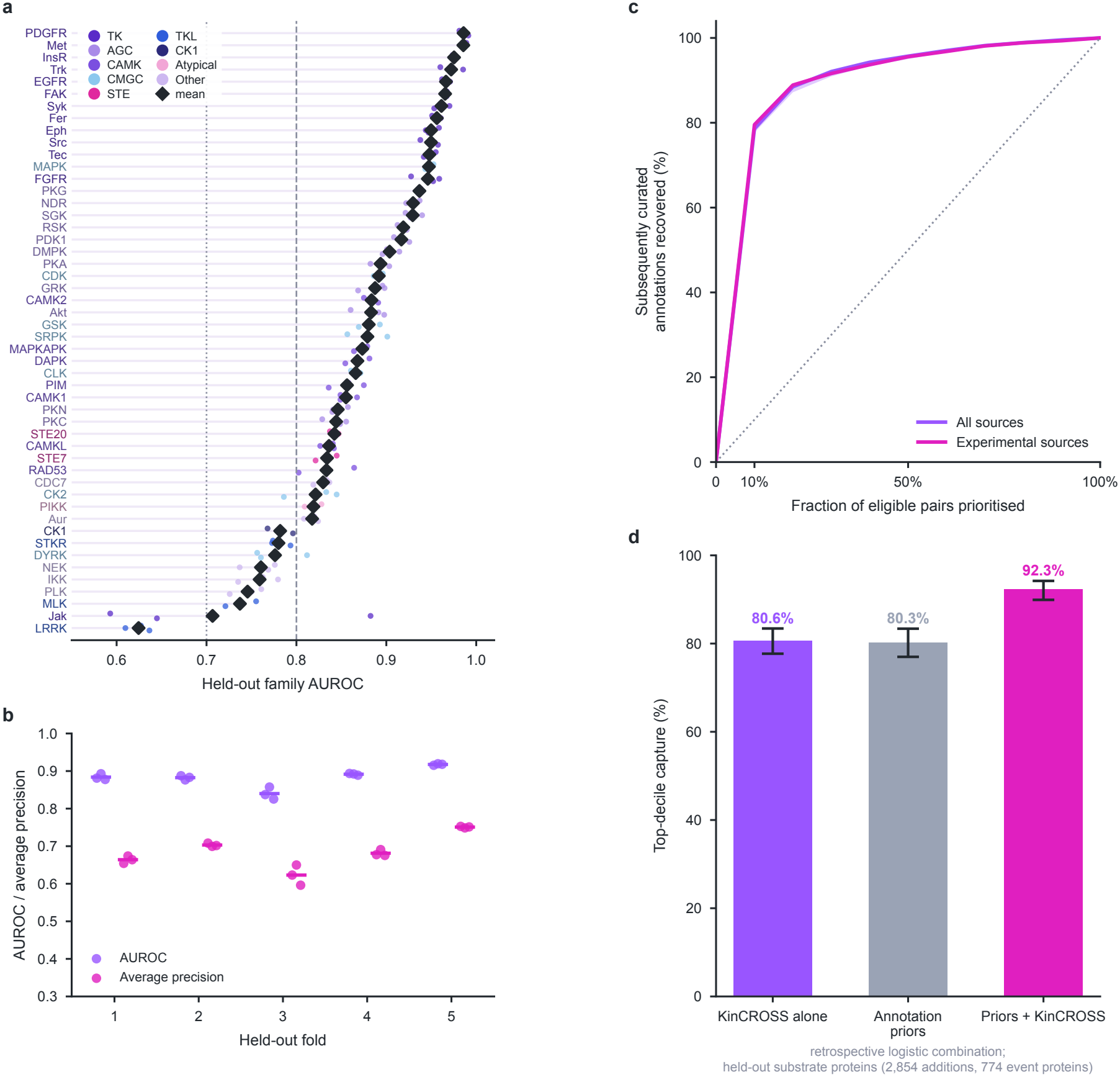
Candidate-site discrimination across held-out kinase-family labels and retrospective prioritisation. **a,** AUROC for the 50 held-out recorded family labels, ranked (small points, three seeds; diamonds, means); colours indicate Manning kinase group. Dotted and dashed lines mark AUROC 0.7 and 0.8. These summarise binary candidate-site classification within held-out recorded family labels, not family or kinase attribution accuracy. The FRK alias exception and independently trained CV implementation are described in Methods. **b,** AUROC and average precision for the five test folds (three seeds each; points, individual seeds; horizontal lines, fold means). **c,** Cumulative recovery of subsequently curated additions (all sources, purple; experimental sources, pink) as a function of the fraction of eligible pairs prioritised by KinCROSS score; the dotted diagonal is uniform recovery. Additions reflect changes in curation, not necessarily new discoveries. **d,** Top-decile capture of 2,854 held-out experimental-source additions using a retrospectively fitted combination evaluated on disjoint substrate proteins by KinCROSS alone (80.6%), January annotation priors (80.3%) and their combination (92.3%); whiskers are 95% intervals from 2,000 resamples of event-bearing proteins. The paired combination-minus-priors gain is 12.1 percentage points (95% CI 9.5–14.8).

**Fig. 6.**
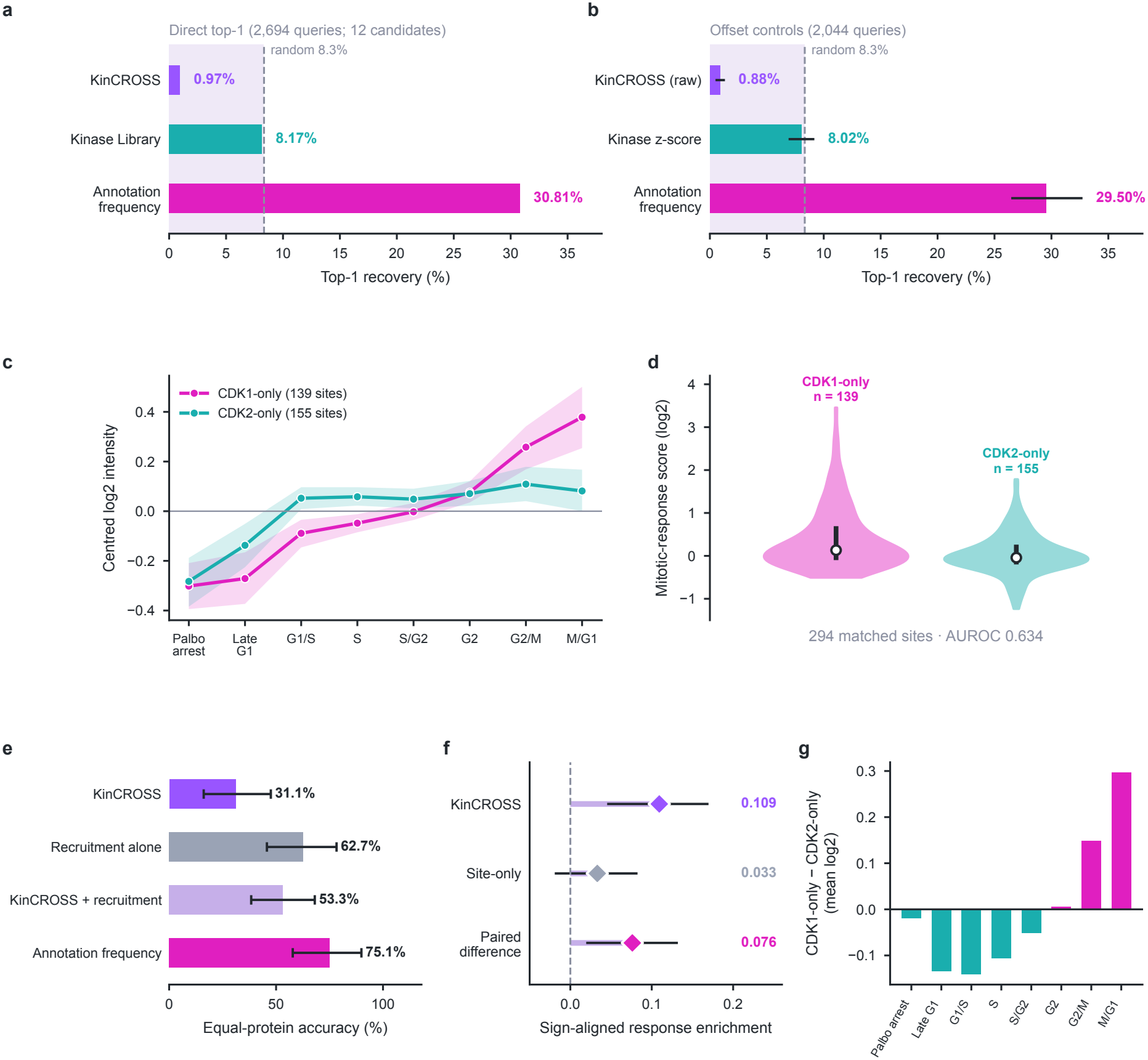
Resolution limits of fixed-site attribution and contribution of cellular context. **a,** Top-1 recovery among 12 candidates for 2,694 fixed-site queries (KinCROSS 0.97%, Kinase Library 8.17%, annotation frequency 30.81%); the dashed line is uniform chance (8.33%). **b,** Raw KinCROSS, kinase-standardised KinCROSS and annotation-frequency recovery for 2,044 atlas-covered queries from 506 proteins (95% substrate-bootstrap intervals); the dashed line is chance. **c,** Phase-resolved phosphorylation of 139 CDK1-only and 155 CDK2-only sites (centred log_2_ intensity; ribbons, pointwise 95% intervals from 2,000 protein-level resamples). **d,** Mitotic-response scores for the 294 matched sites (AUROC 0.634; the 298-site cohort in the text gives 0.635). **e,** Equal-protein accuracy of recruitment-based comparisons (124 comparisons, 40 queries, 21 proteins) for KinCROSS, recruitment alone, their combination and annotation frequency (95% substrate-bootstrap intervals). Per-protein results are in Supplementary Fig. S8. **f,** Pair-weighted sign-aligned perturbation enrichment for KinCROSS, a site-only comparator and their paired difference across 361 kinase–experiment pairs (95% kinase-cluster bootstrap intervals). Equal-kinase weighting gave a top-decile-minus-remainder enrichment of 0.081 (95% CI *−*0.001 to 0.161). **g,** Difference in mean centred log_2_ intensity between CDK1-only and CDK2-only sites in each cell-cycle phase.

## Results

### KinCROSS models kinase–phosphosite compatibility by cross-attention over catalytic domains

KinCROSS takes frozen per-residue embeddings (1,280 dimensions) from SaProt-650M, which encodes amino-acid identity together with local 3Di structural tokens. The kinase input covers up to 604 catalytic-domain residues and the substrate input a *±*50-residue window around each candidate phosphosite (Fig. 1a,d). After projection to 256 dimensions, two self-attention layers refine the kinase representation, and three asymmetric cross-attention layers allow substrate positions to attend to the kinase representation. The central-site vector is concatenated with the mean-pooled kinase representation to give a compatibility logit (Fig. 1d).

The model was developed on a curated corpus of 26,125 residue-resolved kinase–substrate annotations. The training partition contained 575 kinase accessions and 19,757 positive records at 13,599 distinct substrate sites, of which 63.1% were serine, 17.7% threonine and 19.2% tyrosine (Fig. 1b,c). Alternative phosphoacceptor positions on substrate proteins provided 95,767 negative-labelled examples, with up to five per positive record (Fig. 1e,f; Supplementary Fig. S1). These negatives are unannotated candidate sites rather than experimentally demonstrated non-substrates.

During development we evaluated alternative input representations and modelling configurations. The matched kinase-input comparison is reported below and in Supplementary Note S2.5.

We then tested how the kinase input is defined on the withheld MAPK family (19,908 candidate records, 3,338 positives). The catalytic-domain input configuration gave an ensemble AUROC of 0.929 and AUPRC of 0.752, compared with 0.907 and 0.690 for a fixed N-terminal segment of 256 residues, a difference of 0.022 AUROC (95% CI 0.017–0.027). The improvement persisted after excluding substrate proteins seen during development (ΔAUROC = 0.034, 95% CI 0.024–0.045). Because the input configurations also differed in batch size, the comparison does not isolate the effect of catalytic-domain coverage. On the same benchmark KinCROSS exceeded an additive kinase-plus-site reference that has no kinase–site interaction by 0.213 AUROC and 0.427 average precision (Supplementary Fig. S5; Supplementary Note S2.6). The compared pipelines also differed in kinase representation and substrate readout, so this result does not isolate the contribution of cross-attention.

### Contextual modelling and peptide-library specificity act in complementary regimes

To test whether contextual representations merely recapitulate local motifs, we compared benchmark-specific KinCROSS-architecture models with Kinase Library (KL) peptide-library scores and sequence-based predictors on 29,484 identical kinase–site pairs spanning 78 kinases and 31 catalytic families (Fig. 2a). A newly trained KinCROSS-architecture control model (KC) reached a macro AUROC of 0.749, against 0.754 for a separately trained model with an additional kinase branch and listwise objective (KC-R), 0.774 for Phosformer-ST (PST) and 0.780 for KL. Combining KC with KL(KL+KC) raised macro AUROC to 0.814, and KC-R with KLto 0.811, with both combinations achieving higher point-estimate macro AUROCs than the individual methods. KC and KC-R were trained for this benchmark on substrate-disjoint folds; they are not the released three-seed ensemble, and the comparison does not test how the kinase input is defined (that test is the withheld-MAPK experiment above). The gain persisted after matching for site propensity, with paired improvements for KL+KC of +0.034 AUROC over KL(95% CI 0.014–0.065) and +0.040 over PST (95% CI 0.021–0.062; Fig. 2a).

Within-kinase percentile ranks of annotated positives identified subsets of annotated positives preferentially ranked by each method (Fig. 2b). In addition to 2,455 positives ranked in the top quintile by both methods, 168 positives were rescued by contextual modelling (KC ≥ 80th percentile, KL ≤ 50th) and 212 by peptide-library scores (KL ≥ 80th, KC ≤ 50th). The two groups differed sharply (Fig. 2c). Sites preferentially ranked by KC were enriched in regions of low AlphaFold confidence and predicted disorder (mean AlphaFold pLDDT 53; 64% coil, 17% *α*-helix) and rarely matched canonical CMGC, AGC or CAMK group motifs (22%). Sites preferentially ranked by KL tended to have higher AlphaFold confidence (mean pLDDT 80; 28% coil, 35.5% *α*-helix) and retained canonical motifs more often (54%, versus 82% among concordant sites). Stratifying by AlphaFold confidence confirmed the pattern. The combination improved on KL at pLDDT ≤ 50 (+0.038, 95% CI 0.009–0.079) and at 50 < pLDDT ≤ 70 (+0.037, 95% CI 0.001–0.078), whereas at pLDDT > 70 no positive gain was resolved (*−*0.005, 95% CI *−*0.026 to 0.026) and KC alone trailed KL (*−*0.099, 95% CI *−*0.150 to *−*0.044; Fig. 2d).

SaProt masks 3Di tokens below pLDDT 70, a confidence range often associated with intrinsic disorder ^29^. For central residues below this threshold, preferential ranking cannot be attributed directly to an unmasked central-residue 3Di token. In logistic models contrasting KC-rescued with KL-rescued sites, intrinsic disorder (odds ratio (OR) 3.5 per s.d., 95% CI 2.7–5.1) and relative solvent accessibility (OR 2.8 per s.d., 95% CI 2.0–3.9) remained associated with rescue-group membership after adjustment for kinase-family effects, annotation density and site propensity; the associations attenuated after additional adjustment for motif strength (Fig. 2e). The preference for disorder held across cross-validation folds and in 23 of 27 evaluable kinases (*P* = 3 *×* 10*^−^*^4^). KC also scored negative examples more highly at lower pLDDT (slope *−*1.46), consistent with a general association of phosphorylation with disorder, which is well established^30^. These observations are consistent with a contribution from general phosphorylation and disorder propensity and contextual sequence information, but do not isolate the contribution of each feature.

Comparisons with other predictors depended on the task and cohort (Supplementary Note S11; Supplementary Fig. S13). On 8,944 common MAPK-derived Ser/Thr site-classification records (700 positives, 503 proteins, nine kinases), KinCROSS achieved an AUROC/average precision (AP) of 0.930/0.604, compared with 0.934/0.579 for KL, 0.939/0.530 for KinasePhos 3.0 (paired ΔAP = +0.074, 95% CI 0.006 to 0.138) and 0.944/0.643 for PST. PST led on its broader 13,631-record cohort (ΔAUROC = *−*0.014, ΔAP = *−*0.035). After removing 15-residue peptides that appear in KinasePhos positive-source files (10,917 records remaining), KinasePhos no longer had a raw AUROC advantage and KinCROSS retained an AP advantage of 0.083 (95% CI 0.011–0.144). On a strict 1,333-record protein-excluded subset, no pairwise superiority was resolved.

### Family-associated score organisation is shared across methods, whereas site-wide compatibility distinguishes KinCROSS

To examine how these signals are organised across the kinome, we scored 383 human kinases against 464,604 candidate phosphorylation sites in 4,007 substrate proteins (approximately 177.9 million predictions). A two-way decomposition of the logit matrix attributed 51.33% of total variance to differences between candidate sites, 35.54% to kinase–site interaction and 13.13% to differences between kinases. The site component remained substantial (49.68%) on the 407,533 sites absent from training and validation. Among the 381 kinases mapped to 105 catalytic families (51.22% site, 13.14% kinase, 35.65% interaction variance), 97.92% of the interaction variance separated families and only 2.08% lay within families (Fig. 3a).

To determine whether this structure is specific to KinCROSS, we decomposed matched score matrices for KinCROSS, KL and PST (a matched-matrix control, Control B; Fig. 3b,c). Total variance shares differed markedly. Across 261 matched Ser/Thr kinases and 388,018 sites, KL variance was dominated by kinase–site interaction (67.9% interaction versus 18.2% site), whereas KinCROSS was dominated by the site effect (87.9%). The same contrast held for 88 Tyr kinases (site variance 41.3% for KL versus 66.4% for KinCROSS) and a 17-kinase panel scored by all three methods (site variance 15.8% for KL, 30.0% for PST and 82.2% for KinCROSS; Fig. 3b), and rank-transformed Ser/Thr matrices preserved it. In contrast, the between-family share of interaction variance, assessed against family-label permutations, showed a similar predominance across methods (Ser/Thr: 73.3% for KL and 84.3% for KinCROSS; Tyr: 72.5% and 92.9%; all permutation *P* = 0.0001; Fig. 3c). Family-associated organisation of interaction scores is thus shared by experimentally derived and learned profiles, whereas a strong site-wide component is characteristic of KinCROSS in the matched comparisons.

A comparison with AlphaFold Kinome on a common matrix of 294 kinases and 99,047 serine/threonine sites supported this distinction. The site-wide component accounted for 88.1% of KinCROSS logit variance, compared with 6.2% for AlphaFold Kinome after logit transformation of its calibrated probabilities. Between-family differences accounted for 84.1% and 68.8% of their respective interaction variance. The difference in site-wide variance persisted across alternative score transformations, although differences in training and calibration may contribute to this contrast (Supplementary Note S12).

KinCROSS score-profile distances also correlated with experimentally measured peptide-specificity distances. Across 250 kinases with both predicted and experimental profiles, pairwise distances correlated with peptide-library distances (Spearman *ρ* = 0.55 over all 31,125 pairs and *ρ* = 0.524 over the 30,434 pairs from different catalytic families; Fig. 3d; Supplementary Fig. S2). Five-neighbour modal-label concordance was 83.6% at the kinase-group level (*z* = 13.9) and 53.2% at the catalytic-family level (*z* = 7.7), against 38.0% and 29.4% expected under label permutation (Fig. 3e). Within the 29 eligible families, predicted and experimental distances correlated positively in 86% of families (mean *ρ* = 0.424, 95% CI 0.268–0.566), but not more strongly than catalytic-domain sequence identity (*ρ* = 0.497; paired difference *−*0.073, 95% CI *−*0.266 to +0.136; Fig. 3f). Peptide-library profiles themselves discriminated only weakly among members of one family on matched kinase-selection queries (pairwise AUROC 0.554, 95% CI 0.515–0.605; top-1 recovery 8.2% versus 8.3% for random ranking), consistent with extensive within-family overlap.

These analyses reveal two prominent dimensions of the compatibility landscape: family-associated organisation of interaction scores and a large site-wide component (*C_s_*) that varies across candidate phosphorylation sites. Neither property establishes accurate family attribution at a fixed site.

### Site-wide compatibility is associated with multi-family annotation gain and cellular detection breadth

We defined *C_s_* as the mean KinCROSS logit of a candidate site across the 383 kinases and tested its association with documented kinase-family breadth. Among 13,088 phosphosites with curated upstream kinases (January 2026 annotations plus later additions), *C_s_* increased monotonically with the number of annotated catalytic families (one family, *n* = 9,335; two, 2,135; three, 922; four or more, 696; Fig. 4a). We then tested whether single-family sites with high *C_s_* were more likely to acquire annotations for additional families in later curation. Of 7,519 sites with exactly one family in January 2026, additional-family annotations appeared by September 2026 at 781 of 3,952 high-*C_s_* sites (19.76%; top decile across all 464,604 atlas sites) and at 341 of 3,567 remaining sites (9.56%; OR 2.33, protein-cluster 95% CI 1.94–2.81; nominal one-sided Fisher *P* = 2.4 *×* 10*^−^*^36^; Fig. 4b). Among 455,628 sites without any baseline family, annotations involving at least two families appeared at 2.07% of high-*C_s_* sites versus 0.077% of the rest (OR 27.6; Supplementary Note S6.2–S6.4).

The association was robust to controls for substrate composition, annotation provenance, motif promiscuity and structure (Fig. 4b). It persisted after excluding kinase substrates (6,710 sites; OR 2.22, 95% CI 1.80–2.73) and when restricting new annotations to eight experimental-source labels (OR 3.16, 95% CI 2.55–3.99). Adjusted for historical annotation covariates, the effect was OR 1.74 per s.d. of *C_s_* (95% CI 1.60–1.92; Supplementary Note S6.6–S6.8). In a complete-case analysis of 7,422 sites (1,115 gains; Control A), the per-s.d. association (OR 1.745) was little changed by adjustment for KL motif promiscuity (OR 1.665, 95% CI 1.49–1.86), AlphaFold pLDDT, solvent accessibility and disorder (OR 1.752, 95% CI 1.58–1.96), or both (OR 1.687, 95% CI 1.50–1.90; Fig. 4b). The estimated association was similar when *C_s_* was recomputed from the 283 kinases with development-record domain boundaries (OR 2.30, 95% CI 1.94–2.76) and persisted in each seed alone (OR 2.24, 2.32 and 1.92; all *P <* 10*^−^*^22^), although only 76–87% of the ensemble top-decile sites were also top-decile in a single seed (Supplementary Note S6.13). Within proteins, 345 of 482 proteins containing both gaining and non-gaining sites (71.6%) showed higher mean *C_s_* at gaining sites (one-sided binomial *P* = 4.7 *×* 10*^−^*^22^; Fig. 4c).

We next evaluated whether *C_s_* adds predictive value beyond local sequence, using five-fold substrate-protein-disjoint classifiers on the 7,519 single-family sites (Fig. 4e–h). A 27-feature local-sequence model reached an out-of-fold AUROC of 0.601 (95% CI 0.578–0.622), fixed *C_s_* alone 0.637 (0.611– 0.661) and their combination 0.659 (0.634–0.682; paired ΔAUROC = +0.058, 95% CI 0.040–0.076; Fig. 4e–g). In the Control A ablation, removing *C_s_* from a model that already included annotation priors, KL promiscuity and structural descriptors reduced out-of-fold AUROC by 0.036 (95% CI 0.017–0.052; Fig. 4h).

Finally, we tested whether *C_s_* corresponds to an independent measure of cellular detection breadth. In a matched analysis of 165 phosphosite pairs from 137 proteins, high-*C_s_* sites were detected in a mean of 13.19 of 31 cell lines, versus 8.68 for matched controls (standardised difference 0.440, 95% CI 0.279–0.602; Fig. 4d). A same-tryptic-peptide sensitivity analysis of 111 pairs gave a similar result (0.468, 95% CI 0.292–0.636; Supplementary Note S6.12). Together, these results associate *C_s_* with subsequent multi-family annotation and broader phosphoproteomic detection after accounting for measured sequence, motif, structural and annotation-related covariates. They do not establish biochemical phosphorylation by multiple kinase families or exclude residual ascertainment and detectability effects.

To assess whether the site-wide signal provides information complementary to structure-based prediction, we examined 6,037 initially single-family serine/threonine sites covered by both KinCROSS and AlphaFold Kinome. Adding *C_s_* to a covariate model containing the AlphaFold Kinome site-level trust score (ETD@10) increased protein-disjoint cross-validated AUROC by 0.045 (95% CI 0.027–0.063), whereas adding ETD@10 to the corresponding model containing *C_s_* changed AUROC by 0.001 (95% CI *−*0.002 to 0.004). Thus, the KinCROSS site-wide component provides complementary information for subsequent multi-family annotation (Supplementary Note S12).

### Candidate-site discrimination across held-out kinase-family labels and retrospective annotation prioritisation

To assess transfer across the kinome, we performed five-fold family-label-partitioned cross-validation, across 50 families with at least 50 positive annotations (three seeds, 15 fold–seed models, 150 family–seed evaluations; Fig. 5a,b; Supplementary Fig. S3; Supplementary Note S7.1–S7.2). The models were trained independently of the released ensemble; a known FRK family-label alias exception prevented strict biological-family exclusion (Methods). The catalytic-domain model reached a mean fold-level test AUROC of 0.883 (s.d. across folds 0.028; mean within-fold seed s.d. 0.007), compared with 0.855 for the first-256 input under identical partitions (Fig. 5b). Across families, the median AUROC was 0.880 (interquartile range 0.831–0.944), with 49 of 50 families above 0.70 and 41 above 0.80 (Fig. 5a). The ten best-performing families were all tyrosine-directed (PDGFR, Met, InsR, Trk, EGFR, FAK, Syk, Fer, Eph and Src), followed by Tec and MAPK (0.947). Performance was lowest for Jak (0.707) and LRRK (0.624). Because these benchmarks distinguish annotated sites from alternative positions on substrate proteins, they demonstrate discrimination of annotated sites from sampled alternative residues across held-out recorded family labels, not attribution of the responsible family or enzyme at a fixed site, and the prominence of tyrosine families may partly reflect phosphoacceptor composition.

We next evaluated whether KinCROSS scores retrospectively prioritise relationships added between two annotation snapshots. Between a 22 January 2026 annotation snapshot and the 28 September 2026 OmniPath release ^31;32^, 14,215 new kinase–substrate–site relationships appeared among the atlas kinases and sites, of which 6,154 had experimental support. Among 177,928,953 candidate pairs absent in January, annotation rates rose monotonically across KinCROSS score deciles. The top decile captured 78.6% of all additions and 79.6% of experimentally supported additions (about 7.9-fold over uniform selection; top-to-bottom decile ratio 166.7 for all additions; Fig. 5c; Supplementary Fig. S3a). After removing every relationship whose exact kinase–substrate–site triple occurred in any development partition (11,203 all-source and 5,837 experimental additions remaining), top-decile capture remained 77.7% (95% CI 75.4–79.7) and 79.8% (95% CI 77.8–81.9), with decile ratios of 147.5 and 137.0. On these screened sets, a baseline built from January kinase and site annotation counts captured 64.1% and 75.8%, which KinCROSS exceeded by 13.6 (95% CI 10.8–16.5) and 4.0 percentage points (95% CI 1.5–6.5; Supplementary Fig. S3b).

KinCROSS also complemented historical annotation priors. Using retrospective substrate-protein-disjoint fitting and evaluation for a logistic combination, on 2,854 screened experimental additions (774 event proteins) January priors alone captured 80.3% of additions in the top decile and KinCROSS alone 80.6%, whereas their combination captured 92.3% (paired gain over priors alone +12.1 percentage points, 95% CI 9.5–14.8; Fig. 5d). The benefit is not universal. For 120 understudied kinases (≤25 January relationships; 1,122 events across 102 target kinases), similarity-weighted motif transfer outperformed the first-256 version of KinCROSS in mean recorded-kinase percentile (0.865 versus 0.801; paired difference *−*0.064, 95% CI *−*0.081 to *−*0.046; Supplementary Note S5.10), which makes motif transfer an essential reference when annotation is sparse.

In a separate retrospective analysis restricted to the kinase–site universe shared with AlphaFold Kinome, combining historical annotation priors with predictions from both models recovered 91.9% of 2,085 held-out experimental-source additions in the top decile, compared with 89.3% for priors combined with AlphaFold Kinome and 86.8% for priors combined with KinCROSS. Adding KinCROSS to the AlphaFold Kinome combination increased recovery by 2.7 percentage points (95% CI 1.5–3.9). These results support the complementary use of the two predictors, although independence from AlphaFold Kinome’s training data could not be established (Supplementary Note S12).

Pair-level enrichment across the atlas also differs from ranking all 383 kinases at one phosphosite. Across the 5,837 screened experimental additions, the recorded kinase ranked in the top ten KinCROSS candidates in 21.9% of events (95% CI 20.5–23.3), above a site-shuffled control (5.9%) but below historical kinase popularity (35.6%). On 732 matched, overlap-screened Ser/Thr queries, mean reciprocal rank for additional-family retrieval was 0.321 for KinCROSS, 0.438 for family popularity, 0.380 for Kinase Library and 0.333 for KinoPlex. Adding KinCROSS to the fixed reference combination reduced MRR by 0.0307 (paired 95% CI *−*0.04806 to *−*0.01232; Supplementary Note S11; Supplementary Fig. S13). Thus, candidate-site discrimination and retrospective annotation prioritisation do not establish reliable attribution of the responsible family or enzyme.

### Resolution limits of fixed-site attribution and cellular context

Members of one catalytic family share recognition preferences, yet their activities in cells are further governed by timing, recruitment and localisation. We therefore evaluated the released ensemble on fixed-site attribution benchmarks and on complementary cellular measurements (Fig. 6). On a predefined benchmark of 2,694 queries with 12 candidate kinases per site, KinCROSS ranked the recorded kinase first in 26 queries (0.97%), compared with 8.17% for KL and 8.33% expected by chance (Fig. 6a).

Among 2,044 queries with complete atlas coverage, raw KinCROSS scores achieved 0.88% top-1 recovery, and a single candidate received the highest score in 1,668 queries although it was never the documented kinase (Fig. 6b). Standardising scores within each kinase raised top-1 recovery to 8.02%, close to the random-ranking reference of 8.33%, whereas historical annotation frequency recovered 29.50% on the same queries.

On a ten-candidate MAPK retrieval benchmark (231 phosphosites, 130 proteins, 324 documented answers; peptides overlapping DeepKinZero training excluded), KinCROSS achieved 6.1% Hits@1, below the 14.0% expected for random multi-answer ranking (paired difference *−*8.0 percentage points, 95% CI *−*10.7 to *−*4.3) and below a locally retrained DeepKinZero (40.7%) and its training-frequency reference (48.1%). DeepKinZero’s advantage persisted in a 45-site substrate-disjoint sensitivity analysis (Supplementary Note S11). Allowing independently supported alternative kinases to count as correct raised standardised top-1 recovery to 23.29%, close to a random expectation of 21.77%, so incomplete annotation complicates exact-attribution benchmarks but does not account for the limited paralog discrimination of the scores.

Temporal dynamics provided one orthogonal signal. CDK1 and CDK2 have overlapping catalytic preferences but distinct roles in cell-cycle progression. In phase-resolved phosphoproteomic data from palbociclib-synchronised RPE-1 cells, 298 sites were annotated exclusively to CDK1 (141) or CDK2 (157). CDK1 sites had higher mitotic-response scores than CDK2 sites (0.381 versus 0.037; difference 0.344; Mann–Whitney AUROC 0.635, *P* = 3.1 *×* 10*^−^*^5^), and accounting for clustering within proteins gave a mean difference of 0.291 (95% CI 0.150–0.441; protein-label permutation *P* = 0.0002). On the 294 sites that were sequence-valid and present in the atlas (139 CDK1-only, 155 CDK2-only; AUROC 0.634), temporal information classified 57.1% correctly, KinCROSS alone 48.3% and their combination 53.1%. CDK1-only sites diverged from CDK2-only sites in the late phases (G2/M and M/G1; Fig. 6c,d,g).

Molecular recruitment provided a second dimension. Using cyclin-docking measurements from the SIMBA dataset^8^, we evaluated 124 fixed-site kinase-comparison pairs from 40 queries and 21 substrate proteins (Fig. 6e; Supplementary Fig. S8). KinCROSS reached a substrate-weighted pairwise accuracy of 31.1%, recruitment alone 62.7% and their combination 53.3%. Adding recruitment improved on KinCROSS alone by 22.2 percentage points (95% CI 8.5–36.1) but remained below recruitment alone and below a leave-site-out annotation-frequency baseline (75.1%; substrate-level permutation *P ≈* 0.135). Exploratory analyses with earlier model versions similarly found that subcellular localisation outperformed KinCROSS on selected MAPK, EGFR-family and CDK comparisons; these were not repeated with the released ensemble and are reported in Supplementary Note S11.

Finally, we tested whether predicted compatibility was associated with directional phosphorylation responses after kinase perturbation. Across 361 kinase–experiment pairs (193 experiments, 73 kinases), the top compatibility decile showed larger sign-aligned phosphorylation changes than remaining measured sites (difference 0.109, kinase-cluster 95% CI 0.045–0.170 with pair weighting; 0.081, 95% CI *−*0.001 to 0.161 with equal kinase weighting). KinCROSS gave stronger directional enrichment than a site-only ranking on identical observations (paired difference 0.076; kinase-cluster 95% CI 0.020–0.132; experiment-cluster 95% CI 0.024–0.134; Fig. 6f). This supports an association with perturbation responses beyond general site propensity, without establishing direct phosphorylation; the paired advantage was not resolved under publication-level resampling (Supplementary Note S4.10). Together, these analyses show that family-associated score organisation and associations with perturbation responses do not establish reliable fixed-site attribution. Cellular timing, docking and localisation provide candidate complementary signals, although the tested combinations did not consistently exceed the strongest standalone reference.

### A resolution-aware atlas of kinase–substrate compatibility

The released resource covers 397 human kinases and 464,604 candidate phosphorylation sites (184,447,788 predictions). The primary atlas contains 177,943,332 predictions for 383 kinases scored with the catalytic-domain ensemble. Fourteen kinases lacking a complete catalytic-domain representation were scored with the first-256-residue configuration and are flagged separately. (The 177,928,953 pairs analysed in the temporal study are those among them that were absent from the January reference.) The outputs support queries at three resolutions without assuming that the top-ranked enzyme is the acting kinase. Across families, compatibility profiles exhibit family-associated organisation (97.92% of interaction variance separates families), without establishing accurate family attribution. Individual-kinase scores can be explored alongside motif and cellular-context evidence, but the released scores do not reliably identify the responsible kinase at a fixed site. At the candidate-site level, *C_s_* and its percentile summarise model-derived site-wide compatibility without requiring a specific kinase assignment (Fig. 4). To give empirical context, scores are mapped to the frequencies of later annotation observed in the January–September 2026 analyses (for example 19.76% versus 9.56% for high- versus low-*C_s_* sites), which describe curation rates and not calibrated probabilities of phosphorylation (Supplementary Notes S6.3 and S9.7). An internal web server was developed to support atlas lookup, precomputed scores for 20,360 canonical human proteins and live scoring for supported kinase–protein inputs (Methods).

Exploratory analyses illustrate use of the atlas with independent data. A low-dimensional embedding of the kinase–site interaction profiles reflects family structure and associates with *C_s_* (Supplementary Figs S6 and S9). In breast-tumour phosphoproteomes from 121 CPTAC patients ^33^, six kinases were evaluable and, using the released model, EGFR-associated sites showed modest directional concordance (54.3% of 2,324 sites; binomial FDR-adjusted *P* = 4.5 *×* 10*^−^*^5^; 30 individually significant sites). RAF1 and SRC also passed the pre-specified binomial test, although their results depended on how transcript abundance was summarised. None of the three kinases remained significant under tumour-group permutation accounting for site dependence (EGFR permutation *P* = 0.058; Supplementary Note S10). In a matched variant cohort, pathogenic substitutions produced modestly larger shifts in compatibility profiles than benign ones (749 of 1,260 sites; paired *d_z_* = 0.114; Supplementary Note S8; Supplementary Fig. S11). These analyses are exploratory and do not establish catalytic activity or mechanism.

## Discussion

KinCROSS provides a quantitative view of kinase–phosphosite compatibility at three resolutions (the phosphosite, the catalytic family and the individual enzyme) and clarifies how contextual protein modelling complements peptide-library specificity. On 29,484 substrate-disjoint pairs, combining the retrained KinCROSS-architecture control with Kinase Library profiles reached a macro AUROC of 0.814, exceeding either alone after site-propensity matching. Across the atlas, site-wide differences account for 51.33% of score variance, while 97.92% of interaction variance separates catalytic families. The main contribution is a resolution-aware map of phosphorylation compatibility, together with direct tests of where its predictions are informative.

On the matched benchmark, peptide-library scores performed better for higher-confidence, canonical-motif contexts, whereas the retrained KinCROSS-architecture control preferentially ranked annotated sites in regions of lower AlphaFold confidence and less canonical motifs. Because SaProt masks 3Di tokens below pLDDT 70, the contribution of unmasked central-residue structural tokens cannot explain this pattern at low-confidence central residues. Contextual sequence information and general phosphorylation propensity are plausible contributors, but the comparison does not isolate their effects.

Cross-method variance decomposition distinguishes shared family-associated score organisation from model-dependent variance structure. Total variance shares differ markedly, with KinCROSS showing a much larger site-wide component than KL or PST, but between-family dominance of the interaction term is observed across the compared methods relative to family-label permutations. This agrees with evolutionary conservation of catalytic-cleft preferences ^3;4;9;10^. Predicted and experimental distances also correlated within 29 families, although predicted distances did not outperform catalytic-domain sequence identity.

The site-wide component provides additional statistical information about later annotation breadth and cellular detection beyond the measured covariates. Among 7,519 initially single-family sites, additional-family annotations occurred at 19.76% of high-compatibility sites and 9.56% of the remainder, and the association survived protein-level adjustment, exclusion of kinase substrates, harmonised experimental sources, within-protein pairing and complete-case adjustment for motif promiscuity and structure (OR 1.687; Control A). These analyses associate site-wide compatibility with documented kinase-family breadth and multi-cell-line detection, without establishing direct multi-family phosphorylation or ruling out residual ascertainment effects. The site-wide summary also contributed information about subsequent multi-family annotation beyond AlphaFold Kinome’s site trust score on the shared Ser/Thr cohort. Together with the improvement in retrospective prioritisation obtained by combining the two models, this supports complementary predictive information rather than superiority in individual-kinase attribution (Supplementary Note S12).

The fixed-site benchmarks define the boundary between molecular compatibility and cellular enzyme identity. Raw KinCROSS top-1 recovery was 0.97% against 8.33% for random ranking, and kinase-wise standardisation raised top-1 recovery to 8.02% on the atlas-covered subset, still close to random ranking (8.33%). We therefore recommend reporting candidate-site classification, family attribution and exact-kinase ranking separately, with matched candidate pools, annotation-frequency references and overlap controls. Cellular measurements point to productive directions: temporal dynamics distinguished CDK1 and CDK2 substrate populations, and docking recruitment improved selected comparisons relative to KinCROSS alone, although no combination consistently beat the stronger standalone reference. These results motivate models that represent when and where enzymes meet substrates.

Task-specific comparisons further define utility. AlphaFold Kinome performed better than KinCROSS on the matched kinase-attribution benchmarks, whereas combining both predictors improved retrospective annotation prioritisation (Supplementary Note S12). Phosformer-ST outperformed KinCROSS on its broader cohort, whereas KinCROSS gained an average-precision advantage over KinasePhos 3.0 after excluding overlapping positive peptides. On the retrieval tasks tested, DeepKinZero and annotation-frequency references outperformed KinCROSS. We therefore report performance task by task, alongside the separate +12.1-percentage-point gain from combining KinCROSS with historical priors for retrospective prioritisation.

A matched experimental benchmark would be the natural next step: competing paralogs perturbed separately in one cellular background, with native phosphosites measured under common conditions. Acute selective inhibition or degradation with target-engagement readouts and early time courses, plus rescue with active versus catalytically inactive constructs, would help separate direct enzymatic effects from downstream signalling and compensation. Complementary localisation and recruitment measurements would define regulatory context, and biochemical validation of selected pairs would link cellular dependency to direct phosphorylation.

Several limitations apply. Curation is incomplete and uneven, and retrospective annotation gain cannot establish prospective discovery. Comparisons with AlphaFold Kinome used released calibrated predictions on shared Ser/Thr sites and kinases; its training and test identifiers were not available, so independent head-to-head generalisation could not be established. Differences in calibration and training objectives may contribute to the observed variance structure (Supplementary Note S12). Individual-site rankings depend on the kinase panel and on seed variation. Negative labels are unannotated sites rather than verified non-substrates, and the cross-validation negatives were generated before partitioning. This annotation-informed sampling may favour general phosphorylation propensity, phosphoacceptor composition and detectability; it does not establish how much of the site-wide score component reflects intrinsic kinase recognition. The family-label cross-validation also contains the FRK alias exception and differs from the released ensemble in masking. Masked 3Di tokens below pLDDT 70 limit structural interpretation. Phosphoproteomic perturbation data include indirect effects and do not provide ground truth for direct attribution. Motif transfer outperformed the first-256 version of KinCROSS for understudied kinases, and a matched comparison with the final model was not possible. Overall, KinCROSS offers a framework for studying biophysical regimes, family organisation and site-wide breadth of predicted phosphorylation compatibility, and its predictions are best used as testable hypotheses. Future work should test whether integrating intrinsic compatibility with temporal, docking and spatial information improves attribution of cellular phosphorylation.

## Methods

### Training data

KinCROSS was developed on 26,125 curated, residue-resolved positive kinase–substrate–phosphosite annotations. Each record comprised kinase and substrate identifiers with the phosphorylated residue and position. An additional 7,503 protein-level relationships without assigned sites were excluded from site-resolved supervision, and a later compilation of 42,705 exact-site annotations was not used for training. Identifiers were standardised to UniProt accessions^34^, and stored residue positions were checked against the substrate sequence. Source tables used zero-based coordinates, which the model inputs used directly; positions were converted to one-based only when joining to the public atlas and annotation references. Among test-positive records mapped to the September atlas, all 2,154 checked residues agreed with the reference sequence. Initial preprocessing removed duplicate records, detected sequence mismatches and entries with kinase mean pLDDT below 70. A subsequent coordinate audit identified nine retained negative training records with discrepancies relative to the stored sequence tables, arising from sequence truncation or apparent sequence-version differences (Supplementary Note S1.3).

Negative examples were alternative serine, threonine or tyrosine positions on the same substrate protein, sampled without replacement (up to five per positive record, seed 42) from sites represented in the historical site table, excluding any position annotated as positive for any kinase in the corpus, and deduplicated globally. Fewer than five negatives were available for some records and shortfalls were not padded. In the whole corpus, 0–5 negatives were generated for 456, 71, 79, 172, 280 and 25,067 records, respectively (127,200 negatives in total). Negative labels denote unannotated positions and were not interpreted as experimentally established non-phosphorylation.

### Protein representations

Kinases and substrates were represented with SaProt-650M^26^, which integrates amino-acid sequence with 3Di tokens. Structures were taken from the AlphaFold Protein Structure Database^35;36^ in February 2026 (archived files carry a model creation date of 1 August 2025, AlphaFold release 6; of the 4,007 atlas substrates, archived release-6 files were available for 3,995, of which 3,961 matched the recorded input hashes and 34 differed; 12 lacked archived counterparts; the database release used to generate the original training embeddings was not recorded) and converted to 3Di tokens with Foldseek ^37^. Per-residue embeddings (1,280 dimensions) were extracted and cached, and the SaProt encoder was kept frozen throughout. Only the first AlphaFold fragment (F1) of each protein was used, so structural coverage may be incomplete for long proteins. Kinase inputs spanned the annotated catalytic domain (up to 604 residues). Of the 383 atlas kinases, 283 used boundaries available in the development records and 100 used additional boundaries defined for inference and absent from all development partitions. Of 635 kinases in the development partitions, 37 lacked a supported domain boundary and were represented by their first 256 residues; 14 further atlas kinases lacking a domain boundary were scored with this first-256 configuration and reported separately. Substrate inputs were 101-residue windows centred on the candidate residue, padded at protein termini.

### Model architecture and training

Kinase and substrate embeddings were projected from 1,280 to 256 dimensions with linear layers and layer normalisation. Sinusoidal positional encodings were added, with the candidate residue at index 50 of the substrate window. The kinase stream passed through two self-attention layers with eight heads, following the transformer design ^38^, and its mean-pooled output formed a global kinase vector. Three cross-attention layers (eight heads, pre-layer normalisation, residual connections) allowed substrate positions to attend to the kinase representation. Only the central substrate-token output enters the prediction head. Neighbouring sequence information is encoded in the contextual SaProt embedding; the downstream module does not directly mix substrate-window tokens. This central vector was concatenated with the global kinase vector and passed to a 512–512–256–1 multilayer perceptron producing a compatibility logit. Dropout was 0.15, and the trainable module had 5,133,057 parameters.

The objective combined weighted binary cross-entropy with supervised contrastive learning^39^ on the global kinase vector, *L* = *L*_BCE_ + 0.3 *L*_SupCon_ (temperature 0.07, using Manning kinase-group labels; kinases without a group were excluded from the contrastive term only). The positive-class weight was the negative-to-positive ratio capped at 5.0 (about 4.85 for the main training set). Negative examples were weighted 1.0 during three warm-up epochs and 0.5 thereafter. Training used AdamW^40^ (learning rate 3 *×* 10*^−^*^4^, weight decay 10*^−^*^4^, batch size 256) for at most 60 epochs with three warm-up epochs, cosine decay to 10*^−^*^6^, gradient clipping at 1.0, mixed precision and early stopping (patience 12). Three models were trained with seeds 42, 43 and 44, with checkpoints selected on the validation partition at epochs 5, 3 and 8. Ensemble sigmoid-transformed scores were the mean of the seed-wise sigmoid outputs, 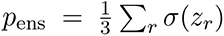, and ensemble logits were *z*_ens_ = log(*p*_ens_/(1 *− p*_ens_)).

### Evaluation design

The main evaluation withheld whole catalytic families. Kinases were assigned to partitions by Manning family ^4^, with the CDK family (31 kinases) reserved for validation and checkpoint selection and the MAPK family (29 kinases) for testing. The data comprised 115,524 training examples (19,757 positives), 17,893 validation examples (3,030 positives) and 19,908 test examples (3,338 positives). Family exclusion applies to kinase identity, and substrate and site disjointness were not imposed in this protocol. Kinase-disjoint, substrate-disjoint and combined holdouts were used during development and are reported separately.

For family-label cross-validation, 50 of 111 Manning families with positive annotations had at least 50 positives (25,228 of 26,125 records); the remaining 61 families stayed in training. Families were allocated to five folds in two passes (tyrosine- and serine/threonine-directed families separately, by descending positive count) to balance phosphoacceptor composition. For each iteration one fold was used for testing and the next for validation. The five test folds contained 11, 11, 10, 9 and 9 families. Models used seeds 42–44 (15 fold–seed models, 150 family–seed estimates), were initialised independently and followed the same architecture, loss and checkpoint rules as the main model. Negatives were generated before partitioning and were not regenerated per fold, so this protocol uses annotation-informed negative sampling rather than independently repeated negative sampling. Partitions were disjoint by recorded family label, but mouse FRK (Q922K9; SFK-Src, 12 training rows including two positives) and human FRK (P42685; Src, 54 held-out rows) were assigned to different labels. In addition, padded kinase positions were not masked in the cross-validation self-attention implementation (Supplementary Note S7). Stress tests withholding seven CMGC or 13 TK families, a contrastive-loss ablation (folds 0, 2 and 4, seed 42) and a cross-organism analysis are described in Supplementary Notes S7.4–S7.6; they do not establish transfer to unseen kinase groups or to non-human proteomes.

### Comparison with peptide-library specificity and biophysical stratification

Models were compared on a substrate-disjoint benchmark using folds 1 and 2 of the five substrate-disjoint folds and seed 42. The full common-score cohort comprised 32,004 pairs (152 kinases, 35 families, 4,763 positives). Restricting to kinases with at least ten positive and ten negative records retained 29,484 pairs (78 kinases, 31 families, 4,487 positives) for the macro-AUROC comparison. KC checkpoints were selected using validation matched macro AUROC, corresponding to epochs 3 and 8 in folds 1 and 2, respectively. Methods were KC (a newly trained KinCROSS-architecture control on the benchmark folds), KC-R (a separately trained model with an additional kinase branch and listwise objective), PST (using the official checkpoint with peptide–kinase-domain inputs), KL scores and combinations that used the unweighted mean of pooled percentile ranks (KL+KC and KC-R+KL; tied scores received average ranks). No fusion weights were fitted on evaluation data. Discrimination was measured as macro AUROC after matching for site propensity (a kinase-identity-independent L2-regularised logistic regression on the one-hot *±*25-residue sequence window, with a tyrosine-kinase indicator and its interactions with the window, fitted on the training records of each fold; benchmark rows were matched on deciles of its output), with 95% confidence intervals from family-clustered bootstrap resampling. Positives were grouped by within-kinase percentile ranks of KL and KC (concordant: both ≥ 0.8, *n* = 2,455; KC-rescue: KC ≥ 0.8 and KL ≤ 0.5, *n* = 168; KL-rescue: KL ≥ 0.8 and KC ≤ 0.5, *n* = 212). Each site was annotated with AlphaFold pLDDT, DSSP secondary structure ^41^, intrinsic disorder, relative solvent accessibility and canonical group-motif status for CMGC, AGC and CAMK substrates. Paired AUROC contrasts were stratified by pLDDT (≤ 50, 50 < pLDDT ≤ 70, > 70). Four sites with pLDDT exactly 70 were included in the middle stratum. Structural annotations (pLDDT, solvent accessibility, disorder and secondary structure) were obtained from the KinoPlex structural atlas ^7^. Of the 29,484 kinase–site pairs, 7,141 (representing 5,973 sites across 542 substrates) lacked these annotations and were excluded from structure-stratified analyses but retained in the overall benchmark. Logistic regressions contrasting KC-rescued with KL-rescued sites estimated standardised odds ratios for disorder and solvent accessibility under sequential adjustment for family effects, annotation density, site propensity and motif strength, supplemented by per-kinase sign tests (27 kinases) and regression of KC percentile on pLDDT among negatives.

### Atlas construction and variance decomposition

The three-seed ensemble was applied to a fully crossed matrix of 383 catalytic-domain kinases and 464,604 candidate phosphorylation sites (177,943,332 scores). Fourteen kinases were additionally scored with the first-256 configuration (184,447,788 predictions across 397 kinases) and kept separate. Variance analyses used the 383-kinase matrix on the ensemble-logit scale. For logit *z_ks_* of kinase *k* and site *s*, *z_ks_* = *µ* + *α_k_* + *β_s_* + *γ_ks_*, with *µ* = *z̄*_··_, *α_k_* = *z̄*_k·_ − µ, *β_s_* = *z̄*_·s_ − µ and *γ_ks_* = *z_ks_ − z̄*_k·_ − *z̄*_·s_ + *z̄*_··_. In this balanced design the components are orthogonal, so total variance partitions additively. The interaction term was further split into between-family and within-family parts using family assignments for 381 of the 383 kinases (105 families; two unmapped accessions were excluded from this step only). Twenty-eight families contained a single kinase and therefore contributed no within-family interaction variance by construction. The reported between-family share is a fraction of interaction variance, pooled across kinase–site cells. Site-wide compatibility was 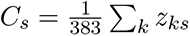, which equals the site main effect up to the grand mean, and was converted to percentiles across the 464,604 sites. Sensitivity analyses recomputed *C_s_* per seed and without the 100 kinases outside the development partitions (283 kinases). For Control B, the decomposition was repeated on matched matrices for KinCROSS, KL and PST: 261 Ser/Thr kinases over 388,018 sites, 88 Tyr kinases over 71,048 sites and a 17-kinase panel over 6,772 sites, with a rank-transformed Ser/Thr sensitivity analysis on one quarter of sites. The between-family share of interaction variance was compared with family-label permutation nulls (*P* = 0.0001) and bootstrap intervals.

### Comparison with experimentally measured specificity

Experimental profiles were position-specific scoring matrices (15 positions *×* 20 amino acids) from the Ser/Thr and Tyr kinome atlases ^9;10^, which were not used in training. Matching on UniProt accessions gave 250 kinases with both predicted and experimental profiles. Predicted specificity was the interaction profile *γ* across all sites, standardised by kinase, and distances were one minus the Pearson correlation. Experimental distances were cosine distances between flattened 300-dimensional matrices. For each kinase we identified five nearest neighbours in each distance matrix and compared the modal Manning group and family labels, using 200 label permutations as a null.

Within families with at least three profiled kinases (29 families), Spearman correlations between predicted and experimental distances were summarised with 2,000 family-level bootstrap replicates. Catalytic-domain sequence identity was used as a reference, and average-linkage hierarchical clusterings were compared by cophenetic correlation.

### Annotation-gain analyses

Annotation references retrieved on 22 January 2026 and 28 September 2026 (OmniPath^31;32^) were standardised to UniProt accessions and one-based coordinates. Kinases were mapped to catalytic families (381 of 383 mapped; P0C264 and Q9BVS4 excluded from family-set construction only) and self-phosphorylation records were excluded. Cross-family gain was defined as acquisition of a kinase from a family not represented among a site’s January annotations. The primary cohort comprised 7,519 sites with exactly one family at baseline, divided at the 90th percentile of *C_s_* across all scoreable sites. We compared second-family acquisition with a one-sided Fisher exact test. The 455,628 sites without baseline annotation were analysed for acquisition of at least two families. Robustness analyses excluded kinase substrates (6,710 sites), restricted new annotations to experimental sources, recomputed *C_s_* per seed and for the 283-kinase panel, and used unpenalised logistic regression with standardised *C_s_* and four protein-level covariates (number of atlas sites on the protein, number with January annotation, number of January families, and kinase-substrate status), with 500 protein-level bootstrap replicates. In a within-protein analysis of 482 proteins with both gaining and non-gaining sites, the share with higher mean *C_s_* at gaining sites was tested against 0.5 (one-sided binomial). For Control A, a complete-case cohort of 7,422 sites (1,115 gains) with complete structural and peptide-library annotation was analysed with logistic models adjusting sequentially for annotation covariates, KL promiscuity (breadth of high-scoring kinases), AlphaFold features (pLDDT, solvent accessibility, disorder) and both. Incremental value was quantified as the out-of-fold AUROC lost when *C_s_* was removed (five-fold substrate-disjoint cross-validation).

The local-sequence control used windows of up to seven residues on each side with 27 features (20 amino-acid fractions, three central S/T/Y indicators, a +1 proline flag, K/R flags at *−*3 and *−*2, and window length). Five-fold grouped cross-validation by substrate accession (seed 20261120) gave one held-out prediction per site; each fold fitted its own scaler and L2 logistic regression (*C* = 1, no class weighting, no hyperparameter search). A second model added *C_s_*, and fixed *C_s_* was evaluated directly. Intervals and paired differences used 2,000 protein-level bootstrap resamples of fixed predictions, without refitting, and therefore exclude training uncertainty.

Cellular detection breadth was analysed with the phosphoproteome atlas of Koenig *et al*.^42^. Training and validation sites and baseline-annotated sites were excluded; PC3 and SCC25 data and DLD1 pervanadate samples were removed; eligible sites were singly phosphorylated with localisation probability ≥ 0.99 and an exact match between the 15-residue window and the reference sequence. Each high-*C_s_* site was matched to the nearest eligible control on the same protein and phosphoacceptor residue (controls could be reused), requiring differences of at most 0.5 s.d. in pLDDT, solvent accessibility, packing density within 10 Å, log-transformed historical observation count, median control intensity, tryptic peptide length, mean hydropathy, K/R/H count and number of other S/T/Y residues. A site was detected in a cell line when intensity was positive in at least three of four control replicates. Detection breadth was compared across 165 pairs from 137 proteins (165 distinct high-compatibility sites and 152 distinct control sites; ten controls were reused across 23 pairs), with protein-level resampling, and in a sensitivity analysis of 111 pairs from the same tryptic peptide. The matched high-compatibility sites represented 165 of 10,133 eligible high-compatibility sites; inference therefore pertains to the matched subset. The standardised difference is the paired mean difference divided by the s.d. in the eligible cohort.

### Temporal and ranking evaluations

Relationships present in the September but not the January reference were treated as subsequent annotations (14,215 among atlas kinases and sites; 6,154 with experimental support). These reflect changes in curation, not necessarily new experimental discoveries. Temporal independence of model development and checkpoint selection from the September snapshot could not be established. Exact kinase–substrate–site triples present with any label in any development partition were excluded for overlap-screened analyses (11,203 all-source and 5,837 experimental additions), which does not guarantee protein or homology disjointness. The 177,928,953 pairs absent in January were divided into score deciles, and capture of subsequent additions by the top decile was compared with baselines built from January kinase counts and kinase-by-site counts, with protein-level bootstrap intervals. The combination model was a logistic model of KinCROSS score and January kinase, site and protein annotation counts, fitted and evaluated on disjoint substrate sets; the held-out set contained 2,854 experimental additions (774 event proteins, 2,004-protein candidate universe, 88,813,106 eligible kinase–site cells), with fractional ties preserving the top-decile size and 2,000 resamples of event-bearing proteins (seed 20261121) conditional on the fitted predictions. Fixed-site retrieval ranked all 383 kinases at each site and recorded the rank of the later-curated kinase (mean reciprocal rank, top-*k*, percentiles), with historical kinase frequency and a site-shuffled KinCROSS control as references. A family-level analysis of 845 experimentally supported Ser/Thr queries (732 after excluding families positive in development partitions) compared KinCROSS, family popularity, KL and KinoPlex ^7^ by first-valid-family mean reciprocal rank. For 120 understudied kinases (≤25 January annotations) the first-256 version of KinCROSS was compared with similarity-weighted motif transfer after coordinate-aware exclusion of 508 training-positive overlaps (1,122 events, 102 target kinases, 428 proteins; Supplementary Note S5.10).

### Fixed-site attribution benchmarks

In the predefined fixed-site benchmark (2,694 queries, 12 candidates each), candidates were ranked by predicted compatibility and performance summarised as top-1 accuracy and mean reciprocal rank, with a chance level of 1/12 (8.33%). A subset of 2,044 queries had complete atlas coverage and was analysed separately, using raw scores, within-kinase standardised scores and historical annotation frequency. Experimental discrimination among related kinases was assessed on matched queries by pairwise AUROC and top-1 accuracy using peptide-library profiles ^9;10^. Independent documentation of alternative supported kinases was used to quantify annotation incompleteness. Ten-candidate MAPK retrieval accepted any documented positive among the candidates. Peptides present in DeepKinZero’s training file were excluded (231 queries). The random reference was the mean over queries of (number of positive candidates)/10, and ties received fractional credit. DeepKinZero was a local retraining of the official code (commit `79a52c0`, ten TensorFlow models) ^22^. Binary site-classification comparisons used complete cases on the same MAPK-derived human Ser/Thr records (8,944 after a kinase-matched exact 15-mer screen against KinasePhos positive-source files ^14^), with AP computed as scikit-learn average precision. All new intervals in these comparisons used 2,000 paired substrate-protein bootstrap resamples (seed 20261121) of saved predictions, without refitting or multiplicity adjustment. The 15-mer screen is a proxy for training overlap and does not establish independence. A preserved historical fusion analysis (16,858 matched records, leave-one-kinase-out logistic regression) is described in Supplementary Note S7.9–S7.10 and is not attributed to the final ensemble.

### Cellular determinants of attribution

#### Temporal dynamics

Phase-resolved phosphoproteomic data from palbociclib-synchronised RPE-1 cells (ProteomeXchange PXD047266; 13,299 sites, eight phases, two replicates) were used. Replicates were averaged to a protein-normalised log_2_ profile, and a mitotic-response score was computed as 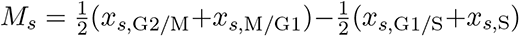, without kinase-specific phase assignments. Sites annotated exclusively to CDK1 (141) or CDK2 (157) were compared with a one-sided Mann–Whitney test, a common-language effect size, protein-clustered bootstrapping and protein-level label permutation. Two CDK2 positions that were not serine or threonine and two CDK1 sites absent from the atlas were removed, leaving 294 sites for classification with temporal information, KinCROSS and their combination.

#### Cyclin recruitment

Experimentally measured cyclin-docking interactions from SIMBA^8^ were used for 124 fixed-site comparison pairs (40 queries, 21 proteins). Substrate-weighted pairwise accuracy was compared for KinCROSS, recruitment, their combination and a leave-site-out annotation-frequency baseline, with substrate-clustered resampling and substrate-level permutation.

#### Subcellular localisation

Localisation analyses used earlier model versions and a separate reranking procedure on selected MAPK, EGFR/ERBB and CDK comparisons. They were not repeated with the released ensemble and are exploratory.

#### Perturbation phosphoproteomics

Across 361 kinase–experiment comparisons (193 experiments, 73 kinases), measured sites were ranked by kinase-specific compatibility, and directional responses of the top decile were compared with the remaining sites. A site-only ranking derived from the atlas was evaluated on the same observations, and paired differences were estimated with kinase- and experiment-clustered resampling, with sensitivity to ensemble aggregation, leave-one-publication-out and leave-one-collection-out evaluation (Supplementary Note S4.10).

### Exploratory atlas analyses

Interaction profiles *γ_ks_* for a stratified sample of 60,000 sites (by residue type and *C_s_* quintile; seed 20261120) were L2-normalised and reduced by 50-component randomised principal component analysis (98.72% of variance retained) followed by UMAP ^43^ (30 neighbours, minimum distance 0.25, Euclidean metric, 300 epochs). The embedding is a descriptive summary, not evidence of cellular kinase assignments. Kinase breadth counts logits ≥ 0 (ensemble score ≥ 0.5), an uncalibrated threshold. For distance-matrix comparisons, each metric was converted to empirical percentiles across 31,125 pairs. Within-family variance and pairwise variation *R_AB_* = Var*_s_*(*γ_As_ − γ_Bs_*) were computed over all sites, and 691 same-family dyads among 250 matched kinases were compared with experimental cosine distances (descriptive; dyads share kinases).

### Web server

The web server wraps the released ensemble. Atlas and full-proteome look-ups return stored scores. For proteins outside both, it downloads the AlphaFold structure reported by the database interface (which may be a newer release than the atlas inputs), converts it to 3Di tokens, embeds it with SaProt-650M and averages the three seed-wise models, as for the atlas. On 200 atlas proteins, rebuilt scores matched stored scores to within 2 *×* 10*^−^*^5^ logit. Pasted sequences are scored without structure and flagged as lower confidence. Results can display context badges (previously reported in OmniPath, STRING functional association, subcellular location and tissue co-detection); these are associations shown for orientation, do not alter scores or ranking, and do not indicate a direct interaction or activity at a site. Per-site rankings on the server centre each score by the kinase-specific atlas mean and standardise across the displayed kinases; this differs from the within-kinase standardisation used in the benchmark, and on 2,044 matched queries it recovered the documented kinase at rank one for 3.4% (versus 8.0% and 8.3% expected by chance among 12 candidates). The server does not predict mutation effects.

### Breast-tumour phosphoproteomics

We reanalysed publicly available CPTAC breast-tumour phosphoproteomic and transcriptomic data for 121 tumours ^33^. Phosphosites were mapped to UniProt accessions and one-based positions and to the atlas. Candidate substrates were sites with released-ensemble sigmoid-transformed score ≥ 0.5 (the mean of the three seed sigmoids) and a tumour measurement, so all counts are regenerable from the released atlas (Supplementary Note S10.2). For each kinase, tumours were split at the median transcript level, and the proportion of sites with higher phosphorylation in the high-expression group was tested against 0.5 (binomial), with Benjamini–Hochberg correction^44^ across the six evaluable kinases. Site-level Welch *t*-tests required at least five tumours per group and three observations per site per group, with FDR correction per kinase. Transcript abundance was the first transcript reported per gene; a summed-transcript variant and a permutation of tumour group labels (1,999 permutations) were run as sensitivity analyses (Supplementary Note S10.3). EGFR (2,324 sites), SRC (795) and RAF1 (11,942) passed the pre-specified binomial test after multiple-testing correction, but none remained significant under tumour-group permutation after multiple-testing correction (Supplementary Note S10). These analyses reflect associations with transcript abundance, not catalytic activity.

### Statistics and reproducibility

Analyses were retrospective and exploratory; no power calculation was performed and analysts were not blinded. Partitions were fixed before evaluation. Confidence intervals were bootstrap intervals with resampling units matching the dependence structure (kinases, substrate proteins or catalytic families), and method differences on matched observations were assessed from paired differences. Unless otherwise stated, intervals obtained by resampling fixed model predictions do not incorporate model-training uncertainty. Spearman correlation was used for continuous associations, and Fisher exact, binomial, Mann–Whitney and Welch tests where stated. Multiple testing was addressed with the Benjamini–Hochberg procedure within defined families of comparisons, and Holm correction for designated exploratory comparisons. Analyses used Python 3.10, PyTorch 2.6^45^ (CUDA 12.4), pandas 2.3, NumPy 1.24, SciPy 1.8, scikit-learn 1.7^46^ and R. The Nature Portfolio Reporting Summary accompanies this article.

### Ethics

This work is a secondary analysis of previously published, de-identified data. No new patient recruitment, sample collection or patient contact was involved, and no additional ethical approval was sought.

## Acknowledgements

Funding was provided by the Science and Engineering Research Board (SUR/2022/005466), Technology Innovation Hub–IHUB Anubhuti (IHUB Anubhuti/ProjectGrant/25), and the Department of Biotechnology, Ministry of Science and Technology, Government of India (BT/PR45830/MED/12/963/2022). S.A. was supported by a PhD fellowship from the University Grants Commission, Government of India. We thank the IT team at the Indraprastha Institute of Information Technology Delhi for computational infrastructure and technical support.

## Author contributions

S.A. conceived and designed the study, developed the methodology and software, curated the data, performed the computational analyses and validation, prepared the visualisations and wrote the manuscript. A.R. supervised the project.

