## Supplementary Information for "Contextual protein modelling reveals the multiscale organisation of kinase–substrate compatibility"

**Supplementary Note S11. Matched released-KinCROSS competitor benchmarking 74**

**Supplementary Note S12. Comparison with AlphaFold Kinome** **75**

**Supplementary Figure Legends** **78**

### Supplementary Note S1. Dataset construction, preprocessing and leakage controls

#### S1.1. Assembly of the historical kinase–substrate annotation corpus

Kinase–substrate relationships used for canonical KinCROSS model development were obtained from a historical collection of curated phosphorylation annotations containing residue-resolved kinase–substrate interactions. Each positive observation was represented as a kinase–substrate–phosphosite triple, comprising the kinase identifier, substrate-protein identifier, phosphorylation residue and its corresponding position within the substrate sequence. Only relationships with an explicitly assigned serine, threonine or tyrosine phosphorylation position were eligible for site-resolved supervision.

The historical positive collection contained 26,125 retained exact-site annotations after the original curation and preprocessing procedures. All 26,125 distinct positive records were retained across the frozen data partitions inherited by KinCROSS, comprising 19,757 training, 3,030 validation and 3,338 test positives. A separate collection comprising 7,503 kinase–substrate protein relationships without an assigned phosphorylation residue was maintained independently and excluded from the canonical site-resolved training dataset. These protein-level associations were not treated as evidence that a particular residue was phosphorylated by the corresponding kinase.

A subsequently expanded annotation compilation contained 42,705 exact-site positive relationships. This compilation incorporated the historical retained annotations together with additional recovered and newly mapped interactions from Reactome and OmniPath [1, 2]. Importantly, the expanded compilation was generated after the historical model-development dataset and was not used to train the frozen canonical KinCROSS checkpoints evaluated in the present study.

**Supplementary Table S1. Composition of the expanded exact-site annotation compilation.**

| Annotation component | Number of records |
| --- | ---: |
| Historical retained exact-site annotations | 26,125 |
| Relationships recovered following review of low or missing kinase structural-confidence information | 3,427 |
| Additional Reactome BioPAX relationships | 563 |
| Additional Reactome ProtMapper [3] relationships | 430 |
| Additional OmniPath relationships | 12,160 |
| **Expanded exact-site compilation** | **42,705** |
| Separate protein-level relationships (excluded from the expanded exact-site compilation) | 7,503 |

The expanded collection is reported to document subsequent dataset development and provenance. The canonical checkpoint results use the historical supervision corpus rather than this expanded collection.

#### S1.2. Annotation cleaning and structural eligibility

Curated relationships were standardised using UniProt [4] accession identifiers and checked against the corresponding protein sequences. The preprocessing workflow included duplicate removal, evaluation of substrate-residue identity and exclusion of records that could not be mapped consistently to the reference sequence. The original historical curation additionally applied a kinase structural-confidence filter based on the mean predicted local distance difference test (pLDDT) score calculated across all residues with a $C\alpha$ record in the selected kinase PDB structure, rather than restricting the calculation to the catalytic domain. Kinase structures with a whole-structure mean pLDDT below 70 were excluded from the initial retained collection. All 26,125 historical positive records passed this filter. The released KinCROSS model inherited the frozen training partitions without independently reapplying the pLDDT threshold during training or atlas construction. Consequently, the released 383-kinase roster included 85 kinases whose historical whole-structure mean pLDDT was below 70.

A subsequent review recovered additional relationships previously excluded because of low or unavailable kinase pLDDT information; these recovered records contributed to the later expanded compilation rather than being retrospectively inserted into the canonical model-development dataset.

Records with unresolved substrate-sequence mismatches were excluded from site-resolved supervision. Phosphorylation coordinates were checked against the appropriate substrate sequence to ensure that the extracted position corresponded to a serine, threonine or tyrosine residue.

#### S1.3. Identifier harmonisation and residue-coordinate verification

Protein identifiers were harmonised using UniProt accessions as the primary molecular identifiers. Gene-symbol mapping was performed separately for annotation and downstream reporting, avoiding the use of UniProt mnemonic identifiers as substitutes for HGNC gene symbols. An earlier mapping procedure based on truncated mnemonic identifiers was superseded by direct UniProt identifier mapping.

Particular attention was given to differences in residue-coordinate conventions between project datasets. The historical positive table stored phosphorylation positions using zero-based indexing, whereas the expanded annotation compilation and downstream atlas exports used one-based sequence coordinates. The KinCROSS training pipeline used the zero-based positions directly for substrate-window extraction. For mapping historical split records to atlas coordinates, positions were converted using

$$p_{1-\mathrm{based}} = p_{0-\mathrm{based}} + 1.$$

Conversely, substrate-window extraction from one-based atlas records required subtracting one from the reported position before indexing the protein sequence. Coordinate interpretation was verified against the corresponding substrate-protein sequence rather than inferred exclusively from column names.

All 26,125 historical positive records were independently verified against the corresponding substrate FASTA sequences using their stored zero-based positions, with complete agreement in both residue identity and original annotation keys. During atlas calibration, an earlier join between zero-based split coordinates and one-based atlas positions was found to introduce systematic mismatches.

After correcting the coordinate conversion, 2,154 of the 3,338 test-positive records mapped to the September atlas, and all 2,154 matched their annotated residues; (The September-atlas count was taken from the original analysis record; the released-atlas counts below were recomputed.)

The coordinate check was repeated against the released KinCROSS atlas. Of the 3,338 test-positive records, 2,150 mapped to the released KinCROSS site table, and all 2,150 matched their annotated residues, with no mismatches. Four records mapped in the September atlas were absent from the KinCROSS site table. When kinase membership in the released 383-kinase roster was additionally required, 2,051 records mapped as complete kinase–phosphosite pairs.

Zero-based coordinates were used directly for training-window extraction; conversion to one-based atlas coordinates was applied for external joins. A later stored-sequence audit identified nine retained negative training records with discrepancies: seven sites beyond the stored sequence cutoff in titin (six human Q8WZ42 and one mouse A2ASS6) and two rat F1M8X9 records with apparent sequence-version differences. All 19,757 training-positive rows and all validation and test rows agreed with the checked sequence tables. These checks establish stored-sequence agreement, not the centring of every cached embedding window.

**Cached substrate-window audit.** Comparison with the cached embedding sequences identified 998 training records (0.86% of 115,524) for which the embedded centre did not agree with the annotated residue. Of these, 336 (57 positive, 279 negative) lacked an embedded centre: 315 received entirely zero-filled windows and 21 retained partial surrounding context. A further 662 (137 positive, 525 negative) had a different residue at the embedded centre, including 511 isoform records and 151 canonical-accession records with sequence-version discrepancies. The corresponding counts were 87 validation records (31 empty-centre and 56 off-centre) and 94 test records (8 empty-centre and 86 off-centre). All were retained in the original training and evaluation. The script that generated the original cached embeddings could not be recovered.

**Length discrepancies and sensitivity.** Separately, 1,313 training records (225 positive, 1,088 negative) on 106 proteins had different embedding and sequence-table lengths; 210 had an empty centre, 660 had a mismatched centre residue and 443 had the correct centre residue. Using the saved released-ensemble predictions, excluding the 31 validation and 8 test records flagged by the empty-window check changed validation AUROC/AP from 0.9165/0.7196 to 0.9167/0.7201 and test AUROC/AP from 0.9287/0.7518 to 0.9287/0.7519. Excluding records on proteins with length discrepancies (144 validation and 206 test records, including those flagged above) gave 0.9177/0.7217 and 0.9303/0.7587, respectively. These are sensitivity estimates; the primary unfiltered metrics were retained. No model was retrained. The main Fig. 2a benchmark contained no empty or off-centre windows.

In the family cross-validation test folds, 239 records lacked the embedded centre and a further 775 had an off-centre residue. The median family AUROC was 0.87974 for all rows, 0.87983 excluding the 239 and 0.88169 excluding all 1,014 affected records.

#### S1.4. Negative-example generation and interpretation

Negative examples were constructed by sampling alternative serine, threonine and tyrosine positions in the same substrate protein, excluding positions annotated as positive for any kinase in the historical 26,125-positive corpus. No duplicate negative records were identified across the released training, validation and test files.

The historical construction procedure sampled up to five alternative candidate positions per positive context. An initial generation stage produced 130,545 negative entries, corresponding to 156,670 combined positive and negative candidate records. Following the subsequent correction and preprocessing procedures, the model-ready historical dataset contained 26,125 positive and 127,200 negative examples, yielding 153,325 records.

These negative assignments represent unannotated candidate relationships rather than experimentally established evidence of non-phosphorylation. The 127,200 released negative records comprised 95,767 training, 14,863 validation and 16,570 test records; none were duplicated or overlapped a positive site in the historical 26,125-positive corpus. Comparison with the expanded 42,705-positive compilation identified 1,938 negatives at a site annotated for any kinase (1.5%) and 106 exact kinase–site pairs (0.08%), of which 105 occurred in added sources. Excluding negatives flagged by any-kinase site overlap from saved predictions changed test AUROC/AP from 0.9287/0.7518 to 0.9295/0.7574, and validation AUROC/AP from 0.9165/0.7196 to 0.9188/0.7338. Excluding exact same-kinase overlaps alone gave test AUROC/AP 0.9287/0.7520 and validation AUROC/AP 0.9167/0.7203. The original reported metrics are retained. An annotation for a different kinase does not establish that a negative for the tested kinase is incorrect.

The historical negative-example collection incorporated several categories, including embedding-hard negatives, substrate-anchored negatives, random negatives and randomly padded negatives. Although these categories were recorded in the upstream negative-example collection, the training files consumed by the released model contained no category column, so the released KinCROSS training procedure did not apply category-specific negative weights. Negative examples were assigned a weight of 1.0 during warm-up and 0.5 during subsequent training epochs.

A review of the earlier v2 negative collection identified 7,560 entries at phosphosites annotated as positives for another kinase and 9,017 excess duplicate negative rows. These issues were resolved during construction of the corrected v3 negative dataset. These findings highlight an important limitation of treating incompletely annotated kinase–substrate relationships as definitive negatives. A phosphosite lacking an established interaction with one kinase may nevertheless be recognised by another kinase, including a closely related family member.

Consequently, binary compatibility classification and exact upstream-kinase attribution were treated as distinct evaluation objectives. Negative labels were interpreted operationally within the specified dataset construction procedure, rather than as comprehensive biological evidence excluding alternative kinase activities.

**Supplementary Table S2. Historical positive- and negative-example construction.**

| Processing stage | Positive records | Negative records | Total |
| --- | ---: | ---: | ---: |
| Initial candidate generation | 26,125 | 130,545 | 156,670 |
| Corrected model-ready dataset | 26,125 | 127,200 | 153,325 |

The corrected v3 dataset contained 127,200 negative examples, all unique by kinase accession, substrate accession and zero-based phosphosite position across the combined frozen training, validation and test partitions. No negative example overlapped a positive annotation for the same kinase or a substrate phosphosite annotated as positive for any kinase in the frozen reference corpus. These checks resolved the duplication and known-positive overlap issues identified in the earlier negative collection. Nevertheless, the corrected negatives remained unannotated candidate relationships rather than experimentally verified non-phosphorylation events. Accordingly, the canonical binary benchmark assessed discrimination between annotated positives and sampled unannotated phosphorylation candidates, rather than independently confirmed kinase–substrate non-interactions.

#### S1.5. Training, validation and test partitions

Four evaluation regimes were considered during KinCROSS development: kinase holdout, substrate holdout, simultaneous kinase-and-substrate holdout and catalytic-family holdout.

The primary evaluation used a strict kinase-family-disjoint partition constructed using Manning catalytic-family annotations [5]. Under this protocol, kinases belonging to the held-out evaluation families were excluded from the corresponding training partition.

The CDK family was reserved for validation and checkpoint selection, whereas the MAPK family was reserved for independent testing. The resulting canonical model-development and evaluation partitions are summarised in Supplementary Table S3.

**Supplementary Table S3. Canonical family-disjoint partition.**

| Partition | Number of examples | Kinases | Kinase families |
| --- | ---: | ---: | ---: |
| Training | 115,524 | 575 | 109 |
| Validation | 17,893 | 31 | CDK |
| Test | 19,908 | 29 | MAPK |
| **Total** | **153,325** | | |

The test partition contained 3,338 positive kinase–substrate–phosphosite relationships. The kinase counts in Supplementary Table S3 describe the historical model-development partitions and should not be interpreted as the number of kinases included in the released KinCROSS prediction atlas, which comprised 383 catalytic-domain kinases.

Partition integrity was evaluated using canonical kinase accessions and catalytic-family assignments. Kinases belonging to the validation and test families were absent from the training partition, and the CDK and MAPK families were represented exclusively in their designated validation and test partitions, respectively.

Importantly, the family-disjoint evaluation imposed exclusion on kinase-family identity; it did not additionally require substrate proteins or phosphorylation sites to be absent from training. Thus, the canonical MAPK evaluation measures compatibility prediction for kinases belonging to a withheld catalytic family rather than simultaneous generalisation to previously unseen kinases and substrates.

The canonical test also represents one withheld catalytic family, not a kinome-wide estimate of average transferability. This limitation motivated the subsequent systematic cross-validation across 50 kinase families, described separately in the main Methods.

#### S1.6. Leakage and model-lineage controls

Dataset construction and evaluation procedures were checked to distinguish the released KinCROSS catalytic-domain-input model from earlier model lineages and subsequently expanded annotation collections.

The released KinCROSS ensemble comprised three independently trained catalytic-domain-input models corresponding to random seeds 42, 43 and 44. The same checkpoints were used for the catalytic-domain arm of the kinase-representation comparison. The earlier first-256-residue model, separately trained first-256-residue and full-length representation controls, kinase-competition variants and alternative ranking objectives were maintained as distinct model lineages. Results from these other models were not attributed to the released KinCROSS ensemble.

The released KinCROSS models inherited the frozen historical training, validation and test partitions. The expanded annotation compilation was not incorporated into KinCROSS training or checkpoint selection.

For systematic family-disjoint cross-validation, checkpoint warm-starting from the released KinCROSS models was disabled. All cross-validation instances were initialised independently to prevent previously trained parameters from introducing information about kinase families designated as held out.

The preconstructed negative-example pool was retained during cross-validation rather than regenerated independently for each fold. Because negative mining had originally been conducted using the broader kinase collection, the resulting evaluation preserved family-disjoint model training but did not constitute fully fold-independent negative construction. This limitation was considered when interpreting the family-generalisation results.

#### S1.7. Molecular-representation availability and embedding exclusions

Kinase and substrate representations were obtained using SaProt-650M [6] with sequence and predicted structural information derived from AlphaFold Protein Structure Database [7, 8] models and Foldseek [9] three-dimensional interaction (3Di) tokens. Per-residue embeddings were cached independently of KinCROSS training. The released KinCROSS model used kinase representations corresponding to annotated catalytic-domain regions rather than the first 256 residues of the full-length kinase sequence. Substrate representations were extracted from phosphosite-centred windows.

Structural retrieval was restricted to the first AlphaFold structural fragment (F1) for each protein accession. Consequently, portions of exceptionally long substrate proteins falling outside this fragment were not represented by the corresponding structure-aware embeddings.

Substrate-embedding availability was assessed before construction of the systematic family-disjoint cross-validation folds. A total of 126 records, including 21 positive examples, were excluded because their substrate accessions were absent from the SaProt embedding cache. These exclusions were applied consistently across all five cross-validation folds and their corresponding model runs.

However, accession-level embedding availability did not guarantee complete coverage of individual phosphosite-centred windows. A later check identified 239 retained observations in the five cross-validation test folds whose phosphosite positions exceeded the available cached substrate embeddings; an earlier recorded count of 249 could not be reproduced. Of these test observations, 212, including 37 positives, received entirely zero-padded substrate windows, whereas the remaining 27 had partially represented windows with the phosphosite outside the cached embedding. These observations were retained in the original evaluation and examined separately in a sensitivity analysis using the saved model predictions.

The kinome-wide prediction atlas was constructed using the available kinase and substrate molecular representations and therefore does not provide exhaustive coverage of all reviewed human proteins or potential phosphorylation sites. Accession-level embedding availability and phosphosite-window coverage are distinct properties; the representation-coverage limitations identified in the family-disjoint cross-validation were therefore not assumed to establish the coverage characteristics of the separately constructed KinCROSS atlas.

—

#### S1.8. Sequence-variant perturbation analysis

To investigate the sensitivity of predicted kinase–substrate compatibility to changes in substrate sequence, we performed an exploratory in silico perturbation analysis using the frozen KinCROSS ensemble (seeds 42, 43 and 44), covering 383 catalytic-domain kinases. The analysis used a historical matched variant cohort derived from UniProtKB/Swiss-Prot HUMSAVAR annotations. The retained variant export contained only the recorded pathogenic/likely pathogenic and benign/likely benign classes; the mapping from HUMSAVAR categories was not independently reconstructed in this review.

For each substitution, reference and variant phosphosite-centred substrate sequences were evaluated against the same kinase panel. Variant windows were scored using the reference protein structure model, without computing mutant-specific structures. Whether the structural-token input remained unchanged was not independently re-verified. The matched export contained 4,393 variant–site observations, including 227 substitutions removing the central phosphoacceptor residue, which were considered separately. The remaining 4,166 observations constituted the broader comparison cohort.

For each variant, the primary endpoint was the change in kinase compatibility scores, quantified as the Euclidean norm of the difference between mutant and reference prediction-logit vectors across the 383 kinases. To account for phosphosite-specific differences, the primary paired analysis was restricted to 1,260 phosphosites from 259 substrate proteins for which both pathogenic and benign substitutions were available. Within each phosphosite, variant-level score changes were averaged separately for the two annotation classes. The difference between these class means was then calculated, giving each phosphosite equal weight.

The primary effect was summarised as the mean within-phosphosite difference, with 95% confidence intervals obtained from 10,000 percentile bootstrap resamples clustered by substrate protein. All observations associated with a sampled protein were retained together during resampling. A sensitivity analysis removed 203 duplicate variant–site rows and repeated the paired comparison. Site-level sign and paired Wilcoxon signed-rank tests were treated as secondary analyses because they did not account for correlations among phosphosites belonging to the same substrate protein.

To evaluate potential confounding by substitution chemistry and proximity to the phosphosite, substitutions were characterised using BLOSUM62 scores and their absolute positional offsets from the phosphoacceptor residue. Ranked compatibility-score changes were regressed on ranked absolute offsets and ranked BLOSUM62 scores using ordinary least squares. The mean residual ranks were then compared between pathogenic and benign variants, with uncertainty assessed by protein-clustered bootstrap resampling.

A stricter sensitivity analysis matched pathogenic and benign variants by substrate UniProt accession, phosphosite position, reference amino acid and substituted amino acid, yielding 37 comparison strata across 20 substrate proteins. These strata did not require an identical position of the mutated residue; imposing that additional criterion yielded no eligible strata. The direction of the within-stratum differences was evaluated using a sign test, while uncertainty in the mean difference was assessed using protein-clustered bootstrap resampling.

Changes in the highest-ranked kinase’s family were examined separately. A family-switching event was defined as a difference in the family assignment of the highest-scoring kinase between the reference and variant predictions. Switching frequencies were compared between pathogenic and benign variants, with uncertainty estimated using protein-clustered bootstrap resampling.

These analyses were interpreted as computational sensitivity assessments rather than direct evidence of mutation-induced kinase rewiring, altered kinase activity or pathogenic signalling mechanisms.

### Supplementary Note S2. Model architecture, training and representation controls

#### S2.1. Structure-aware protein representations

KinCROSS uses frozen per-residue protein representations generated with SaProt-650M, a structure-aware protein language model integrating amino-acid sequence information with structural-alphabet descriptors.

Protein structures were obtained from the AlphaFold Protein Structure Database retrieved in February 2026. Structures were downloaded on 21 February 2026. Of the 4,007 atlas substrate structures, 3,961 have recorded input hashes identical to archived files named as AlphaFold release 6 (model creation date 1 August 2025). For the remaining 46, 34 differ from the archived release-6 file and 12 have no archived counterpart. The database release used when the original training embeddings were generated was not recorded, so we do not assign these structures to a release beyond the matches described. Structures retrieved live by the web server use the version reported by the database interface. Corresponding structural tokens were generated using Foldseek 3Di encoding, and the combined sequence–structure representations were processed using the pretrained SaProt encoder through the Hugging Face [10] `AutoModel` interface.

The resulting residue-level embedding dimension was 1,280. Representations were cached in HDF5 format and held fixed during downstream KinCROSS optimisation.

The released KinCROSS model used kinase representations extracted from annotated catalytic-domain regions rather than a fixed N-terminal window. Catalytic-domain boundaries were obtained from the frozen UniProt “Protein kinase” domain annotation table using one-based, inclusive residue coordinates. The corresponding per-residue SaProt embeddings were extracted, capped at a maximum of 604 residues and right-padded with zeros when shorter. No annotated catalytic-domain spans were truncated in the frozen training partitions or released KinCROSS kinase roster.

For 37 training kinases lacking an annotation in the frozen domain-boundary table, corresponding to 3,316 training records, the model retained a fallback representation comprising up to the first 256 available residue embeddings. Two of these kinases had fewer than 256 cached embeddings. The released KinCROSS atlas contained 383 kinases with complete catalytic-domain representations, comprising 283 from the original annotation table and 100 from an inference-only extension. Fourteen fallback entries in the upstream atlas were excluded from this domain-only release.

For comparison, the historical first-256-residue representation was defined by full-length sequence position rather than catalytic-domain boundaries. Of the 575 training kinases, 538 had an identifiable UniProt catalytic-domain annotation, while 37 lacked a corresponding annotation. Among the 538 annotated kinases, the first 256 residues fully contained the catalytic domain in 3 cases (0.6%), partially overlapped it in 341 (63.4%) and did not overlap it in 194 (36.1%). The median fraction of the annotated catalytic domain represented within the N-terminal window was 0.322. These statistics describe the historical representation rather than the released KinCROSS atlas.

**Supplementary Table S4. Catalytic-domain coverage of the historical first-256-residue kinase input.**

| Measurement | Value |
| --- | ---: |
| Kinases in the training partition with cached embedding (evaluated roster) | 575 |
| … with a UniProt “Protein kinase” domain annotation | 538 |
| … without a domain annotation (excluded from the percentages) | 37 |
| Domain fully inside first 256 residues (end $\leq 256$) | 3 (0.6%) |
| Domain partly inside (start $\leq 256 <$ end) | 341 (63.4%) |
| Domain entirely absent (start $> 256$) | 194 (36.1%) |
| Median fraction of the annotated domain inside the first 256 residues | 0.322 |
| Longest annotated domain (residues) | 604 |

Substrate representations were extracted from windows extending 50 residues upstream and downstream of the target phosphosite, producing 101-residue site-centred inputs. Windows extending beyond protein termini were padded to maintain consistent input dimensions.

#### S2.2. KinCROSS prediction architecture

KinCROSS was implemented as an asymmetric cross-attention network integrating kinase and substrate-site representations.

The kinase and substrate input streams were independently projected from the original 1,280-dimensional SaProt embedding space to a shared latent dimension of 256 using trainable linear transformations followed by layer normalisation.

Absolute sinusoidal positional encoding was incorporated into the kinase stream. Kinase representations were subsequently processed through two self-attention layers, each comprising eight attention heads. Padded kinase positions were masked as keys and values during self-attention and cross-attention. The resulting kinase representations were pooled over valid residue positions only, with their sum divided by the number of valid tokens to produce a 256-dimensional global kinase vector. Padded query positions could still be computed internally but did not contribute to the pooled representation.

For the substrate stream, sinusoidal positional encodings were assigned using indices 0–100 across the 101-residue phosphosite-centred window, with the candidate phosphoacceptor located at index 50. These encodings preserved positional information across the substrate window but were not indexed using signed offsets relative to the phosphosite.

Three cross-attention layers, each comprising eight attention heads, integrated substrate-query representations with kinase-derived keys and values. Although the substrate input comprised 101 residue-level embeddings, the final prediction head selected only the cross-attention output corresponding to the central candidate phosphoacceptor (index 50). Outputs associated with neighbouring explicit substrate tokens were not pooled or otherwise directly supplied to the classifier under the KinCROSS forward path.

This distinction does not imply that the model uses only the central amino-acid identity. The pretrained central SaProt embedding may encode contextual sequence and structural information from the surrounding protein region. The selected 256-dimensional central-site representation was concatenated with the 256-dimensional mean-pooled global kinase vector and passed through a multilayer perceptron (512–512–256–1) to produce a scalar compatibility logit.

The model produced one scalar compatibility logit for each candidate kinase–substrate–phosphosite relationship. A sigmoid transformation could subsequently be applied to obtain a bounded prediction score; however, the resulting score was not interpreted as an experimentally calibrated probability of direct kinase activity.

Dropout was applied at a rate of 0.15 in the attention, feed-forward and classifier modules during training.

The released KinCROSS architecture contained 5,133,057 trainable parameters, excluding the frozen SaProt encoder.

**Supplementary Table S5. KinCROSS architecture configuration.**

| Component | Configuration |
|:---|---:|
| Protein representation model | SaProt-650M |
| Residue embedding dimension | 1,280 |
| Released KinCROSS kinase input | Catalytic-domain region |
| Substrate input | Phosphosite ±50 residues |
| Maximum kinase input length | 604 residues |
| Substrate positional encoding | Sinusoidal, indices 0–100 |
| Projected latent dimension | 256 |
| Kinase self-attention layers | 2 |
| Cross-attention layers | 3 |
| Attention heads | 8 |
| Global kinase representation | Mean-pooled, 256-dimensional |
| Prediction head | 512–512–256–1 |
| Dropout | 0.15 |
| Trainable parameters | 5,133,057 |

| Component | Configuration |
|:---|---:|
| Protein language model | Frozen |
| Substrate representation supplied to classifier | Central cross-attention output only (index 50) |

##### S2.3. Training objective and optimisation

KinCROSS was optimised using a composite objective combining weighted binary cross-entropy for kinase–substrate compatibility classification with supervised contrastive learning applied to the global kinase representation:

$$\mathcal{L} = \mathcal{L}_{\text{BCE}} + \lambda \mathcal{L}_{\text{SupCon}},$$

where the contrastive-loss coefficient was fixed at $\lambda = 0.3$.

Supervised contrastive labels were derived from Manning kinase-group annotations, encouraging molecular representations associated with the same broader kinase division to share representation-level structure. The contrastive temperature was fixed at $\tau = 0.07$. Kinases lacking a valid group assignment were excluded from the supervised contrastive component only.

To address class imbalance, the positive-class weight in the binary cross-entropy objective was defined separately for each training partition as

$$w_{\text{positive}} = \min\left(\frac{N_{\text{negative}}}{N_{\text{positive}}}, 5.0\right).$$

For the frozen KinCROSS training partition, the class-weight ratio was 95,767/19,757, yielding a positive-class weight of approximately 4.847.

The released KinCROSS training procedure did not apply category-specific negative-example weights. All negative examples received an additional sample weight of 1.0 during epochs 1–3 and 0.5 from epoch 4 onwards; positive examples retained an additional sample weight of 1.0 throughout training. The frozen v3 training dataset did not contain negative-category labels.

Model optimisation was performed using AdamW [11] with a base learning rate of $3 \times 10^{-4}$, weight decay of $1 \times 10^{-4}$, epsilon of $1 \times 10^{-8}$ and batch size of 256. The learning rate was updated per batch, increasing linearly from zero over 1,353 warm-up steps, corresponding to the trainer's three-epoch step estimate, followed by cosine decay towards $1 \times 10^{-6}$ on a planned 60-epoch schedule.

CUDA automatic mixed-precision training was used with gradient scaling. Gradients were unscaled before clipping to a maximum norm of 1.0.

Checkpoints were saved whenever validation AUROC improved strictly, and training stopped after 12 consecutive epochs without improvement. The pretrained SaProt encoder remained frozen throughout optimisation, and only the KinCROSS prediction module was updated.

**Supplementary Table S6. Model-training hyperparameters.**

| Parameter | Value |
| --- | ---: |
| Optimiser | AdamW |
| Initial learning rate | $3 \times 10^{-4}$ |
| Minimum learning rate | $1 \times 10^{-6}$ |
| Weight decay | $1 \times 10^{-4}$ |
| Batch size | 256 |
| Maximum epochs | 60 |
| Warm-up epochs | 3 |
| Learning-rate schedule | Cosine decay |
| Early-stopping patience | 12 |
| Gradient-clipping norm | 1.0 |
| Supervised contrastive coefficient | 0.3 |
| Contrastive temperature | 0.07 |
| Positive-class weight | $\min(N_-/N_+, 5.0)$ |
| Negative-example weight | 1.0 during warm-up;<br>0.5 thereafter |
| Independent random seeds | 42, 43, 44 |

##### S2.4. Independent model instances and checkpoint selection

Three KinCROSS model instances were trained using independent random seeds 42, 43 and 44.

Checkpoint selection was performed using the family-disjoint validation partition, comprising 31 CDK-family kinases. The independently held-out MAPK test partition was not used for checkpoint selection.

The released KinCROSS checkpoints were selected at epochs 5, 3 and 8 for seeds 42, 43 and 44, respectively. Training stopped at epochs 17, 15 and 20, respectively, following the predefined early-stopping criterion.

The released checkpoint files are byte-identical (SHA-256) to the outputs of the original training jobs. The job logs record 5,133,057 trainable parameters, random initialisation, and a positive-class weight of 4.85 (19,757 positive and 95,767 negative training records); the seed-44 model comes from a repeated job after the first job for that seed did not complete. The training logs do not print the negative-record weights. The schedule given in S2.3 (weight 1.0 during the three warm-up epochs and 0.5 afterwards, with no category-specific weights) follows from the training script, which assigns the default weight to negatives without a category label, and from the training tables, which carry no such label.

The released KinCROSS ensemble combined the three independently selected catalytic-domain-input checkpoints. Ensemble predictions were obtained by averaging the sigmoid-transformed compatibility scores from the three models:

$$p_{\text{ensemble}}(k, x) = \frac{1}{3} \sum_{s \in \{42,43,44\}} \sigma(z_s(k, x)),$$

where $z_s(k, x)$ denotes the compatibility logit from seed $s$. In the released prediction atlas, these averaged scores were transformed back to the logit scale. Averaging raw logits was evaluated separately as a sensitivity analysis but was not the default KinCROSS ensemble procedure.

**Supplementary Table S7. Validation performance of the selected KinCROSS checkpoints and their ensemble. AP denotes average precision.**

| Seed | Selected epoch | Validation AUROC | Validation AUPRC |
| --- | ---: | ---: | ---: |
| 42 | 5 | 0.9079 | 0.6873 |
| 43 | 3 | 0.9030 | 0.6764 |
| 44 | 8 | 0.8970 | 0.6802 |
| KinCROSS three-seed ensemble | — | 0.9165 | 0.7196 |

On the independently held-out MAPK-family test partition comprising 19,908 kinase–substrate–phosphosite relationships, the released KinCROSS ensemble achieved AUROC 0.9287 and AUPRC 0.7518.

These measurements correspond to the frozen KinCROSS catalytic-domain-input ensemble and its three seed-wise checkpoints. The same checkpoints were used for the catalytic-domain arm of the kinase-representation comparison in S2.5, in which mean single-seed performance was reported separately from ensemble performance. These checkpoints differ from the earlier first-256-residue model and separately trained representation-ablation models.

#### S2.5. Kinase-representation ablation

To investigate how the molecular region supplied to the kinase encoder influenced compatibility prediction, we compared three kinase-input configurations on a common held-out MAPK-family test partition.

The first configuration used the initial 256 residues of the kinase sequence, corresponding to the historical first-256-residue input configuration. The second used the complete annotated catalytic-domain region, whereas the third incorporated the full-length kinase protein. The catalytic-domain arm comprised the same three checkpoints used in the released KinCROSS ensemble; the first-256-residue and full-length configurations were independently trained controls.

The experiments retained the same general prediction architecture and evaluation procedure while varying the kinase-input representation. The three configurations also differed in their realised input lengths and training batch sizes. The first-256-residue, complete catalytic-domain and full-length configurations used input lengths of 256, 604 and 2,644 residues, respectively, with corresponding batch sizes of 64, 256 and 64. Consequently, this comparison evaluates complete input configurations rather than isolating catalytic-domain coverage as the sole causal determinant of the observed performance differences. Each configuration was assessed across three independent random seeds.

**Supplementary Table S8. Matched kinase-representation ablation.**

| Kinase representation | AUROC, mean ± s.d. | AUPRC, mean ± s.d. |
| --- | --- | --- |
| First 256 residues | $0.8934 \pm 0.0100$ | $0.6360 \pm 0.0498$ |
| Complete annotated catalytic domain | $0.9158 \pm 0.0065$ | $0.7118 \pm 0.0077$ |
| Full-length kinase | $0.8938 \pm 0.0015$ | $0.6552 \pm 0.0313$ |

**Supplementary Table S9. Settings of the three kinase-input configurations and score-preference analysis of 479 annotated-positive kinase pairs.**

| Kinase input | Input length (residues) | Batch size | Test AUROC, mean ± s.d. (3 seeds) | Test AUPRC, mean ± s.d. | Fraction with positive mean A−B margin (Wilson 95% CI) | Mean logit margin (candidate A − B) |
| --- | --- | --- | --- | --- | --- | --- |
| First 256 residues | 256 | 64 | $0.8934 \pm 0.0100$ | $0.6360 \pm 0.0498$ | 0.5303 (0.486–0.575) | $-0.0016$ |
| Complete annotated catalytic domain | 604 | 256 | $0.9158 \pm 0.0065$ | $0.7118 \pm 0.0077$ | 0.5115 (0.467–0.556) | $-0.0102$ |
| Full-length kinase | 2644 | 64 | $0.8938 \pm 0.0015$ | $0.6552 \pm 0.0313$ | 0.5052 (0.461–0.550) | $-0.0135$ |

A separate historical panel contained 479 same-family kinase-pair comparisons in which both candidate kinases were annotated positives at the same phosphorylation site. Of these, 421 comparisons involved positive records from the training partition, three from validation and 55 from testing. For each pair, the candidate A-minus-B logit margin was averaged across the three model seeds before determining its sign. The fractions with a positive mean A–B margin were 0.5303, 0.5115 and 0.5052 for the first-256-residue, catalytic-domain and full-length configurations, respectively; the corresponding mean margins were $-0.0016$, $-0.0102$ and $-0.0135$. Because both kinases were annotated positives, this analysis measured relative score preference rather than correct upstream-kinase attribution.

The complete catalytic-domain representation produced the highest mean binary compatibility performance in this matched comparison. Extending the representation to the full-length protein did not reproduce the corresponding improvement.

The catalytic-domain configuration differed from the fixed N-terminal configuration in both biological region selection and potentially the number of represented residues. Therefore, the observed improvement cannot be attributed exclusively to catalytic-domain identity or to structural information. A separate matched-length domain comparison and sequence-versus-structure factorial control are required to isolate these contributions; these analyses were not part of the frozen results reported here.

These findings indicate that the biological region selected for the kinase representation influences compatibility classification and that increasing the total sequence length does not necessarily improve prediction.

The catalytic-domain configuration used the same checkpoints as the released KinCROSS ensemble. However, its classification metrics were calculated separately for each seed and summarised by their mean and sample standard deviation, rather than calculated from the three-model ensemble predictions. The freshly trained first-256-residue control was also distinct from the earlier historical first-256-residue ensemble.

The observed improvement in binary compatibility classification was also not interpreted as establishing a corresponding improvement in exact paralog attribution, which represents a distinct predictive objective.

#### S2.6. Non-interacting baseline models

To compare the released prediction pipeline with non-interacting references, three previously fitted baseline models were evaluated on the held-out MAPK-family site-label test partition used for KinCROSS evaluation (Supplementary Fig. S5).

The kinase-only model estimated compatibility using kinase-derived information without incorporating the identity or molecular properties of the candidate substrate site. Conversely, the site-only model estimated compatibility using the substrate-site representation independently of candidate kinase identity.

An additional additive baseline was jointly fitted as a single class-balanced, L2-penalised logistic regression model on concatenated, mean-pooled kinase and substrate embeddings. Its logit combined kinase and substrate contributions additively, without an explicit interaction term:

$$s(k, x) = a(k) + b(x),$$

where $a(k)$ represents the kinase-derived contribution and $b(x)$ represents the site-derived contribution.

All baseline predictions were matched to the 19,908 frozen MAPK-family test records, including 3,338 positive relationships, used for KinCROSS evaluation. Matching by kinase accession, substrate accession and site position found no unmatched records or label discrepancies.

**Supplementary Table S10. Comparison of KinCROSS with non-interacting controls.**

| Prediction model | AUROC | AUPRC |
| --- | ---: | ---: |
| Kinase-only | 0.4993 | 0.1678 |
| Site-only | 0.7139 | 0.3247 |
| Additive kinase + site | 0.7153 | 0.3253 |
| KinCROSS (KinCROSS ensemble) | **0.9287** | **0.7518** |

The additive baseline yielded performance comparable to the site-only model, indicating that independent kinase and substrate-site contributions were insufficient to recover the full discriminatory information represented by KinCROSS.

Relative to the additive predictor, the released KinCROSS ensemble improved AUROC by 0.2134 (95% CI 0.2017–0.2265) and AUPRC by 0.4265 (95% CI 0.4001–0.4505). Confidence intervals were calculated from 2,000 paired bootstrap resamples clustered by kinase identity. A separate sensitivity clustered by substrate protein and retained the positive difference (Supplementary Fig. S5c,d). The baseline kinase features came from the historical first-256 representation, whereas KinCROSS used catalytic-domain inputs and a different substrate readout. These input and pooling differences prevent attribution of the gain solely to cross-attention or an explicit interaction term. The endpoint remains site-label discrimination, not identification of a unique upstream kinase at a fixed site.

#### S2.7. Sequence-motif reference models

Additional reference predictors were included to distinguish performance attributable to the structure-aware interaction model from information recoverable through local phosphorylation motifs.

A pooled position-weight matrix was constructed using phosphosite-centred sequence windows spanning seven residues upstream and downstream of the target phosphorylation position. Amino-acid frequencies were estimated from the designated training collection using add-one pseudocount correction and converted to log-odds scores relative to the empirical amino-acid composition of the corresponding training windows. A gap symbol was retained to accommodate phosphorylation windows overlapping protein termini.

The pooled-motif reference achieved AUROC 0.5627 and AUPRC 0.1906 on the same frozen MAPK-family test partition used for KinCROSS evaluation.

A group-plus-sequence logistic regression model was trained using one-hot encoded substrate windows spanning seven residues on either side of the phosphosite and Manning kinase-group annotations. It achieved AUROC 0.7189 and AUPRC 0.3040 on the held-out MAPK-family test partition. All MAPK test kinases belonged to the CMGC group, making the group main effect constant on this split. A separately evaluated sequence-by-group interaction model achieved AUROC 0.8717 and AUPRC 0.5484 on the same partition.

Kinase-specific experimental motif references were evaluated only on appropriately matched subsets for which the corresponding biochemical specificity information was available. Because the canonical test partition withheld an entire catalytic family, a kinase-specific position-weight matrix could not be fitted directly for its test kinases using only the family-disjoint training annotations.

The motif-based reference comparisons were therefore interpreted according to their available molecular information and evaluation coverage rather than assumed to be interchangeable with the complete structure-aware prediction framework.

#### S2.8. Effective substrate representation and architectural sensitivity

The released KinCROSS implementation accepts 101 residue-level substrate embeddings centred on the candidate phosphoacceptor. Inspection of the prediction forward path confirmed that only the central substrate-query output (index 50) is selected for concatenation with the global kinase representation.

Accordingly, noncentral explicit substrate tokens do not directly contribute to the final prediction through aggregation of cross-attention outputs. This architectural property was distinguished from the contextual information encoded by the frozen SaProt representation at the central position.

An empirical substrate-occlusion analysis was conducted on 12 June 2026 using an earlier development checkpoint rather than the released KinCROSS ensemble. The exact checkpoint used for this analysis was not recorded, so the findings are reported as observations from an earlier model and are not attributed to KinCROSS. Perturbing explicit neighbouring tokens and perturbing the underlying sequence or structural context used to generate the central pretrained embedding represent different interventions and should not be considered equivalent.

This architectural characterisation describes the frozen KinCROSS forward path and does not involve modification or retraining of the released checkpoints.

### Supplementary Note S3. Specificity decomposition, paralog discrimination and independent biological controls

#### S3.1. Construction of the balanced kinase–substrate compatibility landscape

To investigate how kinase-specific recognition information is organised across the human kinome, we analysed the fully crossed prediction matrix from the frozen, released KinCROSS catalytic-domain-input KinCROSS ensemble (seeds 42, 43 and 44). The released atlas comprised 383 kinases and 464,604 candidate phosphorylation sites, yielding 177,943,332 kinase–site scores. All kinases were evaluated against the same phosphosite universe, producing a balanced computational matrix suitable for separating kinase-specific, site-specific and pair-specific contributions to predicted compatibility.

For each kinase–site combination, the three seed-specific sigmoid scores were averaged and the result was converted back to the logit scale. Let $z_{ks}$ denote this ensemble compatibility logit for kinase $k$ and phosphosite $s$. Each prediction was decomposed as

$$z_{ks} = \mu + \alpha_k + \beta_s + \gamma_{ks},$$

where $\mu$ denotes the grand mean of the prediction matrix, $\alpha_k$ represents the kinase-specific main effect, $\beta_s$ represents the phosphosite-specific main effect and $\gamma_{ks}$ represents the kinase-by-site interaction component.

The corresponding components were defined as

$$\mu = \bar{z}_{\cdot\cdot},$$

$$\alpha_k = \bar{z}_{k\cdot} - \mu,$$

$$\beta_s = \bar{z}_{\cdot s} - \mu,$$

and

$$\gamma_{ks} = z_{ks} - \bar{z}_{k\cdot} - \bar{z}_{\cdot s} + \mu.$$

Here, $\bar{z}_{k\cdot}$ denotes mean compatibility for kinase $k$ across all evaluated phosphosites, and $\bar{z}_{\cdot s}$ denotes mean compatibility for phosphosite $s$ across the complete kinase panel.

Because every kinase was evaluated against every phosphosite, the decomposition was balanced, and its centred main effects and interaction residual were orthogonal. This enabled total predicted logit variance to be partitioned into contributions associated with kinase identity, phosphosite properties and kinase–phosphosite interactions.

In the released KinCROSS matrix, the site-specific component accounted for 51.327% of total predicted logit variance, the kinase-specific component for 13.131% and the kinase-by-site interaction for 35.541% (Supplementary Table S11). The small difference from 100% reflects rounding. The earlier 397-kinase, 464,766-site matrix and its corresponding variance decomposition were generated by the historical first-256-residue ensemble, not KinCROSS.

**Supplementary Table S11. Variance components of the fully crossed released KinCROSS prediction matrix.**

| Variance component | Interpretation | Percentage of total variance |
| --- | --- | ---: |
| Site-specific effect ($\beta_s$) | Site-wide compatibility independent of kinase identity | 51.327% |
| Kinase-specific effect ($\alpha_k$) | General compatibility tendency associated with kinase identity | 13.131% |
| Pair-specific interaction ($\gamma_{ks}$) | Additional information associated with a particular kinase–site combination | 35.541% |

These variance shares characterise the model-derived compatibility landscape and are not estimates of universal biological substrate-recognition specificity.

#### S3.2. Nested decomposition of catalytic-family and paralog-level specificity

To investigate the hierarchical organisation of the pair-specific interaction component, kinases were assigned to catalytic families according to the Manning classification.

Family annotations were available for 381 of the 383 kinases in the released KinCROSS atlas, corresponding to 105 catalytic families. The two kinases without an assigned family contributed to the overall compatibility decomposition in S3.1 but were excluded from the family-nested analysis. Between-family and within-family shares were calculated on the mapped-kinase subset only.

The kinase-by-site interaction component was partitioned into between-family and within-family contributions. The between-family component described variation associated with shared recognition patterns among members of the same catalytic family, whereas the within-family component captured residual differences among individual kinase members after accounting for their family-level recognition profile.

Of the pair-specific interaction variance among family-annotated KinCROSS kinases, 97.921% was attributable to between-family differences and 2.079% to within-family variation. Restricting the analysis to families with at least one, two or three members yielded within-family shares of 2.079%, 2.194% and 2.663%, respectively. Thus, the small within-family fraction was not solely attributable to singleton families.

Within-family interaction variance differed across families. In squared logit units, STE20 exhibited variance of 0.04811, CDK 0.02641 and MAPK 0.01907 (Supplementary Table S12). These values describe the released KinCROSS residual profiles, rather than the corresponding measurements from the historical first-256 matrix.

**Supplementary Table S12. Family-level specificity decomposition of the released KinCROSS atlas and selected family comparisons.**

| Measurement | Value |
| --- | ---: |
| Family-annotated atlas kinases | 381 |
| Represented catalytic families | 105 |
| Between-family share of interaction variance | 97.921% |
| Within-family share of interaction variance | 2.079% |
| Within-family share, minimum family size 2 | 2.194% |
| Within-family share, minimum family size 3 | 2.663% |
| CDK within-family interaction variance (squared logits) | 0.02641 |
| STE20 within-family interaction variance (squared logits) | 0.04811 |
| MAPK within-family interaction variance (squared logits) | 0.01907 |

These measures describe relative variation in the analysed prediction matrix and should not be interpreted as directly measured biological equivalence or the number of distinct kinase substrates.

##### S3.3. Fixed-site kinase competition and candidate-pool difficulty

To distinguish molecular compatibility prediction from assignment of a particular upstream kinase, we evaluated fixed-site candidate-ranking tasks. Within each query, the substrate and phosphorylation position were held constant while candidate kinase identity varied. Scores were ranked against the recorded kinase annotation, which does not establish that other candidate kinases are experimentally inactive at that site.

Two separate competition regimes had different candidate pools and evaluation procedures. An embedding-nearest regime selected competitors by molecular-embedding proximity and was evaluated using the historical first-256-residue ensemble. On 2,404 queries, that model achieved top-1 accuracy 0.4430, mean candidate-set chance 0.1308, mean reciprocal rank (MRR) 0.6151 and mean within-query AUROC 0.7638. The original embedding-nearest candidate pool did not have sufficient coverage in the domain-only released atlas for an equivalent KinCROSS comparison; these values are therefore reported as historical results.

A separate same-family regime used a fixed pool of 14 candidates for each of 2,706 MAPK-positive queries. On this identical candidate panel, the historical first-256 ensemble yielded pooled candidate-row AUROC 0.4807, top-1 accuracy 0.0251 and MRR 0.1584. Direct inference using the frozen KinCROSS catalytic-domain checkpoints yielded pooled AUROC 0.4824, top-1 accuracy 0.0089 and MRR 0.1359. The released KinCROSS atlas covered all 14 candidates for 2,051 of these queries; atlas-score lookup on that complete subset gave pooled AUROC 0.4824, top-1 accuracy 0.0078 and MRR 0.1358. The candidate-count chance top-1 accuracy in the 14-candidate regime was 1/14 (0.0714).

**Supplementary Table S13. Fixed-site kinase rankings under distinct historical and released KinCROSS candidate regimes. AUROC is a mean of within-query values for embedding-nearest competition and a pooled candidate-row measure for same-family competition.**

| Scorer and candidate regime | Queries | Top-1 | MRR | AUROC |
| --- | ---: | ---: | ---: | ---: |
| Historical first-256; embedding-nearest | 2,404 | 0.4430 | 0.6151 | 0.7638 |

| Scorer and candidate regime | Queries | Top-1 | MRR | AUROC |
| --- | ---: | ---: | ---: | ---: |
| Historical first-256; 14 same-family | 2,706 | 0.0251 | 0.1584 | 0.4807 |
| Frozen KinCROSS; 14 same-family, direct scoring | 2,706 | 0.0089 | 0.1359 | 0.4824 |
| Released KinCROSS atlas; complete 14-candidate subset | 2,051 | 0.0078 | 0.1358 | 0.4824 |

These results show that exact identification of the recorded upstream kinase was especially weak within the tested same-family pools. Because the embedding-nearest and same-family tasks used different candidate sets and AUROC aggregation, their numerical performances should not be treated as directly interchangeable.

##### S3.4. Independent evaluation using experimentally measured kinase-specificity matrices

To examine biochemical information not derived from KinCROSS training, we evaluated independently measured peptide-library specificity profiles from published human serine/threonine and tyrosine kinase atlases. These profiles describe experimentally measured intrinsic peptide-recognition preferences rather than condition-specific cellular kinase activity.

In the predefined same-family comparison with Kinase Library [12, 13] coverage, 2,694 phosphosite queries each had 12 candidate kinases, giving 32,328 kinase–phosphosite candidate scores. Direct inference with the frozen KinCROSS checkpoints on these exact candidate keys achieved pooled AUROC 0.4841, top-1 accuracy 0.0097 (26 of 2,694 queries) and MRR 0.1611. On the same panel, the independent Kinase Library predictor achieved pooled AUROC 0.5539, top-1 accuracy 0.0817 (220 queries) and MRR 0.2676. Random top-1 accuracy for 12 equally eligible candidates is 0.0833.

The 95% intervals for the direct KinCROSS scores, calculated from 2,000 bootstrap resamples at the query level, were 0.4827–0.4855 for pooled AUROC, 0.0063–0.0137 for top-1 and 0.1567–0.1656 for MRR. The Kinase Library pooled AUROC had a kinase-clustered 95% CI of 0.5149–0.6052; this interval used a different resampling unit and is not directly comparable in precision with the query-bootstrap KinCROSS intervals.

The released atlas provided complete coverage of all 12 candidates for 2,044 of the 2,694 queries. On that subset, released-atlas scores gave pooled AUROC 0.4841, top-1 0.0088 and MRR 0.1615; the corresponding Kinase Library measurements gave 0.5517, 0.0788 and 0.2664, respectively. This subset is reported separately from direct checkpoint inference on the complete predefined pool.

**Supplementary Table S14. Same-family kinase attribution on the predefined 12-candidate pool and its released-atlas-covered subset. The fixed-fusion result is omitted because its candidate-level scoring provenance could not be traced.**

| Scorer and cohort | Pooled AUROC | Top-1 | MRR |
| --- | ---: | ---: | ---: |
| Historical first-256; full 2,694 queries | 0.4860 | 0.0367 | 0.1952 |
| Frozen KinCROSS; direct, full 2,694 queries | 0.4841 | 0.0097 | 0.1611 |
| Kinase Library; full 2,694 queries | 0.5539 | 0.0817 | 0.2676 |

| Scorer and cohort | Pooled AUROC | Top-1 | MRR |
| --- | ---: | ---: | ---: |
| Released KinCROSS atlas; covered 2,044 queries | 0.4841 | 0.0088 | 0.1615 |
| Kinase Library; covered 2,044 queries | 0.5517 | 0.0788 | 0.2664 |
| Chance (12 candidates) | 0.5000 | 0.0833 | 0.2586 |

The experimentally measured specificity matrices also showed substantial similarity among selected related kinase pairs. Cosine similarity of mean-centred $\log_2$ biochemical profiles was 0.927 for ERK1–ERK2, 0.924 for p38$\alpha$–p38$\beta$ and 0.866 for SRC–YES. These observations are consistent with overlap in intrinsic peptide preferences, but neither experimental specificity scores nor KinCROSS scores independently establish the acting enzyme at a cellular phosphosite.

##### S3.5. Correspondence between substrate recognition and inhibitor cross-reactivity

To test whether overlap in model-derived substrate recognition corresponded to an independently measured molecular property, we compared the correlation between kinase interaction-residual profiles with similarity in quantitative inhibitor-response profiles from ChEMBL. Kinase pairs were required to have at least 30 co-measured inhibitor compounds. The inhibitor measurements were independent of KinCROSS training, whereas substrate-recognition similarities were computed from the corresponding model's predicted interaction residuals.

Using the released KinCROSS residual profiles on 1,193 retained same-family kinase pairs, the association with inhibitor-response similarity was positive (Spearman $\rho = 0.4069$, 95% CI 0.3114–0.4998). Among 6,577 kinase pairs belonging to different catalytic families within a broader Manning group, the association was weaker ($\rho = 0.0704$, 95% CI $-0.0164$ to 0.1556). Confidence intervals followed the kinase-resampling procedure used in the archived comparison.

For context, the historical first-256 ensemble yielded $\rho = 0.2601$ (95% CI 0.1440–0.3645) among 1,194 same-family pairs, and $\rho = 0.0407$ (95% CI $-0.0449$ to 0.1282) among 6,581 cross-family, within-group pairs. These estimates are model-specific and reflect distinct residual representations and kinase-pair coverage.

The correspondence between two molecular similarity measures does not imply equivalent cellular phosphorylation targets or inhibitor sensitivity in a given biological condition.

##### S3.6. Annotation ambiguity and apparent false-negative kinase assignments

An additional limitation of exact-kinase attribution arises from the incomplete and potentially overlapping nature of curated kinase–substrate annotations. Candidate kinases without the recorded upstream-kinase label cannot automatically be regarded as experimentally established non-phosphorylating alternatives.

Using the January exact-site annotation snapshot, 932 of the 2,694 predefined 12-candidate queries (34.60%) contained at least one alternative kinase independently annotated as phosphorylating the same residue. The analogous count on the original 14-candidate panel was 935 of 2,706 queries

(34.55%). An expanded annotation screen flagged 1,810 of the 2,694 predefined 12-candidate queries (67.19%). These percentages are specific to the candidate pools and annotation snapshots used.

We repeated pooled candidate-row discrimination on the subset with complete released KinCROSS atlas coverage after excluding queries carrying independently annotated alternative kinases. With January annotation evidence, 1,112 queries remained and pooled AUROC was 0.4815; using the expanded annotation evidence, 569 queries remained and pooled AUROC was 0.4861. Neither exclusion yielded robust discrimination of the recorded kinase identity.

These analyses highlight the dependence of fixed-site ranking evaluation on annotation completeness and candidate-pool composition. In particular, excluding documented alternative upstream kinases does not demonstrate that all remaining alternatives are true biochemical negatives.

#### S3.7. Relationship between model-derived paralog resolvability and literature co-assignment

We next investigated whether variation in model-derived kinase-pair discrimination corresponded to patterns of shared kinase assignments in the curated phosphorylation literature. Annotation categories distinguished multiple within-family assignments supported by different references, cross-family assignments and multiple assignments originating from a single reference. These categories were considered separately because shared annotations may reflect overlapping recognition, differences in cellular context or research coverage rather than interchangeable biochemical activity.

For each same-family kinase pair $(A, B)$, model-derived resolvability was defined as the variance across phosphosites of the difference between their pair-specific interaction profiles from the released KinCROSS atlas:

$$R_{AB} = \mathrm{Var}_s \left( \gamma_{As} - \gamma_{Bs} \right).$$

Higher values indicate greater variation in the relative predicted recognition preferences of the two kinases across the evaluated phosphosite universe.

At the individual-site level, the original comparisons matched ambiguity-associated and single-assignment control sites by Manning family, residue type and substrate protein. Retaining the original matches with complete released-atlas coverage yielded 361 matched site pairs. The mean difference in within-family score separation was $-0.0058$ (95% CI $-0.0158$ to 0.0033), with confidence intervals from 2,000 matched-pair bootstrap resamples. Thus, this site-level comparison did not establish a difference.

At the kinase-pair level, 713 of 1,337 KinCROSS-covered same-family pairs had literature-supported site co-assignment. Greater KinCROSS-derived resolvability was associated with lower co-assignment frequency: the unadjusted linear-probability coefficient was $-1.1085$ (95% CI $-1.5363$ to $-0.7128$). After adjustment for the number of supporting literature references, the coefficient was $-1.0662$ (95% CI $-1.4471$ to $-0.7053$), per unit of KinCROSS resolvability variance. The scale-free Spearman correlation between KinCROSS resolvability and archived shared-site counts was $\rho = -0.245$. Confidence intervals for the regression coefficients were obtained using 2,000 kinase-pair bootstrap resamples.

The kinase-pair association was therefore interpreted separately from the unresolved matched-site comparison. Literature co-assignment is influenced by research intensity and assay context, and neither analysis identifies which kinase acts directly on a specific phosphosite under a particular cellular condition.

#### S3.8. Summary of specificity-resolution controls

In the released KinCROSS atlas, 97.9% of kinase-by-site interaction variance among Manning-annotated kinases lay between catalytic families, with 2.1% attributable to within-family variation. On the predefined 12-candidate same-family panel, direct scoring with the frozen KinCROSS checkpoints ranked the recorded kinase first in 26 of 2,694 queries (0.97%), against a candidate-count random expectation of 8.33%. The independent Kinase Library specificity profiles ranked the recorded kinase first in 220 queries (8.17%).

KinCROSS-derived kinase-pair resolvability was associated with literature co-assignment, whereas the matched-site score-gap comparison remained unresolved. The inhibitor-profile analysis provided a separate correspondence between model-derived substrate-recognition similarity and independent experimental inhibitor-response similarity. Collectively, these findings support strong family-level structure in predicted compatibility but limited reliable exact-kinase attribution in the evaluated candidate pools; they do not establish universal biological limits to kinase specificity.

#### S3.9. Comparison with annotation-frequency and motif-based attribution baselines

A separate historical diagnostic compared kinase-attribution scores with annotation-frequency and sequence-motif references on 2,313 fixed-site queries (12,636 candidate rows). The queries were drawn from the original KinCROSS training partition. Although the reference baselines withheld the query sites during their own fitting, the frozen KinCROSS checkpoints were trained on the original partition. Accordingly, this is a training-supported diagnostic, not an independent held-out test of kinase attribution.

On the full historical 2,313-query panel, the first-256 ensemble achieved top-1 accuracy 0.4981, compared with 0.6239 for the annotation-frequency prior, 0.4998 for motif nearest neighbour and 0.4847 for the per-kinase position-weight matrix; candidate-count chance was 0.2660. These results are reported as historical-model comparisons.

For a common-coverage comparison including released KinCROSS, we restricted all predictors to the same 1,739 queries (9,658 candidate rows, 206 kinases) having complete atlas coverage. Top-1 accuracy was 0.4485 for released KinCROSS, 0.4917 for the historical first-256 model, 0.5975 for annotation frequency, 0.4715 for motif nearest neighbour and 0.4606 for the per-kinase position-weight matrix. Candidate-count chance on this subset was 0.2641.

The shared-coverage comparison again favoured the annotation-frequency prior over both KinCROSS representations on this training-supported panel. Its results should not be conflated with the independent MAPK-family classification test or the predefined 12-candidate attribution benchmark.

### Supplementary Note S4. Cellular-context investigations and targeted kinase-attribution interventions

#### S4.1. Distinguishing intrinsic compatibility from cellular kinase attribution

The released KinCROSS ensemble estimates intrinsic kinase–phosphosite compatibility. Cellular kinase attribution also depends on temporal regulation, recruitment, localisation and perturbation context. Compatibility, family recognition, fixed-site kinase ranking and experimentally measured phosphorylation responses are therefore evaluated as separate outcomes.

The following analyses include independent experimental controls, historical model-development branches and direct KinCROSS reanalyses. Model provenance and the biological unit of replication are specified for each evaluation. Population-level separation of phosphorylation programmes provides evidence about associated substrate populations. Assignment of a directly acting kinase requires additional experimental evidence.

#### S4.2. Influence of evaluation regime on exact-kinase attribution

The previously juxtaposed MRR values originated from different historical model-development experiments. The ordinary-holdout control used seed 42 from an earlier rank-supervision pilot model and achieved MRR 0.61846 on 979 same-family Ser/Thr queries. Candidate pools ranged from 2 to 77 kinases (median four), and 168 queries carried the recorded seen-kinase flag. This benchmark therefore mixes recorded seen and unseen query categories. The expanded-masterdata CDK/MAPK-holdout control used a different seed-42 checkpoint and achieved MRR 0.06183 on 1,999 evaluable queries with 49 decoys per query. Differences in training corpus and candidate pools accompany the holdout-regime difference, preventing attribution of the numerical change solely to family exclusion.

A separate specificity-supervised pilot, selected at epoch zero, yielded Pearson correlations of 0.4079 for Ser/Thr and 0.6238 for Tyr specificity-profile entries on 52 withheld kinases. Its same-family Ser/Thr attribution MRR was 0.5632 on 864 queries, compared with a recorded random baseline of 0.5778. These results belong to an independent trained branch.

A historical full-sequence-neighbour competitor experiment also failed its predefined minimum winning fraction of 0.60. Seed-42 winning fractions were 0.5577 for kinase holdout, 0.4954 for family holdout and 0.5197 for substrate holdout. These experiments establish limitations of their respective historical configurations. The frozen KinCROSS ensemble requires its own evaluation results.

#### S4.3. Temporal discrimination of CDK1- and CDK2-associated phosphorylation programmes

We analysed palbociclib-synchronised RPE-1 phosphoproteomics from PXD047266 [14]. The preserved data contain 13,299 complete eight-phase profiles from 4,057 proteins, with unique accession–position keys. Replicate measurements were averaged within each phase using available measurements. The mitotic-response score was the mean of G2/M and M/G1 minus the mean of G1/S and S.

The January annotation mapping identified 141 CDK1-only and 157 CDK2-only sites. Forty-seven sites annotated to both kinases were excluded. Mean scores were 0.38086 and 0.03731, respectively, giving a difference of 0.34355. The one-sided Mann–Whitney test gave $P = 3.06 \times 10^{-5}$ and AUC 0.63450.

The archived protein-mean comparison gave a difference of 0.29028 (95% CI 0.14981–0.43902), with permutation $P \approx 0.0002$. Three proteins contributed sites to both annotation groups. Excluding these mixed-group proteins left 105 CDK1-group and 112 CDK2-group proteins, with difference 0.26623 (protein bootstrap 95% CI 0.13099–0.40226) and protein-label permutation $P = 0.00010$ in 10,000 permutations.

Annotation ascertainment remains a limitation. Cell-cycle-focused publications contributed annotations for 137 of 141 CDK1-only sites and 100 of 157 CDK2-only sites. The measured profiles support phosphorylation-programme separation. Their annotation-group contrast provides limited evidence about the directly acting kinase at individual sites.

On the 294-site common KinCROSS cohort, fixed-site CDK1/CDK2 accuracy was 0.483 for KinCROSS, 0.571 for the temporal score and 0.531 for a fixed, label-free scaled sum. The combined-minus-temporal difference was $-0.0408$ (protein-cluster 95% CI $-0.1262$ to 0.0418). Incremental attribution value beyond the temporal measurement remained unresolved.

**Supplementary Table S15. Phase-resolved comparison of CDK1- and CDK2-associated phosphorylation programmes.**

| Measurement | Value |
| --- | ---: |
| ProteomeXchange accession | PXD047266 |
| Cellular system | Palbociclib-synchronised RPE-1 |
| Measured phosphorylation sites | 13,299 |
| Cell-cycle phases | 8 |
| CDK1-associated mean mitotic-response score | 0.381 |
| CDK2-associated mean mitotic-response score | 0.037 |
| Difference | 0.344 |
| Effect-size AUC | 0.635 |
| Statistical significance | $P = 3.1 \times 10^{-5}$ |

##### S4.4. Cyclin-dependent substrate recruitment as a source of kinase discrimination

The SIMBA [15] recruitment analysis used protein-wide cyclin-docking measurements to construct 40 fixed-site queries, 124 kinase comparisons and 21 independent substrate proteins. Scores used the maximum measured tiling signal for cyclin partners distinguishing the two candidate CDKs. Comparisons supported only by shared partners, including CDK4 versus CDK6, were excluded. This protein-wide recruitment proxy supplies contextual information about the substrate protein.

Recruitment favoured the annotated kinase in 74 of 124 comparisons. Pair-weighted accuracy was 0.59677, query-weighted accuracy was 0.58333 and substrate-weighted accuracy was 0.62704 (substrate-bootstrap 95% CI 0.45714–0.78279). A substrate-level sign-flip test gave two-sided $P = 0.1348$.

On identical comparisons, substrate-weighted accuracy was 0.31117 for released KinCROSS, 0.75056 for January annotation popularity and 0.53287 for a fixed scaled KinCROSS–recruitment sum. The combined-minus-popularity difference was $-0.21769$ (95% CI $-0.47882$ to 0.06710). Improvement over the annotation-frequency control remained unresolved.

**Supplementary Table S16. Cyclin-docking recruitment evaluation.**

| Measurement | Value |
| --- | ---: |
| Queries | 40 |
| Kinase comparisons | 124 |
| Independent proteins | 21 |
| Correct recruitment comparisons | 74 |
| Pair-weighted accuracy | 0.59677 |
| Query-weighted accuracy | 0.58333 |
| Substrate-weighted accuracy | 0.62704 (0.45714–0.78279) |
| Substrate sign-flip test | $P = 0.1348$ |
| KinCROSS substrate-weighted accuracy | 0.31117 |
| January popularity substrate-weighted accuracy | 0.75056 |

##### S4.5. Subcellular localisation and kinase-candidate reranking

The historical localisation challenge deliberately selected kinase pairs for which the underlying model had already ranked the annotated kinase below its competitor. The reported 25.5%, 52.9% and 68.0% values measure correction of these selected pairwise errors. Reranking exchanged a single candidate pair and could improve the query rank by at most one position. The generating checkpoints were earlier site-centred development models.

Original kinase-cluster intervals were 23.2–30.2% for MAPK and 58.6–83.0% for CDK. The EGFR, ERBB2 and ERBB4 estimate used three kinase clusters. These estimates concern a selected error cohort.

A retrospective KinCROSS sensitivity recovered exact site keys and deduplicated repeated seed-level pair records. It retained 2,443 MAPK, 1,206 CDK and 81 EGFR-family pairs. Pairwise winning fractions for KinCROSS, frozen localisation and their fixed scaled sum were 0.314/0.414/0.321, 0.408/0.746/0.615 and 0.160/0.679/0.284, respectively. Combined scores performed below localisation alone in all three cohorts. Historical error selection limits generalisation to the full released KinCROSS test population.

Released KinCROSS within-family interaction variances are 0.02641 for CDK and 0.01907 for MAPK in squared-logit units. These descriptive variances supply no causal explanation for localisation performance.

**Supplementary Table S17. Historical localisation correction of selected pairwise errors.**

| System | Error-correction fraction | Original kinase-cluster interval |
|:---|---:|---:|
| MAPK | 25.55% | 23.2–30.2% |
| EGFR/ERBB2/ERBB4 | 52.88% | Three kinase clusters |
| CDK | 68.03% | 58.6–83.0% |

#### S4.6. Evaluation of static cellular annotations

The pooled static-context evaluation contained 448 pair/context–site observations across 48 kinase-paralog pairs, corresponding to 208 unique phosphosites and 193 substrate proteins. Human Protein Atlas expression agreed with the response-selected paralog in 199 of 405 eligible observations (49.14%, nominal binomial $P = 0.7656$). UniProt localisation agreed in 83 of 149 observations (55.70%, nominal $P = 0.1898$).

Substrate-cluster 95% intervals were 43.31–54.65% for expression and 44.51–66.05% for localisation. Pair-cluster intervals also included 50%. ComplexPortal retained 1,918 of 2,498 complexes after requiring a PubMed reference, at least two participants, no citation overlap with the training-reference publications and no phosphorylation-related description. The graph contained 3,128 proteins. Among the 448 observations, 136 had a represented substrate, but none had both candidate kinases represented. Joint coverage was zero, making this control infeasible under the declared eligibility rule. These independent annotation controls provide statistically unresolved exact-paralog discrimination. Their repeated observations require cluster-aware uncertainty.

#### S4.7. Family-locked contrastive training

The family-locked experiment was an independent fine-tuning branch initialised from checkpoint bytes matching the three catalytic-domain KinCROSS seeds. Its updated weights and additional training objectives have separate model provenance. Four arms were evaluated, comprising baseline, family-only contrastive, pairwise-head-only and full interventions.

For the family-only arm, CDK1/CDK2 pairwise accuracies across seeds 42/43/44 changed from 0.45228, 0.51840 and 0.49969 to 0.46850, 0.54523 and 0.54148, respectively. Their means were 0.49012 and 0.51840. The 1,603-query CDK challenge was also used for checkpoint selection, limiting its interpretation as an independent assessment.

On the independent MAPK challenge of 3,338 queries and 29 candidates, accuracies changed from 0.42291, 0.46202 and 0.44733 to 0.50768, 0.44358 and 0.42051, respectively. Two seeds decreased. The three-seed mean changed from 0.44409 to 0.45726, with inconsistent direction.

The pairwise-discriminator arms used an additional trained binary head and were evaluated separately. The held-out MAPK partition of this experiment contains positives.

#### S4.8. Integration of measured kinase-specificity matrices for attribution

A historical model-development experiment integrated base-model scores with pocket-neighbour and sparse-PSSM biochemical reference scores using frozen logistic combination parameters. The fitting scheme separated true-kinase identities between fitting and assessment and used leave-family-out biochemical reference construction. This experiment used historical prediction files.

The archived paired-query summaries dropped unavailable candidate scores independently for each method. Here we retained identical finite candidate rows before computing each method's ranks, with paired substrate-protein bootstrap intervals. Among 469 kinase-holdout queries from 234 proteins, baseline MRR was 0.19207, pocket-neighbour integration MRR was 0.22701 and sparse-PSSM integration MRR was 0.20418. Paired differences were 0.03494 (95% CI 0.01746–0.05353) and 0.01211 (0.00501–0.01916).

Among 440 family-holdout queries from 215 proteins, baseline MRR was 0.22976. Integrated values were 0.22351 and 0.22396. Paired differences were −0.00624 (95% CI −0.02478 to 0.01237) and −0.00580 (−0.02202 to 0.01093). Family-holdout improvement remained unresolved. The earlier Holm-adjusted tests concern a different candidate-row comparison and cannot be applied to these corrected estimates.

**Supplementary Table S18. Independent attribution-development experiments.**

| Evaluation | Reference | Intervention | Paired difference or limitation |
| --- | ---: | ---: | ---: |
| CDK family-only training | 0.49012 | 0.51840 | Used for checkpoint selection |
| MAPK family-only training | 0.44409 | 0.45726 | Two of three seeds decreased |
| Kinase holdout, pocket MRR | 0.19207 | 0.22701 | 0.03494 (0.01746–0.05353) |
| Kinase holdout, sparse MRR | 0.19207 | 0.20418 | 0.01211 (0.00501–0.01916) |
| Family holdout, pocket MRR | 0.22976 | 0.22351 | −0.00624 (−0.02478 to 0.01237) |
| Family holdout, sparse MRR | 0.22976 | 0.22396 | −0.00580 (−0.02202 to 0.01093) |

#### S4.9. Interpretation of cellular-context findings

Independent temporal measurements distinguish CDK-associated phosphorylation programmes, with annotation ascertainment remaining a limitation. Recruitment and pooled static annotations provide limited or statistically unresolved exact-kinase discrimination. Targeted localisation results describe selected historical model errors, and combined KinCROSS scores perform below localisation alone on the recovered cohorts.

Independent training interventions show checkpoint-selection and seed-consistency limitations. Historical biochemical-reference integration improves the matched kinase-holdout evaluation, while its corrected family-holdout comparison remains unresolved. Cellular compatibility, family recognition and exact-kinase attribution therefore retain separate evidential scopes.

#### S4.10. Directional response to kinase perturbation

The original directional evaluation covered 80 kinases, 230 experiments and 404 kinase–experiment pairs. Its checkpoint bytes match the catalytic-domain KinCROSS seeds, but its prediction pipeline passed one-based site positions directly into a zero-based embedding-window operation and averaged raw logits. Seed effects were +0.0349, +0.0342 and −0.0124, with ensemble effect +0.0263 and cluster intervals spanning zero. This earlier prediction pipeline requires explicit provenance.

A correctly centred released-KinCROSS sensitivity retained 24,074 sequence-verified site keys, 73 kinases, 193 experiments and 361 kinase–experiment pairs from the same three source collections. Kinase inhibition or downregulation defined the expected decrease direction. The endpoint contrasted the highest score-ranked decile with remaining measured sites, requiring at least 50 sites and five top-decile sites per pair.

Pair-weighted seed effects were +0.09297, +0.08049 and +0.11987. The released ensemble effect was +0.10927, with kinase-cluster 95% CI 0.04522–0.16974 and experiment-cluster CI 0.03992–0.17588. Its paired advantage over the site-only score was +0.07615 (kinase-cluster CI 0.01949–0.13209). Under equal kinase weighting, the effect was +0.08068 with CI −0.00135 to 0.16105. Support therefore depends on the weighting estimand, and generalisation across kinases remains uncertain. Cohort, coordinate and aggregation changes accompany the revised results.

The intervals in the preceding paragraph are from the archived figure-analysis output; the number of resamples, seed and generating script for that output were not recovered. The resampling sensitivity below was performed separately.

**Composition of the final cohort.** The three source collections (labelled A, B and C in Supplementary Table S4.10a) are groupings of source publications, not three independent studies. The 361 pairs arise from 26 publications: 19 in Collection A (156 pairs, 83 experiments), 1 in Collection B (160 pairs, 92 experiments) and 6 in Collection C (45 pairs, 18 experiments). The largest single publication (Hijazi et al., PMID 31959955) contributed 160 of 361 pairs (44.3%) and 92 of 193 experiments (47.7%). Omitting each publication in turn left the pair-weighted ensemble effect between +0.0796 (omitting the largest publication) and +0.1231; 18 of the 26 publications had a positive mean effect and 8 a negative one. The effect was +0.1093 with pair weighting, +0.1110 with experiment weighting, +0.0807 with kinase weighting and +0.1119 with publication weighting. Bootstrap intervals for the pair-weighted effect (5,000 draws, seed 20260922) were 0.0458 to 0.1691 resampling kinases, 0.0416 to 0.1758 resampling experiments and 0.0265 to 0.1497 resampling publications; the last treats publications as independent, which shared reagents and datasets may violate. The paired advantage over the site-only score (+0.0762) had intervals of 0.0211 to 0.1327 (kinases), 0.0252 to 0.1317 (experiments) and −0.0188 to 0.1260 (publications), so the advantage was not distinguishable from zero when publications were resampled. Leave-one-collection-out ensemble effects were +0.1269 (omitting Collection A), +0.0796 (B) and +0.1167 (C). The leave-one-publication-out values are sensitivity ranges, not confidence intervals.

**Overlap with training supervision.** Four of the 26 publications (PMIDs 17016520, 17389395, 19651622 and 25247763; 38 pairs) appear among the references recorded for training-positive relationships. This is a lower bound, because reference metadata were missing for 8,280 of the 17,934 recorded training rows in that check. Excluding these publications gave a pair-weighted effect of +0.1025 (323 pairs, 22 publications; intervals 0.0314 to 0.1690 resampling kinases, 0.0291 to 0.1766 experiments and 0.0051 to 0.1444 publications). At the level of individual measurements, removing measured sites that are training-positive for the same kinase (2,026 of 885,276 measurements; 199 pairs affected; two pairs fell below the minimum site count) gave a pair-weighted effect of +0.1030 (359 pairs; kinase interval 0.0453 to 0.1603) and a paired advantage over the site-only score of +0.0766 (0.0264 to 0.1315). Removing measured sites that are training-positive for any kinase (107,718 measurements, 12.2%; 354 pairs remaining) gave +0.0970 (kinase interval 0.0371 to 0.1595) but reduced the paired advantage over the site-only score to +0.0475 (kinase interval −0.0017 to 0.1000; experiment interval −0.0076 to 0.1082). These analyses re-scored the released ensemble from the archived atlas matrix; no model was retrained. Publication-level overlap does not show that the perturbation fold-change data themselves were used in training.

**Supplementary Table S4.10a. Source publications of the final perturbation cohort (361 kinase–experiment pairs).** PMID, PubMed identifier; Mean, mean ensemble top-decile minus remaining-site effect over that publication's pairs; Overlap, publication appears among the references recorded for training-positive relationships. Dataset accessions were not recovered for this analysis.

| PMID | Coll. | Pairs | Exp. | Mean | Publication | DOI | Overlap |
| --- | --- | ---: | ---: | ---: | --- | --- | --- |
| 22210691 | A | 32 | 4 | +0.047 | Mertins et al., Mol Cell Proteomics (2012) | 10.1074/mcp.M111.014423 | no |
| 19651622 | A | 30 | 8 | +0.212 | Pan et al., Mol Cell Proteomics (2009) | 10.1074/mcp.M900285-MCP200 | yes |
| 26060313 | A | 15 | 13 | +0.091 | Wilkes et al., Proc Natl Acad Sci U S A (2015) | 10.1073/pnas.1423344112 | no |
| 23592840 | A | 13 | 5 | −0.029 | Zhuang et al., Sci Signal (2013) | 10.1126/scisignal.2003572 | no |
| 25850435 | A | 12 | 9 | +0.007 | Stuart et al., Mol Cell Proteomics (2015) | 10.1074/mcp.M114.047233 | no |
| 21955146 | A | 8 | 1 | +0.385 | Engholm-Keller et al., J Proteome Res (2011) | 10.1021/pr200641x | no |
| 26546556 | A | 8 | 8 | −0.152 | Nguyen et al., J Proteomics (2016) | 10.1016/j.jprot.2015.10.029 | no |
| 21712546 | A | 7 | 6 | +0.097 | Kettenbach et al., Sci Signal (2011) | 10.1126/scisignal.2001497 | no |
| 24204825 | A | 6 | 6 | −0.029 | Salek et al., PLoS One (2013) | 10.1371/journal.pone.0077423 | no |
| 21406692 | A | 4 | 4 | +0.196 | Rigbolt et al., Sci Signal (2011) | 10.1126/scisignal.2001570 | no |
| 23612710 | A | 4 | 4 | −0.167 | Halim et al., Sci Signal (2013) | 10.1126/scisignal.2003664 | no |
| 24247654 | A | 4 | 2 | +0.123 | Schaab et al., Leukemia (2014) | 10.1038/leu.2013.347 | no |
| 24324209 | A | 3 | 3 | +0.438 | Beck et al., Blood (2014) | 10.1182/blood-2013-07-512384 | no |
| 23898821 | A | 2 | 2 | +0.101 | Oppermann et al., J Proteome Res (2013) | 10.1021/pr400417g | no |
| 22777824 | A | 2 | 2 | +0.036 | Weigand et al., Cancer Res (2012) | 10.1158/0008-5472.CAN-12-0136 | no |
| 22115753 | A | 2 | 2 | +0.167 | Weber et al., J Proteomics (2012) | 10.1016/j.jprot.2011.11.004 | no |
| 24117733 | A | 2 | 2 | −0.248 | Luerman et al., J Neurochem (2014) | 10.1111/jnc.12483 | no |
| 25247763 | A | 1 | 1 | +0.209 | Wu et al., Nat Commun (2014) | 10.1038/ncomms5961 | yes |
| 21857030 | A | 1 | 1 | −0.105 | Grosstessner-Hain et al., Mol Cell Proteomics (2011) | 10.1074/mcp.M111.008540 | no |
| 31959955 | B | 160 | 92 | +0.147 | Hijazi et al., Nat Biotechnol (2020) | 10.1038/s41587-019-0391-9 | no |
| 24804581 | C | 18 | 4 | −0.155 | Giansanti et al., ACS Chem Biol (2014) | 10.1021/cb500116c | no |
| 25147952 | C | 16 | 4 | +0.192 | Chylek et al., PLoS One (2014) | 10.1371/journal.pone.0104240 | no |
| 17389395 | C | 4 | 4 | −0.116 | Wolf-Yadlin et al., Proc Natl Acad Sci U S A (2007) | 10.1073/pnas.0608638104 | yes |
| 30257219 | C | 3 | 3 | +0.564 | Köksal et al., Cell Rep (2018) | 10.1016/j.celrep.2018.08.085 | no |

**Supplementary Table S4.10a. Source publications of the final perturbation cohort (361 kinase–experiment pairs).** PMID, PubMed identifier; Mean, mean ensemble top-decile minus remaining-site effect over that publication's pairs; Overlap, publication appears among the references recorded for training-positive relationships. Dataset accessions were not recovered for this analysis.

| PMID | Coll. | Pairs | Exp. | Mean | Publication | DOI | Overlap |
| --- | --- | ---: | ---: | ---: | --- | --- | --- |
| 17016520 | C | 3 | 2 | +0.078 | Wolf-Yadlin et al., Mol Syst Biol (2006) | 10.1038/msb4100094 | yes |
| 24362263 | C | 1 | 1 | +0.822 | Asmussen et al., Cancer Discov (2014) | 10.1158/2159-8290.CD-13-0235 | no |

### Supplementary Note S5. Temporal validation and subsequent kinase–substrate annotation gain

#### S5.1. Construction of temporally separated reference datasets

The January reference, retrieved on 22 January 2026, contained 27,423 parseable records and 16,358 unique kinase–substrate–site triples. The preserved September reference was retrieved from OmniPath on 28 September 2026. Accessions and one-based residue coordinates were used for exact set comparison.

Direct reconstruction from the two preserved source files reproduced 14,716 all-source and 6,434 experimental-source-supported additions on the historical 397-kinase atlas. On the released KinCROSS axes, 14,379 January triples, 14,215 all-source additions and 6,154 experimental-source-supported additions were eligible. The reconstructed event sets exactly matched the mapped archived event files.

Among January triples, 1,443 were absent from the September pull within historical atlas coverage and 1,402 within KinCROSS coverage. These database changes represent additions and revisions to the curated record. Snapshot retrieval dates provide no direct date for the underlying experiments.

**Supplementary Table S19. Temporal reference composition on released KinCROSS axes.**

| Component | Count |
| --- | ---: |
| January parseable source records | 27,423 |
| January unique source triples | 16,358 |
| January triples on KinCROSS axes | 14,379 |
| Released KinCROSS kinase–site combinations | 177,943,332 |
| Eligible January-unannotated combinations | 177,928,953 |
| September-added all-source triples | 14,215 |
| September-added experimental-source triples | 6,154 |
| January triples absent in September on KinCROSS axes | 1,402 |

#### S5.2. Evidence-source classification and experimental annotation subset

Experimental-source support was defined by exact membership in the source names PhosphoSite, HPRD, SIGNOR, phosphoELM, dbPTM, KEA, Li2012 or DEPOD. A triple qualified when the union of its contributing sources contained at least one of these eight names. The original inventory also contained 14 computational or text-mined source classes.

This definition yielded 6,434 historical-atlas additions and 6,154 additions eligible for released KinCROSS. The definition describes annotation provenance and allows experiments published before the snapshot interval. Contributing resources can share publications and relationships. Source-specific analyses therefore measure sensitivity to resource composition.

#### S5.3. Relationship between predicted compatibility and subsequent annotation gain

Released KinCROSS scores are the logit of the mean of three seed-level sigmoid scores. The 177,943,332 released combinations were filtered to exclude 14,379 January-documented triples, leaving 177,928,953 eligible combinations. Ten equal-mass score strata were calculated directly within this KinCROSS universe, with analytical allocation of boundary ties.

The highest KinCROSS score decile captured 78.586% of 14,215 all-source additions (protein-cluster 95% CI 76.537–80.418%). The top-to-bottom gain-rate ratio was 166.73 (95% CI 119.97–247.20). For 6,154 experimental-source-supported additions, capture was 79.558% (77.589–81.436%) and the rate ratio was 119.41 (75.22–217.77). All-source rates increased monotonically, while experimental-source rates contained local decreases.

The historical full atlas yielded 80.477% capture and a 251.98-fold rate ratio. On identical KinCROSS kinase–site keys, historical scores yielded 81.154% capture and released KinCROSS scores yielded 78.586%. Thus global annotation-gain enrichment persisted, with weaker concentration under KinCROSS on the shared candidate universe. Absolute event frequencies are provided in Supplementary Table S20. Protein-cluster intervals used 2,000 resamples.

**Supplementary Table S20. Released KinCROSS temporal annotation-gain deciles.**

| Decile | Eligible combinations | All-source events | All-source rate | Experimental events | Experimental rate |
|---|---|---|---|---|---|
| 0 | 17,792,895 | 67 | 3.765548e-06 | 41 | 2.304291e-06 |
| 1 | 17,792,895 | 89 | 5.001997e-06 | 29 | 1.629864e-06 |
| 2 | 17,792,895 | 100 | 5.620221e-06 | 46 | 2.585302e-06 |
| 3 | 17,792,895 | 165 | 9.273364e-06 | 80 | 4.496177e-06 |
| 4 | 17,792,895 | 189 | 1.062222e-05 | 77 | 4.327570e-06 |
| 5 | 17,792,898 | 205 | 1.152145e-05 | 116 | 6.519455e-06 |
| 6 | 17,792,895 | 312 | 1.753509e-05 | 127 | 7.137681e-06 |
| 7 | 17,792,895 | 510 | 2.866313e-05 | 168 | 9.441971e-06 |
| 8 | 17,792,895 | 1407 | 7.907651e-05 | 574 | 3.226007e-05 |
| 9 | 17,792,895 | 11171 | 6.278349e-04 | 4896 | 2.751660e-04 |
| Total | 177,928,953 | 14215 | | 6154 | |

#### S5.4. Controls for historical annotation density and study intensity

Historical annotation-frequency controls were computed exclusively from deduplicated January relationships. Each candidate kinase received its January triple count. A second score was the kinase count multiplied by one plus the January count of upstream relationships at the candidate site. Baseline ties at the top-decile boundary were allocated analytically by their included candidate mass.

On identical KinCROSS eligible combinations, kinase-frequency top-decile capture was 46.678% for all-source additions and 63.800% for experimental-source additions. The kinase-count times (site-count plus one) baseline captured 61.788% and 76.336%, respectively. After exact canonical split-overlap exclusion, experimental-source capture was 75.839% for the combined frequency baseline and 79.818% for KinCROSS. The paired difference was 3.979 percentage points (protein-cluster 95% CI 1.338–6.611).

Under this deduplicated definition the baselines captured 47.158%/64.192% (kinase frequency) and 62.009%/76.479% (count-product-plus-one baseline) of additions; the unsmoothed count product gives a different score, so the formula is stated explicitly.

Fixed-site ranking in Section S5.5 controls the site identity and provides a separate assessment of candidate-kinase prioritisation. KinCROSS within-protein and within-kinase conditional temporal estimates are not available for the released model, and earlier qualitative claims about them are not carried forward.

#### S5.5. Fixed-site ranking of subsequently annotated upstream kinases

For each later-added experimental-source relationship, we held the substrate accession and one-based site position fixed and ranked all 383 released KinCROSS kinases. Average ranks and fractional top-$k$ credit handled exact score ties. The 6,154 eligible events yielded MRR 0.13693 (protein-cluster 95% CI 0.12848–0.14593), mean percentile 0.74955 (0.73881–0.75976) and top-10 recovery 22.083% (20.628–23.588%). The random top-10 expectation is $10/383 = 2.611\%$.

Canonical training, validation and test positions were converted from zero-based to one-based coordinates before exact triple joins. Among KinCROSS events, 317 experimental-source additions overlapped any frozen split irrespective of label. Excluding them left 5,837 events, with MRR 0.13751, mean percentile 0.74934 and top-10 recovery 21.929% (20.529–23.360%). January kinase popularity achieved approximately 35.62% top-10 recovery on this same screened cohort. The KinCROSS-minus-popularity difference had a protein-cluster interval of −16.259 to −11.030 percentage points.

The manuscript’s historical overlap counts of 3,114 all-source and 377 experimental-source events were not reproduced using the verified frozen splits. The direct historical-axis join identified 3,028 and 328 overlaps, respectively. These corrections affect the overlap-excluded denominators.

**Supplementary Table S21. Released KinCROSS fixed-site ranking of experimental-source additions.**

| Measurement | Value |
| --- | ---: |
| Experimental-source events | 6,154 |
| Candidate kinases | 383 |
| MRR | 0.13693 (0.12848–0.14593) |
| Mean percentile | 0.74955 (0.73881–0.75976) |
| Top-10 recovery | 22.083% (20.628–23.588%) |
| Random top-10 expectation | 2.611% |
| Exact split overlaps | 317 |
| Overlap-excluded events | 5,837 |
| Overlap-excluded top-10 recovery | 21.929% |

##### S5.5a. Temporal ranking of an additional kinase family at an existing phosphosite

The historical 896-site additional-family analysis used the first-256 model. For released KinCROSS, matching the saved family-prediction files to the released kinase roster retained 845 Ser/Thr sites from 465 proteins, 1,174 valid added families and 258 multi-answer sites. Candidate pools contained 56–66 families. Sites were retained only when their valid answer families remained covered.

A further exact target-family–site positive-overlap screen against all frozen partitions left 732 sites from 428 proteins, 993 valid added families and 210 multi-answer sites, with 58–66 candidate families per query. This screen concerns target-family positives. The cohort can share proteins and other relationships with model development. Identical candidate-family pools were used for all comparators, with January-known families excluded and family scores obtained by maximum member-kinase score.

On the screened cohort, KinCROSS MRR was 0.32068 and multi-label AP was 0.26066. January family popularity, experimental motifs and KinoPlex [16] achieved MRR 0.43786, 0.37958 and 0.33273, respectively. Adding KinCROSS to the fixed popularity–motif–KinoPlex combination reduced MRR by 0.03066 (protein-cluster 95% CI −0.04806 to −0.01232) and AP by 0.02277 (−0.03879 to −0.00702).

The 845-site coverage-matched sensitivity also showed a negative incremental MRR difference of −0.03418 (95% CI −0.05188 to −0.01786). The historical 181-site Tyr fusion result, +0.002 (95% CI −0.043 to 0.045), remains historical because a release-matched Tyr reconstruction was unavailable.

**Supplementary Table S22. Additional-family ranking on the 732-site screened KinCROSS cohort.**

| Method | MRR (95% CI) | Percentile (95% CI) | Hit@1 | Hit@5 | AP (95% CI) |
|---|---|---|---|---|---|
| January family popularity | 0.438 (0.398–0.479) | 0.905 (0.893–0.917) | 0.299 | 0.612 | 0.374 (0.343–0.408) |
| Experimental Kinase Library motif | 0.380 (0.342–0.416) | 0.836 (0.816–0.855) | 0.245 | 0.533 | 0.339 (0.310–0.370) |
| KinoPlex | 0.333 (0.303–0.362) | 0.834 (0.815–0.851) | 0.176 | 0.481 | 0.291 (0.264–0.318) |
| Released KinCROSS | 0.321 (0.291–0.351) | 0.752 (0.728–0.776) | 0.214 | 0.417 | 0.261 (0.238–0.284) |
| Popularity + motif + KinoPlex | 0.527 (0.490–0.566) | 0.902 (0.888–0.917) | 0.389 | 0.679 | 0.490 (0.455–0.527) |
| Same combination + KinCROSS | 0.496 (0.462–0.531) | 0.885 (0.869–0.901) | 0.347 | 0.658 | 0.468 (0.433–0.501) |

##### S5.5b. Sensitivity of the decile analysis to overlap with canonical split tables

An exact triple-overlap sensitivity excluded additions occurring with any label in the frozen canonical training, validation or test tables after conversion of their zero-based positions to one-based coordinates. On released KinCROSS axes this removed 3,012 all-source and 317 experimental-source events, leaving 11,203 and 5,837.

The primary KinCROSS score boundaries and eligible denominator of 177,928,953 combinations were retained for this event-only sensitivity. All-source top-decile capture was 77.702% (protein-cluster 95% CI 75.447–79.709%), with top-to-bottom rate ratio 147.54 (105.88–220.96). Experimental-source capture was 79.818% (77.783–81.854%), with rate ratio 137.03 (88.64–252.25). Experimental-source rates contained local decreases, so strict monotonicity was unsupported.

A denominator-excluded sensitivity additionally removed 83,820 split-overlapping candidate cells and recomputed KinCROSS deciles over 177,845,133 eligible combinations. Event counts and capture values were unchanged at the displayed precision. The historical counts of 3,114/377 excluded events and 11,602/6,057 remaining events were not reproduced by the verified frozen split join.

**KinCROSS overlap-sensitivity summary.**

| Analysis | Events | Top events | Capture | Capture CI | Top/bottom ratio (CI) |
|---|---|---|---|---|---|
| All sources, primary | 14,215 | 11171 | 78.586% | 76.537–80.418% | 166.73 (119.97–247.20) |
| All sources, screened | 11,203 | 8705 | 77.702% | 75.447–79.709% | 147.54 (105.88–220.96) |
| Experimental, primary | 6,154 | 4896 | 79.558% | 77.589–81.436% | 119.41 (75.22–217.77) |
| Experimental, screened | 5,837 | 4659 | 79.818% | 77.783–81.854% | 137.03 (88.64–252.25) |

**Supplementary Table S23. KinCROSS overlap-excluded all-source decile data.**

| Decile | Eligible | Screened events | Rate | Protein-cluster 95% CI | Original events | Original rate |
|---|---|---|---|---|---|---|
| 0 | 17,792,895 | 59 | 3.315930e-06 | 2.213820e-06–4.528687e-06 | 67 | 3.765548e-06 |
| 1 | 17,792,895 | 79 | 4.439974e-06 | 2.488886e-06–7.212397e-06 | 89 | 5.001997e-06 |
| 2 | 17,792,895 | 95 | 5.339210e-06 | 3.959822e-06–6.868971e-06 | 100 | 5.620221e-06 |
| 3 | 17,792,895 | 147 | 8.261725e-06 | 6.436047e-06–1.036415e-05 | 165 | 9.273364e-06 |
| 4 | 17,792,895 | 177 | 9.947791e-06 | 7.339934e-06–1.320748e-05 | 189 | 1.062222e-05 |
| 5 | 17,792,898 | 184 | 1.034120e-05 | 8.402994e-06–1.261854e-05 | 205 | 1.152145e-05 |
| 6 | 17,792,895 | 275 | 1.545561e-05 | 1.239005e-05–1.899149e-05 | 312 | 1.753509e-05 |
| 7 | 17,792,895 | 420 | 2.360493e-05 | 1.951582e-05–2.824319e-05 | 510 | 2.866313e-05 |
| 8 | 17,792,895 | 1062 | 5.968675e-05 | 5.114322e-05–7.006260e-05 | 1407 | 7.907651e-05 |
| 9 | 17,792,895 | 8705 | 4.892402e-04 | 4.444451e-04–5.370589e-04 | 11171 | 6.278349e-04 |
| Total | 177,928,953 | 11203 | | | 14215 | |

**Supplementary Table S24. KinCROSS overlap-excluded experimental-source decile data.**

| Decile | Eligible | Screened events | Rate | Protein-cluster 95% CI | Original events | Original rate |
|---|---|---|---|---|---|---|
| 0 | 17,792,895 | 34 | 1.910875e-06 | 1.030260e-06–2.903713e-06 | 41 | 2.304291e-06 |
| 1 | 17,792,895 | 26 | 1.461257e-06 | 5.618173e-07–2.589582e-06 | 29 | 1.629864e-06 |
| 2 | 17,792,895 | 44 | 2.472897e-06 | 1.654636e-06–3.330270e-06 | 46 | 2.585302e-06 |
| 3 | 17,792,895 | 75 | 4.215166e-06 | 3.121667e-06–5.404022e-06 | 80 | 4.496177e-06 |
| 4 | 17,792,895 | 74 | 4.158963e-06 | 2.955268e-06–5.533291e-06 | 77 | 4.327570e-06 |
| 5 | 17,792,898 | 109 | 6.126040e-06 | 4.514941e-06–7.810879e-06 | 116 | 6.519455e-06 |
| 6 | 17,792,895 | 119 | 6.688063e-06 | 5.147305e-06–8.358545e-06 | 127 | 7.137681e-06 |
| 7 | 17,792,895 | 158 | 8.879949e-06 | 6.978759e-06–1.074719e-05 | 168 | 9.441971e-06 |
| 8 | 17,792,895 | 539 | 3.029299e-05 | 2.552879e-05–3.569648e-05 | 574 | 3.226007e-05 |
| 9 | 17,792,895 | 4659 | 2.618461e-04 | 2.399261e-04–2.855457e-04 | 4896 | 2.751660e-04 |
| Total | 177,928,953 | 5837 | | | 6154 | |

#### S5.6. Influence of prior kinase annotation depth

The historical percentile contrast of 0.909 versus 0.625 and top-1 trend of approximately 1.1% versus 6.7% originated from historical ranking outputs. A released-KinCROSS sensitivity formed quartiles by equal numbers of eligible target kinases, ordering equal January counts by preserved event-table order.

The four groups contained 394, 371, 737 and 4,652 experimental-source events. Median correct-kinase percentiles were 0.88482, 0.79581, 0.89267 and 0.79058. Top-1 fractions were 0.254%, 0.270%, 0.271% and 11.092%. Intermediate percentile values were non-monotonic. Quartile boundaries and tie allocation are part of the analysis definition, preventing direct substitution of historical quartile values into KinCROSS.

#### S5.7. Robustness to contributing annotation resources

All 15 sources contributing at least 200 KinCROSS-eligible additions showed a positive Spearman association between score decile and gain rate, with correlations from 0.612 to 1.000. Strictly monotonic increases occurred for only one source. Source provenance can overlap across databases.

KEA contributed 4,619 KinCROSS-eligible additions, including 3,876 source-unique triples. Those unique triples had top-decile capture 80.341%. Excluding only KEA-unique triples left 10,339 additions with capture 77.928%. Excluding every KEA-tagged triple left 9,596 additions with capture 77.991%. The historical count of 10,645 referred to removal of source-unique KEA events while retaining 768 KEA-tagged events supported elsewhere. Resource-composition robustness persists, with these exclusion rules stated explicitly.

#### S5.8. Publication-cutoff model-development benchmark

The 526-site post-cutoff benchmark belongs to a separately trained 2018-publication-cutoff branch. Its seed AUROCs were 0.73572, 0.76498 and 0.76052, giving mean 0.75374 and sample standard deviation 0.01576. The evaluation contained 526 positives and 2,630 sampled negatives across 129 kinases and 255 substrate proteins.

In this independently trained branch, 162 sampled negatives matched known positive relationships and three test-positive site relationships overlapped the training corpus; kinase and substrate identities were also substantially shared with training. These results are therefore limited, and they do not evaluate the released KinCROSS checkpoints.

#### S5.9. Scope and interpretation of temporal validation

Released KinCROSS scores retain a strong association with later database annotation, with weaker global top-decile concentration than historical scores on identical released candidate keys. Global experimental-source capture adds a modest increment over an explicit historical count-product baseline. Fixed-site top-10 recovery remains below January kinase popularity, and adding KinCROSS to the evaluated family-level comparator combination reduces performance.

The analyses concern later annotation inclusion. Literature attention, source integration, identifier revision and model-development overlap influence this outcome. Direct prospective biological discovery and uniquely acting kinase assignment require additional experimental evidence.

#### S5.10. Temporal ranking of understudied kinases and transfer-baseline controls

The historical understudied-kinase analysis used a common pool of 120 kinases with at most 25 January relationships. Coordinate-aware reconstruction identified 508 training-positive overlaps among 1,630 candidate events, replacing the earlier exclusion of 13. The corrected first-256 comparison retained 1,122 events across 102 target kinases and 428 proteins.

Historical KinCROSS mean percentile was 0.80082 (protein-cluster 95% CI 0.78426–0.81787), compared with 0.86468 for similarity-weighted motif transfer. The paired difference was $-0.06386$ (95% CI $-0.08131$ to $-0.04554$). Top-decile recovery was 43.14% for KinCROSS and 69.79% for motif transfer.

The corrected family-restricted evaluation contained 428 events across 13 families, 51 target kinases and 154 proteins. Mean percentiles were 0.52343 for KinCROSS and 0.55714 for motif transfer, with paired difference $-0.03371$ (95% CI $-0.08171$ to 0.01202). The earlier positive full-pool and within-family advantages require replacement with these corrected historical results.

Released KinCROSS covers 117 of the original 120 candidates. P42336, Q8IXL6 and Q96Q15 are absent. The saved comparator outputs contain event-level percentiles without all candidate score vectors, preventing a fair 117-candidate KinCROSS reconstruction. The historical low-support advantage also remains unverified after correction.

### Supplementary Note S6. Site-wide compatibility and cross-family kinase annotation gain

#### S6.1. Definition of site-wide predicted compatibility

For each of the 464,604 released phosphosites, site-wide compatibility was calculated from the released catalytic-domain KinCROSS ensemble as

$$C_s = \frac{1}{383} \sum_{k=1}^{383} z_{ks}, \qquad z_{ks} = \operatorname{logit}\left[ \frac{1}{3} \sum_{j \in \{42,43,44\}} \sigma(\ell_{jks}) \right].$$

Here $\ell_{jks}$ is a seed-level checkpoint logit. Averaging the released atlas logits across kinases defines $C_s$. The resulting mean agrees with the released site-mean array. Percentiles and the 90th-percentile threshold were calculated over the full released site axis.

This quantity equals the site-specific main effect of the balanced decomposition up to the grand mean. Released KinCROSS attributes 51.3273% of balanced score variance to the site component, 13.1313% to the kinase component and 35.5414% to interaction. Site-wide compatibility describes a property averaged over the released kinase panel and supplies no individual upstream-kinase assignment.

#### S6.2. Construction of the cross-family annotation-gain outcome

January and September family sets were reconstructed using one-based phosphosite positions and exact UniProt accession keys. For the primary KinCROSS analysis, upstream kinases were restricted to the 383 released accessions. Manning families were available for 381 accessions, representing 105 families. P0C264 and Q9BVS4 lacked family assignments and were excluded from family-set construction while remaining in the mean score panel.

Self-phosphorylation edges were excluded before building either family set. With $F_s^{(0)}$ the baseline family set and $F_s^{(\mathrm{new})}$ the family set of later-added relationships, the primary outcome was

$$Y_s = \mathbb{I}\left[ F_s^{(\mathrm{new})} \setminus F_s^{(0)} \neq \varnothing \right].$$

The primary cohort required $|F_s^{(0)}| = 1$. Baseline zero-family analyses concern the absence of a represented, mapped catalytic family after these exclusions. A sensitivity retained the broader historical annotation-family universe on shared released sites, allowing annotation-coverage effects to be distinguished from changes in the score landscape.

#### S6.3. Primary analysis of phosphosites with one historically annotated kinase family

The released-roster primary cohort contained 7,519 baseline single-family sites from 2,563 proteins. The full released atlas 90th-percentile site-wide score was $-0.02088538$. Scores at or above this threshold defined the high-compatibility group.

Additional-family annotations appeared at 781 of 3,952 high-compatibility sites (19.762%) and 341 of 3,567 remaining sites (9.560%). The contingency table was $[[781, 3171], [341, 3226]]$, with odds ratio 2.33005, substrate-protein bootstrap 95% CI 1.93793–2.80702 and one-sided Fisher $P = 2.38 \times 10^{-36}$.

The historical full-atlas odds ratio was 2.47710. Restricting historical sites to released site coverage gave 2.46635, and using KinCROSS site scores with the broader historical annotation-family universe gave 2.32091. The association persists with moderate attenuation. Changes in model scoring, averaged kinase panel and annotation coverage accompany these comparisons.

A sensitivity removed all newly added exact triples appearing with any label in the frozen canonical splits before constructing the outcome. The cohort remained 7,519 sites, with 685 of 3,952 high-compatibility and 310 of 3,567 remaining sites gaining another family. The odds ratio was 2.20291 (protein-cluster 95% CI 1.81511–2.67583). The corresponding eight-source odds ratio was 3.14837 (2.53630–3.97593). This exact-triple screen leaves broader protein and kinase overlap possible.

#### S6.4. Evaluation of phosphosites without historical kinase assignments

The complementary released-roster cohort contained 455,628 sites with no represented baseline catalytic family. Its outcome required later-added annotations from at least two distinct represented families.

There were 857 events among 41,403 high-compatibility sites (2.0699%) and 317 among 414,225 remaining sites (0.07653%). The contingency table was $[[857, 40546], [317, 413908]]$. The odds ratio was 27.59798 (protein-cluster 95% CI 23.16752–33.54128), with one-sided Fisher $P < 10^{-300}$. The absolute event frequency remained low. This outcome differs from acquisition of a second family at baseline single-family sites.

#### S6.5. Association with the number of curated catalytic families

A descriptive analysis used the union of baseline and later-added represented family annotations after excluding self-phosphorylation. For sites with one, two, three or at least four annotated families, mean released KinCROSS site-wide logits were 0.00988, 0.66328, 1.14403 and 1.61546, respectively. Corresponding site counts were 9,335, 2,135, 922 and 696.

The one-family versus at-least-three-family comparison gave nominal one-sided Mann–Whitney $P = 3.75 \times 10^{-179}$. This site-level descriptive test shares observations and curation with the temporal analyses. Protein-cluster uncertainty in the primary temporal analysis provides the principal replication-aware evidence.

#### S6.6. Sensitivity to kinase-substrate enrichment and autophosphorylation

According to the kinase accession registry, 48 of the 50 highest-scoring released KinCROSS sites lie on kinase proteins (an earlier count of 46 of 50 could not be reproduced from the same inputs).

Excluding kinase proteins from substrates left 6,710 baseline single-family sites from 2,324 proteins. Using the unchanged full-atlas threshold, 646 of 3,530 high-compatibility sites and 292 of 3,180 remaining sites gained another family (18.300% versus 9.182%). The odds ratio was 2.21540 (protein-cluster 95% CI 1.79875–2.72471), with one-sided Fisher $P = 9.19 \times 10^{-28}$. The association therefore extends to non-kinase substrates. The historical value of 2.36 used a threshold recomputed after excluding kinase substrates and represents a different sensitivity definition.

#### S6.7. Restriction to experimentally supported annotation gain

The historical S6 source filter used substring matches to PhosphoSite, phosphoELM, HPRD, dbPTM, Li2012 and MIMP. It included computational MIMP annotations and differed from the eight-source definition in S5. The historical 3,542-edge analysis reproduced odds ratio 1.56853 and nominal Fisher $P = 0.00398$, but its protein-cluster 95% interval was 0.84265–4.13883.

For a consistent experimental-source sensitivity, newly added relationships were required to include at least one exact source name from PhosphoSite, HPRD, SIGNOR, phosphoELM, dbPTM, KEA, Li2012 or DEPOD. On the 7,519-site KinCROSS primary cohort, 485 of 3,952 high-compatibility sites and 151 of 3,567 remaining sites gained another family (12.272% versus 4.233%). The odds ratio was 3.16467 (protein-cluster 95% CI 2.54879–3.99489), with one-sided Fisher $P = 7.69 \times 10^{-38}$.

The changed source definition is an explicit sensitivity. Experimental-source curation indicates the origin of an annotation and supplies no date for the underlying experiment.

**Supplementary Table S25. Released KinCROSS cross-family annotation-gain analyses.**

| Cohort | Events/high sites | Events/remaining sites | OR (protein-cluster CI) | Fisher P |
| --- | --- | --- | --- | --- |
| Baseline single-family | 781/3,952 | 341/3,567 | 2.330 (1.938–2.807) | $2.38 \times 10^{-36}$ |
| Non-kinase substrates | 646/3,530 | 292/3,180 | 2.215 (1.799–2.725) | $9.19 \times 10^{-28}$ |
| Eight-source-supported additions | 485/3,952 | 151/3,567 | 3.165 (2.549–3.995) | $7.69 \times 10^{-38}$ |
| Baseline zero-family, gain $\geq 2$ | 857/41,403 | 317/414,225 | 27.598 (23.168–33.541) | $< 10^{-300}$ |

#### S6.8. Adjustment for historical annotation characteristics

An unpenalised logistic regression was fitted within the 7,519-site KinCROSS baseline single-family cohort, with additional-family gain as the binary response. Predictors were site-wide score, the three log-transformed protein covariates defined below and kinase-substrate status.

The three log covariates used $\log(1 + x)$ of the protein's number of atlas sites, number of sites carrying any baseline mapped family annotation and number of distinct baseline families across all sites on that protein, respectively. The kinase-substrate indicator identified membership in the preserved kinase registry. All five predictors, including the indicator, were standardised using fixed cohort means and standard deviations before fitting and bootstrap resampling. Site-wide score was standardised directly. Protein-wide family breadth varies even though each eligible site has exactly one baseline family.

The standardised score coefficient was 0.55589, corresponding to OR 1.74348 per SD (95% CI 1.59907–1.92398). The interval used 500 substrate-protein bootstrap replicates. The historical fit reproduced coefficient 0.59963 and OR 1.82144 (1.63335–2.07858). Adjustment retains an association while leaving residual literature-coverage and site-level confounding possible.

#### S6.9. Within-protein comparison of gaining and non-gaining phosphosites

The released-roster within-protein analysis retained 482 proteins with both gaining and non-gaining baseline single-family sites. Each protein contributed one comparison between its mean site-wide score among gaining and non-gaining sites.

Gaining sites had the higher mean for 345 of 482 proteins (71.5768%), with one-sided binomial $P = 4.74 \times 10^{-22}$. The historical comparison reproduced 358 of 511 proteins (70.0587%). Protein-level pairing controls protein identity, while differences in site accessibility, experimental coverage and annotation depth remain potential confounders.

#### S6.10. Independent evaluation using kinase-inhibitor phosphoproteomics

The preserved inhibitor analysis covered 44 compounds shared between kinase-activity measurements and MCF7/HL60 phosphoproteomic workbooks. The residual kinase-activity threshold was below 0.3. Benjamini–Hochberg [17] correction was applied within each site–cell-line row across available matched compounds. Response eligibility used adjusted significance without a response-direction requirement. Breadth counted the union of inhibited assay labels across significant compounds, including combined isoform labels, and retained the maximum breadth across cell lines.

The means of 10.8686 versus 8.6391 ($P = 0.002709$) compare previously selected sites with at least one curated kinase annotation against sites without such annotations, not high against low model compatibility. A direct correlation between score and breadth was not significant ($\rho = 0.03733$, nominal $P = 0.06890$).

A new released-KinCROSS sensitivity reconstructed breadth from the full workbooks and used exact gene, one-based position and residue mapping. Ambiguous released gene–position mappings were excluded. Restricting to singly assigned source rows yielded 8,323 sites from 1,783 proteins, including 4,359 high-compatibility and 3,964 remaining sites. Mean breadths were 9.28997 and 5.19021, with difference 4.09976 (protein-cluster 95% CI 3.40718–4.82347). This retrospective, coverage-restricted sensitivity supports an indirect perturbational association. Phosphoproteomic responses can arise through downstream signalling, and assay-label breadth requires cautious biological interpretation.

**Supplementary Table S26. Released KinCROSS inhibitor-response breadth sensitivity.**

| Measurement | Value |
| --- | ---: |
| Compounds | 44 |
| Cell lines | MCF7 and HL60 |
| Residual activity threshold | $< 0.3$ |
| Singly assigned matched sites | 8,323 |
| Proteins | 1,783 |
| High / remaining sites | 4,359 / 3,964 |
| Mean breadth, high / remaining | 9.28997 / 5.19021 |
| Difference (protein-cluster CI) | 4.09976 (3.40718–4.82347) |
| Original annotation-group contrast | 10.8686 / 8.6391 |
| Original direct score correlation | $\rho = 0.03733$, nominal $P = 0.06890$ |

#### S6.11. Distinguishing cross-family annotation gain from direct kinase convergence

Released KinCROSS supports an association between high site-wide compatibility and later acquisition of catalytic-family annotations. The association persists after restriction to the released kinase roster, historical annotation-characteristic adjustment, kinase-substrate exclusion, a common eight-source evidence filter and within-protein comparison. Its primary odds ratio is moderately attenuated relative to the historical full atlas.

The experimental-source filter used in the original analysis included MIMP; under that filter the protein-cluster interval includes the null. The harmonised eight-source analysis supports a positive association. The inhibitor group comparison is labelled accordingly, and a KinCROSS sensitivity analysis supports an indirect inhibitor-associated breadth.

These analyses concern annotation gain and context-dependent phosphorylation responses. Direct phosphorylation of a residue by multiple catalytic families requires biochemical or appropriately controlled cellular evidence. Shared snapshots, overlapping sources and repeated use of the same phosphosites provide related forms of support with common ascertainment limitations.

#### S6.12. KinCROSS detection breadth across 31 cell lines

The strict released-KinCROSS reanalysis used control-condition measurements from 31 cell lines in the Koenig dataset [18]. PC3, SCC25 and DLD1 pervanadate samples were excluded. Singly phosphorylated peptides with localisation probability at least 0.99 were mapped by exact site-centred 15-mer matches. Positive intensity in at least three of four control replicates defined detection in a cell line. Frozen model training/validation site identities and baseline-annotated sites were excluded before matching. The strict eligible cohort contained 26,215 sites, including 10,133 high-compatibility sites.

Non-high controls were matched within substrate protein and residue type using nine standardised covariates: pLDDT, relative solvent accessibility, local packing density, historical measurement coverage, intensity, peptide length, hydropathy, basic-residue count and other serine/threonine/tyrosine content. Nearest matching used a 0.5-standard-deviation caliper; controls could be reused. The primary analysis retained 165 pairs from 137 proteins, with mean detection counts of 13.1939 and 8.6788. The mean paired difference divided by the eligible-cohort standard deviation was 0.44023 (protein-bootstrap 95% CI 0.27879–0.60249). This standardisation is not pooled within-group Cohen's $d$. A same-tryptic-peptide sensitivity retained 111 pairs from 108 proteins (means 12.9279 and 8.1261; standardised difference 0.46818, 95% CI 0.29160–0.63551).

**Matching diagnostics.** The strict analysis was re-executed from its archived script (identical script hash, identical 165-pair output after decompression), reproducing the reported detection counts (13.1939 versus 8.6788) and standardised difference (0.44023). The 165 pairs contained 165 distinct high-compatibility sites on 137 proteins and 152 distinct controls; 142 controls were used once, 7 twice and 3 three times (Kish effective number of controls 138.2). Pairs were matched within protein and residue type, so repeated controls share a protein; the protein-cluster bootstrap (5,000 draws) therefore accounts for both control reuse and protein dependence (interval 0.278 to 0.597 in this re-execution; 0.279 to 0.602 in the original run). The mean number of pairs per protein was 1.20 (maximum 6); with an estimated intraclass correlation of 0.12 the design effect was 1.02, corresponding to about 161 effective pairs. Of the 8,235 high-compatibility sites on 1,807 proteins that had at least one candidate control of the same residue type on the same protein, 165 (2.0%) were matched, so the result applies to matched sites. Standardised mean differences (differences divided by the standard deviation in the eligible cohort) before and after matching are in Supplementary Table S6.12a; all absolute values after matching were below 0.09, the largest being the historical observation count. Before matching, high-compatibility sites had lower pLDDT and packing density and more historical observations and higher intensity than candidate controls.

**Supplementary Table S6.12a. Covariate balance for the strict 165-pair matching.** Standardised mean differences (high minus control) in the eligible cohort (cohort-wide, all high versus all non-high sites with complete covariates), in the matchable pool (proteins and residue types with both a high-compatibility site and a candidate control), and after matching.

| Covariate | Cohort-wide | Matchable pool | After matching |
| --- | ---: | ---: | ---: |
| AlphaFold pLDDT | −0.665 | −0.504 | −0.024 |
| Relative solvent accessibility | +0.103 | +0.245 | −0.021 |
| Packing density within 10 Å | −0.561 | −0.394 | −0.004 |
| Log historical observation count | +0.728 | +0.799 | +0.082 |
| Median control intensity | +0.725 | +0.688 | +0.034 |
| Tryptic peptide length | +0.072 | +0.100 | −0.009 |
| Mean hydropathy | −0.239 | −0.223 | −0.008 |
| K/R/H count | +0.056 | +0.075 | +0.000 |
| Other S/T/Y residues | +0.149 | +0.181 | +0.002 |

A matching-strategy addendum was dated 9 November 2026 and documented a minimum of 100 pairs; the strict analysis additionally applied the later training/validation exclusion. This chronology does not establish prospective specification of every analysis in the manuscript. The pair-level values plotted in main Fig. 4d are provided in Source Data. Detection breadth reflects measurement and cellular context and does not establish phosphorylation by multiple kinase families.

#### S6.13. Sensitivity of annotation gain to model seed and kinase panel

The primary annotation-gain analysis (Note S6.3) was repeated after recomputing site-wide compatibility $C_s$ in three further ways from the released full-proteome score matrix: (i) as the mean over the 283 kinases whose catalytic-domain boundaries were available in the development records, excluding the 100 kinases with boundaries added for inference; and (ii) separately for each of the three model seeds (42, 43 and 44), as the mean seed-level logit over all 383 kinases. For every version the high-compatibility threshold was the 90th percentile of $C_s$ over the 464,604 atlas sites, and the cohort was the 7,519 single-family baseline sites (1,122 gains). Odds ratios compare gain at high-$C_s$ sites with all remaining sites; 95% confidence intervals use 1,000 protein-level bootstrap resamples (seed 20261214), and $P$ values are one-sided Fisher exact tests.

The ensemble reconstruction from the matrix reproduced the primary analysis closely (778 of 3,950 high-$C_s$ sites gained a family, OR 2.30, versus 781 of 3,952 and OR 2.33 in the primary analysis). The difference arises because 395 atlas sites are not covered by the full-proteome matrix. The reconstructed ensemble site means agree with the released atlas to within $5 \times 10^{-6}$ logit.

| Version | High-$C_s$ sites | Gain, high (%) | Gain, rest (%) | OR (95% CI) | $P$ |
| --- | ---: | ---: | ---: | ---: | ---: |
| Ensemble, 383 kinases | 3,950 | 19.70 | 9.64 | 2.30 (1.94–2.73) | $2.3 \times 10^{-35}$ |
| 283-kinase panel | 3,959 | 19.68 | 9.63 | 2.30 (1.94–2.76) | $2.9 \times 10^{-35}$ |
| Seed 42 | 3,792 | 19.83 | 9.93 | 2.24 (1.89–2.65) | $3.9 \times 10^{-34}$ |
| Seed 43 | 3,632 | 20.29 | 9.90 | 2.32 (1.96–2.82) | $4.4 \times 10^{-37}$ |
| Seed 44 | 3,888 | 18.80 | 10.77 | 1.92 (1.63–2.26) | $5.0 \times 10^{-23}$ |

The association was unchanged when the 100 added-boundary kinases were removed and was present, with a weaker point estimate for seed 44, in each seed alone. The membership of the top decile was less stable than the association: 87%, 80% and 76% of the top-decile sites of seeds 42, 43 and 44, respectively, were also in the ensemble top decile, compared with 98.5% for the 283-kinase panel. Individual high-compatibility site lists are therefore seed-dependent, and the ensemble should be used for site prioritisation.

### Supplementary Note S7. Generalisation across kinase families and organisms and comparison with experimental specificity

#### S7.1. Construction of family-label-partitioned cross-validation

The annotation pool contained 111 recorded catalytic-family labels. Fifty recorded families with at least 50 positive annotations contributed 25,228 positive annotations before embedding exclusions; the remaining 61 families were retained in training. A two-pass allocation balanced tyrosine-directed and serine/threonine-directed families separately by descending positive count. Fold $f$ was used for testing and the subsequent fold for validation. Training, validation and test partitions were disjoint by their recorded kinase-family labels in each iteration. This did not ensure fully harmonised biological-family exclusion: mouse FRK (Q922K9), labelled SFK-Src, remained in training while human FRK (P42685), labelled Src, entered fold 0 testing and fold 4 validation. The former contributed 12 training rows, including two positives; the latter contributed 54 held-out rows. Therefore the design is described as family-label-partitioned, with this biological-family exception. After missing-embedding exclusions, the five test folds contained 25,207 positives in 147,918 rows (Table S27). Substrate proteins were not required to be disjoint. These independently trained catalytic-domain cross-validation models are distinct from the frozen released KinCROSS ensemble.

**Supplementary Table S27. Composition of independently trained catalytic-domain family-label-partitioned test folds.**

| Fold | Families | Positive rows | Tyr-positive rows | All test rows |
|---|---|---|---|---|
| 0 | 11 | 5,572 | 2,108 | 32,467 |
| 1 | 11 | 4,266 | 424 | 25,055 |
| 2 | 10 | 4,711 | 454 | 27,652 |
| 3 | 9 | 5,187 | 335 | 30,472 |
| 4 | 9 | 5,471 | 297 | 32,272 |
| Total | 50 | 25,207 | 3,618 | 147,918 |

##### S7.2. Independent training and limitations of leakage prevention

Five folds were each trained independently with seeds 42, 43 and 44, without checkpoint warm-starting. The models used two self-attention and three cross-attention layers, 256-dimensional projections, eight attention heads, dropout 0.15, a 101-position substrate window and 5,133,057 trainable parameters. Kinase inputs used catalytic-domain boundaries, with first-256 fallback where boundaries were unavailable and a maximum length of 604 tokens. Twelve of the 503 distinct test kinases lacked the original domain boundaries; only 226 test kinases belonged to the released 383-kinase roster. Unlike the released KinCROSS implementation, the cross-validation implementation did not mask padded kinase positions in self-attention; mean pooling and cross-attention used kinase masks. Therefore these experiments do not constitute evaluation of the frozen KinCROSS checkpoints or an identical input/masking pipeline.

The training recipe used AdamW, learning rate $3 \times 10^{-4}$, weight decay $10^{-4}$, three warm-up epochs, cosine decay to $10^{-6}$, a maximum of 60 epochs, validation-AUROC checkpoint selection and patience 12. The positive BCE weight was capped at 5; the supervised contrastive term used weight 0.3 and temperature 0.07. Negative-type annotations were absent from the cross-validation split files, so their effective negative weight was 1 during warm-up and 0.5 thereafter.

The corrected preconstructed negative pool contained 127,200 distinct negative triples, with no duplicate triples or overlap with known positive substrate sites. This global protection used annotation information across the dataset before family splitting; it is an annotation-informed candidate-sampling procedure, rather than a fully independent held-out annotation universe. An additional 126 records, including 21 positives, lacked substrate accessions in the embedding cache and were excluded before partition evaluation. This exclusion is separate from the out-of-window sensitivity in S7.3. Fifteen independently initialised checkpoints and their saved predictions were verified. Literal-label disjointness, including the FRK alias exception in S7.1, does not establish strict biological-family, protein-disjoint or prospective independence.

##### S7.3. Family-resolved compatibility prediction

The independently trained catalytic-domain models achieved mean AUROC 0.88312 and mean AUPRC 0.68448 across the 15 fold–seed evaluations. The sample standard deviation across the five seed-mean fold AUROCs was 0.02790; the mean within-fold seed standard deviation was 0.00684.

Pooling all test rows after averaging the three sigmoid scores within each fold gave ensemble AUROC 0.89122 and AUPRC 0.69680. This pooled ensemble statistic is distinct from the mean of fold–seed AUROCs.

Averaging three seed-specific AUROCs within each family gave median family AUROC 0.87974 (IQR 0.83061–0.94383); 49/50 families exceeded 0.70 and 41/50 exceeded 0.80. The former 0.824 median, 0.758–0.874 IQR and 44/50 count came from an earlier first-256 cross-validation experiment with a different negative pool and coordinate preprocessing. Its 0.82376 mean fold–seed AUROC was previously mislabelled as a pooled AUROC.

Excluding 239 of 147,918 test observations, including 43 positives, whose centres lay outside cached substrate embeddings changed mean fold–seed AUROC from 0.88312 to 0.88347, mean AUPRC from 0.68448 to 0.68519 and median family AUROC from 0.87974 to 0.87983. The 49/50 count remained unchanged. These 239 rows include, but are not equivalent to, the 212 entirely zero-window rows (37 positives).

Family-level seed-mean AUROCs included PDGFR 0.986, Met 0.986, Trk 0.972, InsR 0.975, Syk 0.961, EGFR 0.966, Fer 0.956, Jak 0.707 and LRRK 0.624. MAPK achieved 0.947 in this independent cross-validation experiment; it must not be equated with a separately trained canonical MAPK benchmark.

**Supplementary Table S28. Independent catalytic-domain family-label-partitioned compatibility evaluation.**

| Measurement | Result |
|---|---|
| Eligible families | 50 |
| Positive annotations before embedding exclusions | 25,228 |
| Positive test rows | 25,207 |
| All test rows | 147,918 |
| Folds / seeds / family–seed evaluations | 5 / 3 / 150 |
| Mean of 15 fold–seed AUROCs | 0.88312 |
| Mean of 15 fold–seed AUPRCs | 0.68448 |
| SD across five seed-mean fold AUROCs | 0.02790 |
| Mean within-fold seed SD | 0.00684 |
| Pooled fold-specific mean-probability ensemble AUROC | 0.89122 |
| Pooled ensemble AUPRC | 0.69680 |
| Median of 50 seed-mean family AUROCs | 0.87974 |
| Family AUROC IQR | 0.83061–0.94383 |
| Families with AUROC $> 0.70$ | 49/50 |
| Families with AUROC $> 0.80$ | 41/50 |

#### S7.3a. Candidate-pool dependence and historical informative fixed-site ranking

The original first-256 prediction files yielded 5,148 ranking queries, of which 1,629 contained at least two candidate families and 1,046 contained at least one non-positive candidate family. The other 3,519 queries had only one candidate family. These counts and the numerical results in Table S29 are historical results and do not describe the catalytic-domain cross-validation in Table S28.

Within each query, a family's score was the maximum score of its candidate kinases. Positive families were those containing a positive candidate. MRR used the best positive family's average-tie rank, and Hits@1 required rank at most 1. Candidate-set-matched random expectations accounted for both the number of candidate families and the number of positive families. Confidence intervals used 2,000 substrate-protein bootstrap replicates after averaging seed-specific query metrics. The score-shuffle control exchanged score vectors only within identical candidate-family sets and phosphoacceptor strata, with 1,000 protein bootstrap replicates per seed. Fold 4 historical site-specific MRR gains were 0.108, 0.092 and 0.137, with 95% intervals 0.082–0.132, 0.068–0.116 and 0.113–0.158, respectively.

The corrected catalytic-domain test rows instead yielded 4,060 ranking queries: 3,391 single-family queries and 669 multi-family queries. None was informative under the requirement of a non-positive candidate family, because globally protected negative sampling removed all negatives at known positive sites. Consequently these saved test predictions cannot establish informative fixed-site family ranking for the corrected cross-validation models. A perfect family Hits@1 on that candidate pool is automatic and is not attribution evidence.

**Supplementary Table S29. Fixed-site family ranking with the first-256 kinase input; this is not the catalytic-domain candidate pool.**

| Fold | Positive test sites | Ranking queries ($\geq 2$ candidate kinases) | With $\geq 2$ candidate families | Informative queries ($\geq 2$ families, $\geq 1$ non-positive) |
| --- | ---: | ---: | ---: | ---: |
| 0 | 4,564 | 1,049 | 389 | 279 |
| 1 | 3,552 | 719 | 284 | 132 |
| 2 | 3,637 | 903 | 282 | 183 |
| 3 | 3,956 | 1,059 | 319 | 196 |
| 4 | 3,709 | 1,418 | 355 | 256 |
| All folds | 19,418 | 5,148 | 1,629 | 1,046 |

**Supplementary Table S29 (continued). Fixed-site family-ranking performance.**

| Fold | Original family Hits@1 (all queries, 3-seed mean) | Informative-query Hits@1 vs matched random | Informative-query MRR vs matched random | MRR gain over matched random (protein-cluster 95% CI) | Site-specific MRR gain, score-shuffle control (3 seeds) |
| :--- | ---: | ---: | ---: | ---: | ---: |
| 0 | 0.901 | 0.630 vs 0.486 | 0.809 vs 0.733 | +0.075 (+0.050 to +0.098) | +0.003 to +0.016 |
| 1 | 0.928 | 0.606 vs 0.508 | 0.800 vs 0.749 | +0.051 (+0.025 to +0.080) | −0.013 to +0.007 |
| 2 | 0.898 | 0.495 vs 0.500 | 0.743 vs 0.745 | −0.003 (−0.036 to +0.030) | −0.001 to +0.021 |
| 3 | 0.926 | 0.602 vs 0.498 | 0.796 vs 0.744 | +0.053 (+0.024 to +0.083) | −0.006 to +0.021 |
| 4 | 0.961 | 0.783 vs 0.493 | 0.888 vs 0.741 | +0.147 (+0.123 to +0.168) | +0.092 to +0.137 |
| All folds | 0.926 | 0.635 vs 0.495 | 0.813 vs 0.741 | — | — |

#### S7.4. Selected-family holdouts within larger kinase divisions

These experiments withheld the eligible CMGC or TK families, rather than every family within the corresponding Manning group. CMGC training retained CDKL and RCK (two positive rows); TK training retained ALK, Ack, Axl, Csk, DDR, Musk, Ret, SFK-Src, TK-Unique, Tie and VEGFR (190 positive rows). They therefore do not demonstrate transfer to a completely unseen kinase group.

The historical first-256 experiments reproduced mean three-seed AUROCs 0.806 for CMGC and 0.630 for TK. Independent catalytic-domain experiments yielded 0.854 and 0.703 on revised negative pools. These models are distinct from frozen KinCROSS, and changes between experiments combine model/preprocessing changes with negative-cohort changes. Table S30 reports seed means and sample standard deviations, rather than ensemble AUROCs.

**Supplementary Table S30. Selected-family group stress tests; complete groups were not excluded.**

| Model | Group | Families | Rows | Positives | Mean AUROC | Seed SD |
| :--- | :--- | :--- | :--- | :--- | :--- | :--- |
| Historical first-256 | CMGC | 7 | 53,857 | 8,979 | 0.8059 | 0.0044 |
| Historical first-256 | TK | 13 | 21,078 | 3,513 | 0.6300 | 0.1124 |
| Independent domain | CMGC | 7 | 52,794 | 8,979 | 0.8536 | 0.0100 |
| Independent domain | TK | 13 | 20,704 | 3,513 | 0.7032 | 0.0597 |

#### S7.5. Contribution of Manning-group contrastive supervision

A matched ablation compared models with and without group-supervised contrastive loss on folds 0, 2 and 4 using seed 42. Within each model lineage, prediction keys, labels, architecture and remaining training recipe were matched. The historical first-256 mean AUROC changed from 0.79680 to 0.82877. For independent catalytic-domain models it changed from 0.87795 to 0.88409: fold-specific changes were +0.01471, +0.00865 and −0.00496. These limited three-fold, single-seed comparisons do not establish a consistent benefit from removing contrastive supervision across seeds or for frozen

KinCROSS. They show that binary compatibility performance in the evaluated branches did not depend exclusively on this training term.

#### S7.6. Independent historical cross-organism evaluation

This analysis used three independently trained July 2026 first-256 checkpoints, rather than KinCROSS. Curated positive pairs used for training and validation were human–human pairs. However, negative-kinase sampling used a multi-organism kinase pool: resolving kinase accessions identified 83,544 training rows and 9,430 validation rows containing a non-human kinase, involving 357 non-human kinase identities. Therefore the full model-input training partition was not human-only.

The test partition contained 156,255 rows and 9,769 genuinely annotated positive pairs. The reported AUROC evaluated the site-head label, which was positive for 107,446 rows, including 97,677 kinase-decoy rows; it was not a binary evaluation with only 9,769 positives. Seed AUROCs were 0.79254, 0.78175 and 0.69858 (mean 0.75762, sample SD 0.05142). Averaging raw seed logits gave AUROC 0.77339 and AUPRC 0.84967. Restricting to annotated pairs versus alternative substrate sites, with 58,578 rows and 9,769 positives, gave AUROC 0.70572 and AUPRC 0.33148.

Mouse and rat substrate rows comprised 81.18% of the test data. A substrate-homology exclusion using sequence identity 30% and coverage 80% retained 20,032 rows and gave ensemble site-head AUROC 0.76372 (protein-bootstrap 95% CI 0.74249–0.78571). There were 302 exact substrate identities and 789 kinase identities shared between training and the original test rows. The construction also produced 4,654 human–human test decoys. These results characterise a historical annotation/sampling transfer experiment, with substantial organism and molecular overlap; they do not establish untouched non-human generalisation of the released KinCROSS ensemble.

A separate evaluation used a human-only model trained on 13 November 2026 with the KinCROSS catalytic-domain architecture, rather than the released ensemble. Training comprised 109,742 human–human records (18,297 positives and 91,445 negatives) and validation comprised 12,197 human–human records. Negatives were alternative candidate residues on the same human substrate paired with the same kinase. Three independently trained checkpoints (seeds 42, 43 and 44; selected epochs 8, 6 and 16, respectively) were selected on human validation performance without warm starts. Predictions were averaged on the sigmoid-score scale. The evaluation subset comprised 58,578 records, including 9,769 annotated positive pairs, and excluded the additional wrong-kinase decoys present in the earlier 156,255-record test set. Of these, 56,328 records were scored, yielding AUROC 0.934 (95% CI 0.930–0.939). The remaining 2,250 records (375 positives and 1,875 negatives) lacked a cached embedding for the kinase (1,416), substrate (1,296), or both (462; included in both counts). The 95% interval for AUROC 0.934 used 2,000 substrate-protein bootstrap resamples (seed 20261114). Restricting evaluation to substrates with less than 50% sequence identity to human training proteins retained 7,908 scored records, including 1,318 positives, and yielded AUROC 0.911 (95% CI 0.899–0.922). The interval for this restricted subset is from the archived analysis; its generating script and bootstrap seed were not recovered.

The cross-organism cohort was predominantly mammalian, and 93.8% of positive test pairs involved kinases sharing at least 90% sequence identity with a training kinase. These results support transfer of candidate-site discrimination across organisms in the presence of substantial kinase homology, rather than reliable identification of the upstream kinase or generalisation across distant organisms. This independently trained checkpoint is distinct from the released KinCROSS ensemble, whose development data include non-human proteins.

In a separate fixed-site test with the human-only retrain, 2,000 of 4,539 eligible positive queries were sampled and the 397 human atlas-panel candidate kinases were ranked. The mean recorded-kinase percentile was 0.874, compared with 0.903 for ranking by kinase training frequency (chance, 0.5). Thus, the transfer result for site discrimination did not establish improved kinase attribution.

#### S7.7. Construction of the independently measured kinase-specificity reference

The experimental reference contained 396 profiles (303 serine/threonine and 93 tyrosine profiles). Their native position counts were nine and ten, respectively. The analysis aligned them to 15 positions ($-7$ to $+7$) and 20 amino acids, filling absent positions with zeros; the resulting 300-dimensional vectors were not measurements at all 15 positions. No position-wise z-normalisation was applied by the reference builder.

The historical 397-kinase atlas intersected with 257 experimentally profiled kinases. Released KinCROSS instead intersected with 250 of those kinases. For KinCROSS, interaction residuals were recomputed over the full released matrix of 383 kinases and 464,604 candidate phosphorylation sites, using the released score scale $\mathrm{logit}(\mathrm{mean}_{\mathrm{seeds}}\,\sigma(z))$. The balanced residual was $\gamma_{ks} = z_{ks} - \bar{z}_{k\cdot} - \bar{z}_{\cdot s} + \bar{z}_{\cdot\cdot}$. Computational distance was one minus Pearson correlation of kinase interaction profiles; experimental distance was cosine distance between flattened reference vectors. The experimental reference was not used to fit the frozen KinCROSS compatibility checkpoints. Historical sensitivity analyses used both the original axes and the same kinase/site axes as KinCROSS.

#### S7.8. Agreement between computational and experimental specificity organisation

For each kinase, five nearest neighbours were selected in each distance matrix. Concordance was the fraction of kinases for which the modal Manning group or family label of those neighbours agreed between matrices; it was not the fraction of identical neighbour identities. Ties used the original alphabetical label rule. Null values used 200 joint label permutations.

On the 250-kinase KinCROSS intersection, group concordance was 83.6% (null mean 38.0%) and family concordance 53.2% (null 29.4%). Within each of 29 families with at least three members, Spearman correlation was calculated between unique pairwise distances; these family correlations were then averaged with equal weight. The resulting mean was 0.424 (2,000-replicate family-bootstrap 95% CI 0.268–0.566). The between-family correlation was 0.524.

The original historical 257-kinase analysis reproduced group/family concordances 69.6%/42.4%, null means 33.9%/24.3%, mean within-family correlation 0.438 (95% CI 0.267–0.598) and between-family correlation 0.432. On the same released axes and 250 matched kinases, the historical mean within-family correlation was 0.463, versus 0.424 for KinCROSS; the paired family-bootstrap interval for the change was $-0.219$ to $+0.135$. Thus positive within-family biochemical correspondence survived KinCROSS, without establishing improvement in its magnitude. Eleven eligible families had only three members; restricting to the 18 families with at least four members gave KinCROSS mean correlation 0.405 (95% CI 0.222–0.560). These associations do not establish exact upstream-kinase attribution.

**Supplementary Table S31. Released KinCROSS correspondence with independent ex-**

**perimental specificity profiles.**

| Measurement | Result |
|---|---|
| Experimental profiles / matched KinCROSS kinases | 396 / 250 |
| Aligned dimensions (native ST / Tyr positions) | $15 \times 20$ (9 / 10) |
| Group modal-label concordance / null | 83.6% / 38.0% |
| Family modal-label concordance / null | 53.2% / 29.4% |
| Families with at least three members | 29 |
| Mean within-family Spearman correlation | 0.424 |
| Family-bootstrap 95% CI | 0.268–0.566 |
| Between-family Spearman correlation | 0.524 |

The expanded biochemical display in Supplementary Fig. S7c,d uses the same 29 eligible families and 664 accession-matched kinase pairs for KinCROSS, experimental profiles and the saved catalytic-domain sequence-distance reference. Experimental distances in the two source exports match exactly. KinCROSS and sequence mean family correlations are 0.4239 and 0.4974. Using 2,000 shared family-bootstrap resamples (seed 20261121), the paired difference is $-0.07345$ (95% CI $-0.26607$ to $+0.13616$); the display therefore establishes no advantage over sequence identity. Eleven families have only three kinases, and dyads share enzymes, so no independent-dyad tests or per-family confidence intervals are reported. Interval endpoints vary slightly with the bootstrap draws; family point estimates do not.

#### S7.9. Matched comparison with experimental specificity scores

The historical first-256 mean-logit ensemble was compared with Kinase Library scores on 16,858 identical rows, including 3,221 positives. Historical KinCROSS achieved AUROC/AUPRC 0.8913/0.6919 and Kinase Library 0.9249/0.7848. Proline-at-+1 rows contained 2,902 positives among 3,868 observations; the remaining 12,990 rows contained 319 positives. This large prevalence difference makes pooled discrimination sensitive to motif composition.

Historical leave-one-kinase-accession-out logistic fusion used two standardised score features, L2 regularisation and $C \in \{0.01, 0.1, 1, 10, 100\}$ selected by four-fold kinase-grouped inner validation. Each outer kinase's rows and labels were excluded from its fit, and outer standardisation used outer training rows only. However, inner scaling was fitted once on all outer training rows, rather than separately inside each inner fold. Nineteen accessions mapped to only nine experimental profiles, so orthologous accessions could share a profile across folds; substrate proteins could also recur. This is not experimental-profile-disjoint or protein-disjoint validation.

The saved historical fusion achieved AUROC 0.94901 and AUPRC 0.83433. Against Kinase Library, paired gains were 0.02406 (protein-bootstrap 95% CI 0.01836–0.03054) and 0.04952 (0.03819–0.06106), using 2,000 canonical-substrate-protein bootstrap replicates. This is historical binary site-classification evidence, not an KinCROSS fusion result or exact-kinase attribution result.

Restricting to nine released KinCROSS kinases gave 13,908 common rows and 2,664 positives.

Historical KinCROSS, KinCROSS and Kinase Library achieved AUROC/AUPRC 0.8933/0.7047, 0.9206/0.7607 and 0.9251/0.7784, respectively. KinCROSS minus Kinase Library AUROC was $-0.00454$ (95% CI $-0.01553$ to $+0.00629$). Within proline and non-proline strata KinCROSS achieved AUROCs 0.7226 and 0.7813, versus 0.6386 and 0.5392 for Kinase Library. These conditional and pooled comparisons answer different questions. No new fusion was fitted for KinCROSS.

**Supplementary Table S32. Historical matched motif-stratified classification. Each cell gives AUROC (95% CI) / AUPRC (95% CI), canonical-protein bootstrap, 2,000 replicates.**

| Stratum | Rows | Positives | Historical KinCROSS | Kinase Library | Proline-only rule |
| --- | --- | --- | --- | --- | --- |
| All | 16,858 | 3,221 | 0.8913 (0.8791–0.9034) / 0.6919 (0.6647–0.7197) | 0.9249 (0.9138–0.9343) / 0.7848 (0.7618–0.8069) | 0.9151 (0.9047–0.9241) / 0.6949 (0.6741–0.7154) |
| Proline +1 | 3,868 | 2,902 | 0.7213 (0.6939–0.7483) / 0.8824 (0.8669–0.8971) | 0.6563 (0.6328–0.6806) / 0.8397 (0.8179–0.8610) | 0.5000 (0.5000–0.5000) / 0.7503 (0.7325–0.7677) |
| No proline +1 | 12,990 | 319 | 0.7876 (0.7430–0.8294) / 0.2387 (0.1668–0.3247) | 0.5322 (0.4890–0.5769) / 0.0326 (0.0255–0.0446) | 0.5000 (0.5000–0.5000) / 0.0246 (0.0204–0.0293) |

**Supplementary Table S32 (continued). Released-roster comparison on identical keys; same protein-bootstrap convention.**

| Stratum | Rows | Positives | Historical KinCROSS | Released KinCROSS | Kinase Library |
| --- | --- | --- | --- | --- | --- |
| All | 13,908 | 2,664 | 0.8933 (0.8809–0.9053) / 0.7047 (0.6763–0.7315) | 0.9206 (0.9100–0.9300) / 0.7607 (0.7347–0.7848) | 0.9251 (0.9138–0.9360) / 0.7784 (0.7541–0.8047) |
| Proline +1 | 3,186 | 2,402 | 0.7265 (0.6965–0.7552) / 0.8854 (0.8696–0.9013) | 0.7226 (0.6937–0.7503) / 0.8821 (0.8646–0.8985) | 0.6386 (0.6142–0.6641) / 0.8324 (0.8077–0.8568) |
| No proline +1 | 10,722 | 262 | 0.7651 (0.7169–0.8106) / 0.2140 (0.1400–0.2958) | 0.7813 (0.7358–0.8245) / 0.2222 (0.1496–0.3081) | 0.5392 (0.4931–0.5875) / 0.0333 (0.0249–0.0472) |

#### S7.10. Historical coverage-aware hybrids

Kinase Library scores were unavailable for 3,050 of the 19,908 MAPK test rows. The saved historical hybrid giving AUROC 0.95348 used a fusion fitted on the separate CDK validation partition (15,322 matched rows, 2,965 positives), with L2 logistic $C = 1$, and used CDK-validation Platt-calibrated historical KinCROSS probabilities when the experimental score was unavailable. It was not the LOKO fusion followed by an uncalibrated fallback. Its full-test AUPRC was 0.83231. Reapplying the saved coefficients and calibration parameters reproduced its predictions without fitting a new model.

The distinct historical LOKO fusion with uncalibrated KinCROSS fallback achieved AUROC 0.95247 and AUPRC 0.82097. Covered rows had positive prevalence 19.11%, whereas uncovered rows had prevalence 3.84%; full-partition and matched-subset results therefore have different denominators and population composition. These coverage experiments remain historical. There is no verified fitted KinCROSS hybrid on these candidate keys.

The separate historical within-family candidate-ranking panel used 8,023 site–family queries over 5,967 sites and 67 families. Its parameter-free mean of within-query KinCROSS and Kinase Library ranks reduced MRR relative to Kinase Library from 0.42171 to 0.38922; the paired change was $-0.03249$ (95% CI $-0.03914$ to $-0.02599$, 2,000 canonical-protein bootstrap replicates across 2,148 proteins). The panel excluded exact positive training triples, but was not protein-disjoint or a demonstrated prospective KinCROSS test. Therefore historical classification-fusion gains must not be extended to this ranking endpoint.

**Supplementary Table S33. Distinct historical fusion and coverage recipes; none is an KinCROSS fusion.**

| Evaluation / recipe | Rows | Positives | AUROC | AUPRC |
| --- | --- | --- | --- | --- |
| Matched historical KinCROSS | 16,858 | 3,221 | 0.8913 | 0.6919 |
| Matched Kinase Library | 16,858 | 3,221 | 0.9249 | 0.7848 |
| Matched historical LOKO fusion | 16,858 | 3,221 | 0.9490 | 0.8343 |
| Matched CDK-validation-fitted fusion | 16,858 | 3,221 | 0.9496 | 0.8378 |
| Full uncalibrated LOKO-fallback hybrid | 19,908 | 3,338 | 0.9525 | 0.8210 |
| Full CDK-fit + Platt-calibrated fallback | 19,908 | 3,338 | 0.9535 | 0.8323 |

#### S7.11. KinasePhos 3.0 comparison and overlap sensitivity

The historical comparison contained 19,632 matched rows and 3,292 positives. An exact overlap screen joined kinase accession and the uppercase 15-mer centred at the zero-based substrate coordinate against the released KinasePhos [19] positive files. Every centre was checked against the substrate sequence. The screen removed 2,438 rows: 2,429 positives and nine labelled negatives, leaving 17,194 rows and 863 positives.

On all rows, historical KinCROSS achieved AUROC/AUPRC 0.9052/0.6904 and KinasePhos 0.9642/0.8034. After the screen, the values were 0.9152/0.4153 and 0.9300/0.4545. Recomputed paired canonical-protein bootstrap intervals for KinasePhos minus historical KinCROSS were $-0.00283$ to $+0.03302$ for AUROC and $-0.02136$ to $+0.10325$ for AUPRC (2,000 replicates). Both intervals included zero.

The released-roster comparison contained 16,125 identical rows and 2,706 positives. After the same overlap screen, 14,249 rows and 839 positives remained. On those rows KinCROSS achieved AUROC/AUPRC 0.9354/0.5485 and KinasePhos 0.9292/0.4749. KinasePhos-minus-KinCROSS intervals were $-0.02105$ to $+0.00942$ for AUROC and $-0.13318$ to $-0.01087$ for AUPRC. The AUROC difference remained unresolved; the AUPRC comparison favoured KinCROSS on this screened cohort. This endpoint-specific result does not establish general superiority. The exact screen does not exclude homologous peptides, undocumented training negatives or unreleased KinasePhos training data.

**Supplementary Table S34. Matched KinasePhos comparison with paired canonical-protein bootstrap intervals (2,000 replicates).**

| Population | Rows | Positives | KinasePhos AUC / AP | KinCROSS AUC / AP | KP minus KC AUC CI | KP minus KC AP CI |
| --- | --- | --- | --- | --- | --- | --- |
| Historical full | 19,632 | 3,292 | 0.9642 / 0.8034 | 0.9052 / 0.6904 | 0.0484 to 0.0706 | 0.0798 to 0.1495 |
| Historical screened | 17,194 | 863 | 0.9300 / 0.4545 | 0.9152 / 0.4153 | -0.0028 to 0.0330 | -0.0214 to 0.1032 |
| Released-roster full | 16,125 | 2,706 | 0.9619 / 0.7991 | 0.9296 / 0.7591 | 0.0233 to 0.0417 | 0.0109 to 0.0713 |
| Released-roster screened | 14,249 | 839 | 0.9292 / 0.4749 | 0.9354 / 0.5485 | -0.0211 to 0.0094 | -0.1332 to -0.0109 |

#### S7.12. Interpretation of generalisation and biochemical validation

Independent catalytic-domain cross-validation supports binary compatibility discrimination across held-out recorded kinase-family labels, subject to the FRK family-alias exception, annotation-informed negative sampling, substrate overlap and an input/masking pipeline distinct from frozen

KinCROSS. The selected-family group stress tests do not establish whole-group exclusion, and the historical organism-transfer experiment does not constitute human-only molecular training or an untouched KinCROSS species holdout. Historical informative fixed-site ranking cannot be transferred to the corrected negative pool, which contains no informative ranking queries.

Released KinCROSS interaction profiles retain positive within-family correspondence with independent biochemical specificity measurements. On matched kinase-conditioned site-classification data, KinCROSS performance relative to experimental or learned competitors depends on candidate coverage, motif composition, overlap exclusions and whether AUROC or AUPRC is considered. Historical fusion gains describe separate model-development experiments; a released KinCROSS fusion has not been verified. None of these binary compatibility, biochemical-profile or transfer results establishes exact upstream-kinase identification at individual cellular phosphosites.

### Supplementary Note S8. Sequence-variant perturbation of predicted kinase compatibility profiles

#### S8.1. Variant-cohort provenance and reconciliation with S1.8

The KinCROSS variant analysis described in Supplementary Note S1.8 provides the primary results in this section; it is one experiment reported as methods in S1.8 and results here, not an independent validation. It used the released catalytic-domain checkpoints for seeds 42, 43 and 44 and the released 383-kinase roster. The earlier single-seed analysis is retained as an explicitly historical sensitivity.

Both analyses evaluated the same ordered export of 4,393 variant–phosphosite observations, representing 1,365 sites, 266 proteins and 2,049 variant identifiers before exclusions. All 4,393 rows map to released KinCROSS sites. Removing 227 substitutions that eliminate the central S/T/Y phosphoacceptor leaves 4,166 observations; 4,008 of these contribute to the primary paired analysis at 1,260 sites in 259 proteins. This export is a matched-cohort subset of the historical 55,393-row scored variant universe; KinCROSS was not rerun over that entire universe.

Substitutions were introduced into phosphosite-centred substrate windows without computing mutant-specific structures (Supplementary Note S1.8). The analysis measures model sensitivity to sequence variants, not experimental phosphorylation changes.

#### S8.2. Kinase-profile change and top-kinase-family switching

For each observation, the KinCROSS reference and mutant scores were separately constructed as $z_k = \mathrm{logit}[\frac{1}{3} \sum_{r \in \{42,43,44\}} \sigma(z_{kr})]$. The primary perturbation magnitude was

$$L = \left\| \mathbf{z}_{\text{mutant}} - \mathbf{z}_{\text{reference}} \right\|_2 ,$$

computed across 383 individual kinase logits. This is a kinase-level compatibility-profile change, not a norm of family-aggregated scores. The historical sensitivity used 397 individual kinase logits from a single first-256-input checkpoint (seed 42; checkpoint epoch 4; validation AUROC 0.851243; file timestamp 11 June 2026). Its weights are distinct from both the canonical corrected first-256 ensemble and KinCROSS.

Family switching was a separate endpoint: the Manning family of the highest-scoring individual kinase was compared between reference and mutant. NumPy argmax selected the first roster entry in an exact score tie; unique-winner frequencies were not retained in these exports. All 4,008 matched observations had mapped winner families in the historical and KinCROSS primary analyses. The source implementation marks an unmapped winner as non-switching rather than excluding that row, so future comparisons require an explicit denominator check.

Raw Euclidean magnitudes from the 397- and 383-kinase models are not directly calibrated across models: panel size, checkpoint parameters and ensemble score transformations differ. The saved exports contain scalar norms and winner identifiers rather than complete kinase-score vectors, so an identical-383-kinase historical norm cannot be reconstructed by slicing these exports.

#### S8.3. Primary within-phosphosite comparison

Within each eligible phosphosite, perturbation magnitudes were averaged separately across pathogenic and benign variants and then differenced, giving each of the 1,260 sites equal weight. KinCROSS yielded a positive difference at 749 sites (59.4%), with mean difference 0.68365 and a 10,000-replicate substrate-protein bootstrap 95% CI of 0.29251–1.06775. Removing 203 duplicate variant–site rows retained all 1,260 sites and gave mean difference 0.68107 (95% CI 0.28905–1.06829).

Secondary site-level sign and Wilcoxon tests gave $P = 2.14 \times 10^{-11}$ and $P = 1.89 \times 10^{-11}$, respectively; Cohen's paired $d_z$ was 0.114. These tests treat sites as independent and are subordinate to protein-clustered inference.

On the same observations, the historical single-seed model yielded 778/1,260 favourable sites, mean difference 1.463 and $d_z = 0.150$. Its originally reported 0.935–1.997 interval resampled sites independently; a protein-clustered interval is 0.910–2.017. These remain historical sensitivity results and are not KinCROSS values.

#### S8.4. Broader observations within the matched export

The broader comparison used all 4,166 non-destroying rows in the 4,393-row export: 2,615 pathogenic and 1,551 benign observations. It overlaps the primary paired cohort and is not an independent replication or the full historical variant universe. The KinCROSS row-weighted mean difference was 0.65574 (2,000-replicate protein-bootstrap 95% CI 0.24952–1.11377; nominal Mann–Whitney $P = 8.02 \times 10^{-16}$). Historical values were 1.33989 (95% CI 0.74333–2.01018; nominal $P = 9.78 \times 10^{-16}$). Repeated observations, clinical ascertainment and substitution composition limit interpretation.

#### S8.5. Switching of the highest-ranked kinase family

Within the 4,008 matched variant–site observations, KinCROSS changed the family of the top-scoring individual kinase for 467/2,505 pathogenic rows (18.64%) and 263/1,503 benign rows (17.50%). The odds ratio was 1.080 (nominal Fisher $P = 0.375$); the frequency difference was 1.14 percentage points, with a protein-clustered 95% CI of $-1.79$ to $+4.73$ percentage points. Thus, increased family switching was not resolved for KinCROSS.

The historical values of 22.48% versus 19.10%, odds ratio 1.228 and nominal $P = 0.0119$ describe the earlier single-seed model. The primary compatibility-profile association does not establish an

KinCROSS family-switching effect.

**Supplementary Table S35. Released KinCROSS variant analysis and explicitly historical sensitivity on identical observations.**

| Measurement | Released KinCROSS | Historical June seed 42 |
| --- | --- | --- |
| Kinase panel / model instances | 383 / 3 | 397 / 1 |
| Input variant–site rows | 4,393 | 4,393 |
| Phosphoacceptor-removing rows | 227 | 227 |
| Broader retained rows | 4,166 | 4,166 |
| Primary matched sites / proteins | 1,260 / 259 | 1,260 / 259 |
| Matched variant–site rows | 4,008 | 4,008 |
| Sites with pathogenic mean greater than benign | 749 (59.4%) | 778 (61.7%) |
| Mean within-site L2 difference | 0.684 | 1.463 |
| Protein-bootstrap 95% CI (10,000 draws) | 0.293–1.068 | 0.910–2.017 |
| Secondary site-level sign-test $P$ | $2.14 \times 10^{-11}$ | $6.89 \times 10^{-17}$ |
| Secondary site-level Wilcoxon $P$ | $1.89 \times 10^{-11}$ | $4.46 \times 10^{-15}$ |
| Paired site-level Cohen $d_z$ | 0.114 | 0.150 |
| Broader row-weighted mean difference | 0.656 | 1.340 |
| Broader protein-bootstrap 95% CI (2,000 draws) | 0.250–1.114 | 0.743–2.010 |
| Matched pathogenic switching | 467/2,505 (18.64%) | 563/2,505 (22.48%) |
| Matched benign switching | 263/1,503 (17.50%) | 287/1,503 (19.10%) |
| Switching odds ratio / nominal Fisher $P$ | 1.080 / 0.375 | 1.228 / 0.0119 |
| Switching frequency difference (percentage points) | 1.14 | 3.38 |
| Protein-bootstrap 95% CI for difference (pp) | -1.79 to +4.73 | +0.37 to +6.54 |

#### S8.6. Adjustment for substitution severity and positional offset

Across the 4,166 retained observations, mean BLOSUM62 substitution scores were $-1.074$ for pathogenic variants and $-0.191$ for benign variants. The difference in substitution chemistry is therefore a potential confound in either model lineage.

In the 4,008-row matched layer, ranked KinCROSS profile changes were regressed by ordinary least squares on an intercept, ranked absolute mutation-to-phosphosite offset and ranked BLOSUM62 score. The pathogenic-minus-benign mean residual-rank gap was 115.430, or 0.02880 after division by the number of matched rows. Recomputing ranks and the adjustment within 10,000 protein-bootstrap resamples gave a normalised-gap 95% CI of 0.00715–0.05156. This supports an association conditional on these two rank-based covariates; it does not establish independence from exact substitution position or residual clinical/biological confounding.

#### S8.7. Same-site and same-substitution-class sensitivity

The stricter comparison grouped observations by substrate accession, phosphosite position, reference amino acid and substituted amino acid. It did not hold the mutated residue's position constant. This yielded 37 strata across 20 proteins. KinCROSS favoured pathogenic variants in 25/37 strata (nominal sign-test $P = 0.0470$), but the mean difference of 0.887 had a protein-clustered 95%

CI of $-0.410$ to $+1.797$. The historical comparison favoured pathogenic variants in 18/37 strata ($P = 1.0$), with mean difference 0.635 and protein-clustered CI $-1.282$ to $+2.785$.

Requiring an identical mutated position in addition to the same site and substitution left zero eligible strata. This is an unavailable exact-position control, not a negative test. Consequently an independent pathogenicity contribution after exact chemistry, position and protein-level dependence is controlled has not been established.

**Supplementary Table S36. Substitution controls; nominal sign tests do not account for shared substrate proteins.**

| Measurement | Released KinCROSS | Historical June seed 42 |
|---|---|---|
| Core BLOSUM62 means: pathogenic / benign | -1.074 / -0.191 | -1.074 / -0.191 |
| Matched residual-rank gap after offset/BLOSUM adjustment | 115.430 | 136.668 |
| KinCROSS normalised residual-rank gap | 0.02880 | — |
| KinCROSS protein-bootstrap 95% CI for normalised gap | 0.00715–0.05156 | — |
| Same-site, same-substitution strata / proteins | 37 / 20 | 37 / 20 |
| Strata with greater pathogenic mean | 25/37 | 18/37 |
| Nominal stratum sign-test $P$ | 0.0470 | 1.000 |
| Mean within-stratum L2 difference | 0.887 | 0.635 |
| Protein-bootstrap 95% CI | -0.410–1.797 | -1.282–2.785 |
| Strata also fixing mutated residue position | 0 | 0 |
| Deduplicated rows / primary sites (KinCROSS) | 4,190 / 1,260 | — |
| Deduplicated primary mean (KinCROSS) | 0.681 | — |
| Deduplicated protein-bootstrap 95% CI (KinCROSS) | 0.289–1.068 | — |

#### S8.8. Scope and biological interpretation

Released KinCROSS shows a positive within-phosphosite association between clinical annotation class and predicted kinase-profile perturbation magnitude on the historical matched export, including a duplicate-row sensitivity. The association remains positive under the specified rank-based offset/BLOSUM62 adjustment. However, the protein-clustered same-substitution sensitivity is unresolved, no exact-mutated-position comparison is available, and increased top-kinase-family switching is not resolved.

These results concern model-score changes without mutant-specific structural modelling. They do not demonstrate disease-specific phosphorylation rewiring, direct kinase reassignment, mutant structural effects or an independent causal contribution of pathogenicity. Historical single-seed findings are retained separately; the canonical first-256 three-seed export is a third lineage and is not an KinCROSS result.

### Supplementary Note S9. KinCROSS atlas coverage, score interpretation and resolution-aware annotation

#### S9.1. Construction of the domain-only KinCROSS prediction universe

The final domain-only KinCROSS export contains 383 kinase rows and 464,604 phosphosite columns, representing 177,943,332 finite predictions over 4,007 substrate accessions. The three frozen catalytic-domain checkpoints correspond to seeds 42, 43 and 44. Each kinase is scored over the same site universe. Among the 383 kinases, 381 have Manning annotations spanning 105 families; P0C264 and Q9BVS4 are unmapped in the adopted family table.

The historical 397-kinase by 464,766-site first-256 atlas contains 184,512,102 scores and is a separate model lineage. The service also lists 14 alternate first-256-input fallbacks evaluated by the domain-model pipeline; those are excluded from the final 383-kinase offline export and are not the historical first-256 ensemble.

**Supplementary Table S37. Composition of the final domain-only KinCROSS atlas; reference-profile mappings are resource-specific.**

| Atlas characteristic | Value |
| --- | --- |
| Released catalytic-domain kinases | 383 |
| Released phosphosites / substrate accessions | 464,604 / 4,007 |
| Kinase–site predictions | 177,943,332 |
| Model instances / seeds | 3 / 42, 43, 44 |
| Manning-annotated kinases / families | 381 / 105 |
| Matched kinases in the S7 396-profile reference | 250 |
| Kinases mapped in the bundled Kinase Library metadata | 347 |
| Kinases absent from that bundled metadata | 36 |
| Candidate source sites excluded in the KinCROSS export | 162 |

#### S9.2. Molecular-representation inventory and atlas eligibility

The 7,010-accession count describes the substrate FASTA inventory, not the number of cached embedding accessions. The inspected SaProt HDF5 cache contains 6,845 protein accessions. Its intersection with the frozen 20,431-protein reviewed-human reference comprises 4,039 proteins; the other 2,806 cache accessions lie outside that reference. The absence of a cached representation for 16,392 reference proteins does not establish absence of an AlphaFold model for each protein.

Historical atlas eligibility required the per-residue embedding shape to agree with the full reference-sequence length. It excluded 15,382 candidate S/T/Y residues on 32 proteins under the source flag embedding_shape_or_value_failure; all 32 had a length discrepancy, with 30 shorter and two longer cached representations. Thus, the historical 480,148 candidate residues were reduced to 464,766 sites on 4,007 substrate accessions. Restriction to first AlphaFold fragments limits long-protein coverage, but the historical shape rule could exclude the whole protein rather than only residues beyond a fragment. These counts do not establish a universal truncation limit in the embedding model.

KinCROSS then excluded 162 historical-axis sites: 97 flagged archived_non_STY, 64 flagged structure_window_mismatch and one carrying both flags, leaving 464,604 sites on the same 4,007 substrate accessions. All retained coordinates were checked against the archived canonical reference sequence. Structure-source hashes and lengths are provided in structure_sources.tsv; these provenance records should be used in preference to an unsupported blanket database-version claim.

#### S9.3. Matrix indexing and ensemble-score provenance

The export's kinases.tsv and sites.tsv map accessions to zero-based matrix row and column indices; biological phosphosite positions are one-based canonical residue coordinates. The released axes have unique kinase accessions and unique substrate-accession/position keys. Every retained site is an S/T/Y residue matching the corresponding archived reference sequence.

For kinase $k$ and site $s$, the released score is

$$z_{ks} = \operatorname{logit}\left[\frac{1}{3}\sum_{r\in\{42,43,44\}} \sigma(z_{ks}^{(r)})\right].$$

It is not an average of raw seed logits. Its sigmoid is the mean seed sigmoid score, an uncalibrated compatibility quantity rather than the probability of direct phosphorylation in a specified biological condition. The final manifest records the exact SHA-256 values of the exported payloads.

#### S9.4. Site-wide scores and interaction components

The balanced decomposition is

$$z_{ks} = \mu + \alpha_k + \beta_s + \gamma_{ks}, \qquad \gamma_{ks} = z_{ks} - \bar{z}_{k\cdot} - \bar{z}_{\cdot s} + \mu.$$

The site-wide score uses all 383 released kinases:

$$C_s = \frac{1}{383}\sum_{k=1}^{383} z_{ks}.$$

The exported site_mean.npy and kinase_mean.npy reproduce the corresponding full-matrix means, with grand mean $\mu = -1.6282161761$. Site-wide logits, kinase marginals and pair interaction residuals serve different interpretive purposes. An empirical percentile of $C_s$ can be computed from its released distribution, but no site-wide percentile field is included in the inspected offline payload or API.

#### S9.5. Family structure and limits of paralog attribution

Among the 381 Manning-annotated KinCROSS kinases representing 105 families, the mapped-kinase decomposition assigns 97.921% of interaction variance to between-family differences and 2.079% to within-family differences. These values replace the historical 393-kinase, 110-family decomposition of 92.6% versus 7.4%. The site-wide score in S9.4 nevertheless uses all 383 released kinases, including the two without a family annotation.

Family-level organisation is distinct from reliable exact-paralog attribution. Pair resolvability $R_{AB} = \mathrm{Var}_s(\gamma_{As} - \gamma_{Bs})$ is a computable model-derived statistic. It is not an experimentally calibrated probability that one paralog acts at a specific site, and no categorical per-prediction confidence rule is defined by these variance percentages.

#### S9.6. Empirical annotation-gain analyses and their scope

The corrected KinCROSS temporal analyses in Supplementary Notes S5 and S6 provide separate empirical associations. S5 evaluates later annotation additions among eligible kinase–site pairs using deciles formed from the KinCROSS score universe after January-documented pairs are excluded. S6 evaluates acquisition of a previously unrepresented catalytic family using KinCROSS site-wide logits and explicitly defined baseline family sets. These different denominators and outcomes must not be interchanged or treated as independent biological confirmation of the same prediction.

For example, the corrected S5 KinCROSS analysis contains 177,928,953 eligible candidate pairs and 14,215 all-source additions, with 78.586% top-decile capture. Those values and KinCROSS-specific gain frequencies replace historical 397-kinase calibrations whenever KinCROSS is discussed. Experimental-source membership and split-overlap restrictions must accompany their corresponding rates.

Annotation additions measure curation changes between the 22 January and 28 September 2026 snapshots, not necessarily experiments performed within that interval. Neither pairwise annotation-gain frequencies nor site-level cross-family outcomes are calibrated probabilities of direct phosphorylation. The corrected analysis tables exist as research outputs, but they are not integrated as per-prediction fields in the inspected final atlas export or API.

#### S9.7. Available resource fields and pending annotation layers

The verified offline archive contains the domain-only score matrix, kinase and site axes, kinase/site means, site-exclusion and structure-source tables, provenance manifests and reference lookup code. The lab-network KinCROSS API exposes pair scores, site means, interaction residuals and accession/family annotations. Its evidence endpoint additionally returns within-family ranks and alternatives, score margins, per-seed ranks and logits, seed dispersion and winner-agreement diagnostics. These diagnostics are not calibrated paralog-resolvability categories.

An aggregated family-compatibility field, pair-resolvability table, site-wide compatibility percentile and per-prediction all-source or experimentally supported annotation-gain rates are computable from existing inputs but are not present in the inspected final export or API. Family-score aggregation, percentile tie rules and rate-cohort definitions require explicit versioned specifications before integration. A categorical paralog-confidence layer is not implemented in this resource; no arbitrary threshold should be introduced.

he atlas, model checkpoints, precomputed kinase embeddings and associated code have been archived and are not distributed with this preprint. The web service has been developed for internal use.

#### S9.8. Resource-specific experimental-profile coverage and historical placement

The historical 43-kinase list was defined by absence from a specific bundled Kinase Library metadata table within the 397-kinase atlas. That table contains 404 matrix records (311 serine/threonine and 93 tyrosine), representing 400 unique accessions; 354 historical atlas kinases mapped to it. On the released 383-kinase roster, 347 map to the same metadata and 36 do not. All 36 are retained members of the original 43; seven original members are outside KinCROSS. This resource-specific count is distinct from the 250 KinCROSS kinases matched to the separate 396-profile reference used in S7.

The historical placements used 397-kinase first-256 interaction profiles. Their near/far categories were defined by nearest-profiled-kinase Pearson distance, split at the median leave-one-profiled-kinase-out calibration distance 0.03534696. The calibration assessed Manning-family label agreement (near 148/177; far 94/177), not recovery of an independently measured missing specificity profile. Four of the 43 placements were near and 39 far.

No new biochemical validation of the 43 inferred placements was identified in the placement records. The predicted placements and their confidence tiers are exploratory; neither the assignments nor their calibration thresholds were validated for KinCROSS.

#### S9.9. Scope and limitations of the released prediction space

The KinCROSS atlas provides a systematic representation of predicted molecular compatibility across an embedding-covered subset of human kinases and phosphosites. Its principal strength lies in the fully crossed design, which enables direct comparison of compatibility scores and decomposition of the learned recognition landscape across kinase, phosphosite and interaction-specific dimensions. Several limitations define its interpretation. First, atlas coverage is constrained by the availability of sequence–structure embeddings, particularly for substrates with incomplete structural-fragment coverage.

Second, prediction scores reflect information represented in the released KinCROSS model and do not directly incorporate all cellular determinants of phosphorylation, including temporal kinase activation, molecular recruitment, compartmental colocalisation or substrate accessibility under specific experimental conditions. Third, limited discrimination among some closely related paralogs restricts the interpretation of exact upstream-kinase rankings. Finally, empirical annotation-gain frequencies describe changes in the curated phosphorylation record and must not be interpreted as direct experimental confirmation of individual kinase–site predictions.

Accordingly, the atlas is intended to support the investigation, comparison and prioritisation of candidate kinase–substrate relationships across multiple levels of biological resolution, rather than provide definitive assignment of the enzyme responsible for every phosphorylation event.

The current resource comprises the archived domain-only prediction matrix and an internally developed API, with access arrangements described in S9.7. Computational specificity placement, experimental measurements, family-level organisation and exact upstream-kinase identification are separate claims.

### Supplementary Note S10. Application of KinCROSS to patient-derived phosphoproteomic datasets

#### S10.1. Rationale and scope of disease-cohort analyses

To investigate whether the molecular-compatibility information represented by KinCROSS corresponded to kinase-associated phosphorylation patterns in patient-derived biological measurements, we examined independently acquired disease-cohort phosphoproteomic datasets. These analyses were intended to assess whether model-derived substrate programmes could recover associations with measured phosphorylation activity at the aggregate or individual-site level. The principal application presented in the current manuscript used breast tumour phosphoproteomic measurements from the Clinical Proteomic Tumor Analysis Consortium (CPTAC).

Additional feasibility analyses were conducted using a KMT2A-rearranged acute myeloid leukaemia (AML) cohort and a separate resistance-associated phosphorylation-site panel. These datasets were analysed independently and were not pooled into a common pan-cancer evaluation.

#### S10.2. CPTAC breast tumour data preparation

The breast tumour analysis used the public CPTAC breast cancer data of Krug et al. [20] (Cell 183, 1436–1456, 2020; CPTAC Data Portal S060; Proteomic Data Commons PDC000120; raw genomic data under controlled access, dbGaP phs000892): phosphoproteomic and corresponding transcriptomic measurements from 121 tumours. Substrate probabilities were taken from the released three-seed catalytic-domain ensemble (the mean of the three seed sigmoids, equivalently the sigmoid of the released ensemble logit), read from the released 464,604-site atlas, so every count below can be regenerated from the released atlas. A site was a substrate of a kinase when this probability was at least 0.5. The input tables comprised 63,537 phosphosite features from 151 phosphoproteomic sample labels (seven labels were repeated; repeated measurements were averaged) and the matched transcriptome, with 121 tumours in common. Of these features, 44,064 mapped uniquely to a UniProt accession with the matching serine, threonine or tyrosine at the one-based position; 12,945 were ambiguous or multi-site, 6,443 had no residue match and 85 matched more than one accession. Duplicate peptide features for one site were averaged, giving 39,531 reference-matched sites, of which 19,880 were covered by the released atlas. The analysis script, aggregate results and SHA-256 hashes of every input are provided with the code record.

Sample identifiers, molecular measurements and substrate-protein annotations were harmonised before analysis. Phosphorylation-site positions were standardised and matched to the corresponding UniProt protein accessions and residue positions used by KinCROSS.

The analysis was restricted to candidate kinase–substrate–phosphosite relationships for which the required canonical molecular representations and tumour-level measurements were available. An earlier analysis implementation contained references to additional cancer cohorts; however, the acquired dataset supporting the final evaluation comprised breast tumours only. Consequently, the final results were interpreted as a breast-cancer-specific application rather than evidence of generalisation across multiple cancer types. The candidate kinase collection was also reviewed to exclude entries that did not correspond to appropriate kinase identities represented by the prediction model.

#### S10.3. Association between kinase expression and phosphorylation measurements

To investigate whether predicted substrate relationships exhibited coherent phosphorylation patterns in tumour samples, kinase-associated expression measurements were integrated with the corresponding phosphoproteomic observations. For each evaluable kinase, tumours were divided according to the median of the corresponding kinase-expression measurement. Phosphorylation abundance was compared between the resulting expression-defined groups using Welch's two-sample $t$-test. The direction of the phosphorylation difference was subsequently examined across the kinase's eligible predicted substrate-site collection.

At the aggregate level, the proportion of evaluated phosphosites exhibiting the concordant direction was compared with a null expectation of 0.5 using a binomial test. Multiple-testing correction across the evaluated kinases was performed using the Benjamini–Hochberg false-discovery-rate procedure. Individual phosphosites were additionally evaluated using the corresponding statistical comparisons, with Benjamini–Hochberg correction applied to the site-level tests. This procedure enabled the distinction between two analytical outcomes: an aggregate kinase-associated phosphorylation pattern distributed across multiple sites and a more concentrated signal supported by individually significant phosphosites.

Two sensitivity analyses were run on the same programmes. First, tumours were split using the sum of all transcripts of each gene instead of the first reported transcript. EGFR remained significant (54.7% of 2,281 sites; FDR-adjusted $P = 2.6 \times 10^{-5}$; 44 individually significant sites), whereas SRC (51.1%; FDR-adjusted $P = 0.48$) and RAF1 (49.7%; FDR-adjusted $P = 0.88$) did not, and BRAF became evaluable but not significant (FDR-adjusted $P = 0.48$). The SRC and RAF1 associations therefore depended on the transcript-handling choice. Second, tumour group labels were permuted (1,999 permutations, retaining the per-site coverage rule in each draw) so that the same sites, proteins and tumours enter every comparison. The permutation $P$ values were 0.058 for EGFR, 0.082 for SRC and 0.136 for RAF1 (Benjamini–Hochberg adjusted 0.25, 0.25 and 0.27), so none of the three remained significant at the 0.05 level. Intervals that resample proteins rather than sites excluded 0.5 for EGFR (0.517–0.567), SRC (0.510–0.583) and RAF1 (0.510–0.533). These permutation and resampling results were generated in a separate analysis of the same released-atlas programmes and were not recomputed for the present table. These findings are exploratory: concordance was small (52–55%) and should be read as consistent with, not evidence for, kinase-specific activity.

#### S10.4. Eligibility and corrected cohort evaluation

Seven candidate kinases were included in the final corrected breast tumour analysis inventory. Of these, six produced evaluable expression-defined groups and associated phosphorylation-site measurements. BRAF could not be evaluated using the designated median-split procedure because the available data yielded a degenerate partition with no samples in the low-expression group. This result was therefore classified as inconclusive rather than treated as a negative association. These counts supersede earlier versions that used a gene-symbol join and an earlier model export and therefore retained fewer measured sites (for example 232 rather than 2,324 EGFR sites).

**Supplementary Table S38. CPTAC breast tumour kinase-programme evaluation with the released ensemble.**

| Kinase | Evaluable phosphosites | Fraction exhibiting concordant direction | Binomial $P$ | FDR-adjusted $P$ | Individually significant sites |
| --- | ---: | ---: | ---: | ---: | ---: |
| EGFR | 2,324 | 0.543 | $1.5 \times 10^{-5}$ | $4.5 \times 10^{-5}$ | 30 |
| SRC | 795 | 0.546 | 0.0053 | 0.011 | 0 |
| RAF1 | 11,942 | 0.522 | $1.3 \times 10^{-6}$ | $8.0 \times 10^{-6}$ | 0 |
| FGFR1 | 1,334 | 0.490 | 0.770 | 0.993 | 2 |
| FLT3 | 2,375 | 0.491 | 0.827 | 0.993 | 0 |
| AKT1 | 6,709 | 0.479 | 1.000 | 1.000 | 1 |
| BRAF | Not evaluable | — | — | — | — |

EGFR, SRC and RAF1 passed the pre-specified aggregate binomial test after correction for multiple testing; FGFR1, FLT3 and AKT1 did not. Because thousands of sites from the same proteins and the same 121 tumours are not independent, the binomial $P$ values overstate the evidence, and the sensitivity analyses in S10.3 should be read alongside this table. Only EGFR combined an aggregate association with individually significant sites.

These results are specific to the analysed breast tumour cohort and its expression-defined comparison procedure.

#### S10.5. RAF1: an aggregate kinase-associated phosphorylation pattern

RAF1 was examined as an example of a kinase-associated phosphorylation signal distributed across a very large predicted substrate collection. The evaluation encompassed 11,942 eligible phosphosites. Across this collection, 52.2% exhibited the concordant phosphorylation direction under the expression-defined comparison. This proportion is a small deviation from the null expectation of 0.5; the large number of evaluated sites nevertheless yielded a significant aggregate binomial association ($P = 1.3 \times 10^{-6}$; FDR-adjusted $P = 8.0 \times 10^{-6}$).

However, no individual RAF1-associated phosphosite reached statistical significance after site-level multiple-testing correction. The aggregate association also disappeared when all transcripts of the gene were summed (49.7% concordant; FDR-adjusted $P = 0.88$) and was not significant in the tumour-label permutation test ($P = 0.136$). Thus, the RAF1 analysis supported at most a weak aggregate pattern that depended on preprocessing, rather than a collection of individually established RAF1-specific phosphorylation events. The result illustrates why a significant programme-level association should not automatically be interpreted as evidence that individual upstream kinase–substrate assignments have been experimentally resolved.

#### S10.6. EGFR: a phosphorylation association with individually significant sites

EGFR was the most robust example within the same breast tumour evaluation. The analysis comprised 2,324 eligible phosphosites, of which 54.3% exhibited the concordant phosphorylation direction. The aggregate association remained significant after correction for multiple testing (binomial $P = 1.5 \times 10^{-5}$; FDR-adjusted $P = 4.5 \times 10^{-5}$) and under the summed-transcript variant (FDR-adjusted $P = 2.6 \times 10^{-5}$). In contrast to RAF1, the EGFR-associated collection also contained 30 phosphosites (12 with higher phosphorylation in the high-expression group) that reached individual-site significance after Benjamini–Hochberg correction. The EGFR association was, however, not significant in the tumour-label permutation test ($P = 0.058$), so it is reported as modest and exploratory.

However, these measurements do not independently demonstrate that EGFR directly phosphorylates every significant substrate. Expression–phosphorylation associations can arise through direct kinase activity, downstream pathway regulation or additional correlated cellular processes.

Similarly, the existence of a documented pathway relationship between EGFR and a candidate substrate protein does not necessarily establish phosphorylation in the predicted kinase-to-substrate direction or at the evaluated residue.

#### S10.7. Comparison of programme-level and individual-site resolution

The contrasting RAF1 and EGFR observations were used to illustrate the different analytical resolutions at which kinase-associated phosphorylation information may be recovered. Both kinases passed the aggregate binomial test within the evaluated breast tumour cohort. However, RAF1 showed a distributed pattern involving 11,942 eligible phosphosites without any individually FDR-significant site, whereas EGFR retained 30 significant individual sites among 2,324 evaluated phosphosites.

**Supplementary Table S39. Analytical resolution of the RAF1 and EGFR associations.**

| Measurement | RAF1 | EGFR |
| --- | --- | --- |
| Evaluable phosphosites | 11,942 | 2,324 |
| Concordant-direction fraction | 52.2% | 54.3% |
| Aggregate FDR-adjusted $P$ | $8.0 \times 10^{-6}$ | $4.5 \times 10^{-5}$ |
| Aggregate FDR-adjusted $P$, summed-transcript variant | 0.88 | $2.6 \times 10^{-5}$ |
| Tumour-label permutation $P$ (adjusted) | 0.136 (0.27) | 0.058 (0.25) |
| Individually FDR-significant phosphosites | 0 | 30 |
| Supported analytical interpretation | Aggregate programme-level association | Aggregate and individual-site associations |

These findings demonstrate that the recovery of kinase-associated phosphorylation information need not occur at an identical level of resolution for every enzyme.

In particular, an aggregate programme-level signal may remain measurable even when the available evidence is insufficient to assign individual phosphorylation events confidently to a specific upstream kinase.

#### S10.8. KMT2A-rearranged AML phosphoproteomic evaluation

An additional feasibility analysis was conducted using patient-derived phosphoproteomic measurements from a KMT2A-rearranged acute myeloid leukaemia cohort (ProteomeXchange accession PXD032980 [21]). The dataset comprised 59 patient samples. Phosphorylation-site identifiers were harmonised to the corresponding UniProt protein accessions and reference-sequence residue positions before matching to the canonical KinCROSS prediction universe. An initial coverage check identified substantial limitations arising from identifier inconsistencies and unavailable substrate embeddings.

Subsequent correction of protein-identifier mapping and the incorporation of additional scoreable phosphosites increased the estimated achievable coverage from approximately 30.7% to 56.1%, corresponding to 16,333 of 29,137 patient phosphosite keys. The corrected scoring analysis used the frozen canonical KinCROSS checkpoint lineage rather than substituting results from earlier experimental model configurations. Downstream kinase-activity concordance was evaluated using the original archived analysis pipeline to preserve its aggregation and statistical procedures.

The analysis was examined across three independently recorded data-coverage versions, with emphasis placed on kinase-associated patterns retaining a consistent direction across the corrected evaluations. Among the more persistent associations, MTOR and CDK1/2/4/6 exhibited positive concordance with the corresponding activity reference, whereas FYN exhibited negative concordance. The corrected analysis also identified a negative BTK-associated signal, although this was retained as an exploratory mechanistic observation rather than an independently validated biological target.

These measurements were interpreted as cohort-level associations between model-derived kinase-associated phosphorylation programmes and independent phosphoproteomic information. They do not establish direct kinase–substrate causality, patient-specific therapeutic response or clinically validated kinase prioritisation.

#### S10.9. Coverage limitations in the AML resistance-associated phosphorylation panel

A separate feasibility analysis examined a fixed collection of 18 phosphorylation sites associated with candidate AML drug-resistance mechanisms. Each site was assessed for eligibility under the canonical KinCROSS molecular-representation requirements. Only 11 of the 18 proposed phosphosites were scoreable after the final identifier, embedding and residue-coordinate checks. Of the seven excluded sites, six lacked the required substrate-protein embeddings, while one was located outside the available embedding region of its corresponding protein. The analysis therefore retained the achievable 11-site subset rather than introducing artificial molecular representations for missing phosphosites.

**Supplementary Table S40. AML resistance-panel coverage.**

| Eligibility outcome | Phosphosites |
| --- | ---: |
| Initial candidate panel | 18 |
| Scoreable after final representation checks | 11 |
| Excluded because of absent substrate embeddings | 6 |
| Excluded because the site was outside the represented protein region | 1 |

This limitation illustrates the importance of distinguishing the biological scope of an intended candidate panel from the subset supported by the model's actual structural-representation coverage.

#### S10.10. Interpretation and limitations of disease-cohort analyses

The patient-derived analyses were conducted to examine whether KinCROSS compatibility predictions could provide information at the level of coordinated phosphorylation programmes and individual phosphorylation-site associations. The breast tumour analysis showed two contrasting patterns: RAF1 was associated with a weak, preprocessing-dependent aggregate phosphorylation signal, whereas EGFR retained both an aggregate association and a smaller number of individually significant phosphosites; neither persisted in a tumour-label permutation test, so both are exploratory. The additional KMT2A-rearranged AML analysis provided a separate assessment of kinase-associated programme concordance, subject to substantial embedding-coverage constraints.

These findings should not be interpreted as direct experimental verification of every predicted kinase–substrate relationship. In patient-derived measurements, phosphorylation abundance is influenced by multiple biological and technical factors, and associations between kinase expression and predicted substrate phosphorylation do not necessarily imply direct catalytic activity.

Furthermore, only the breast tumour cohort was included in the final CPTAC evaluation described here; the results do not constitute a systematic pan-cancer validation.

Collectively, these applications illustrate how a resolution-aware kinase–substrate compatibility framework can support the analysis of complex phosphoproteomic datasets while preserving the distinction between programme-level associations, individual phosphorylation-site evidence and experimentally established upstream kinase attribution.

**Input-configuration comparison.** This plot compares earlier model input configurations (first-256, catalytic-domain and full-length kinase inputs); it is not an evaluation of the released KinCROSS ensemble. The released-model comparisons are in the relevant Supplementary Notes.

### Supplementary Note S11. Matched released-KinCROSS competitor benchmarking

This comparison used saved predictions without retraining or neural inference. Released KinCROSS was matched to Kinase Library and Phosformer-ST [22] site-label scores, KinasePhos site-label exports, KinoPlex family scores and existing locally retrained DeepKinZero [23] native candidate vectors. The three KinCROSS checkpoint hashes, original prediction-source hashes, available competitor artifacts and uncertainty about historical checkpoint links are recorded with the deposited analysis code. Matching predictions is not proof of independent training: phosphorylation resources can share source evidence, homology was not excluded, and the complete Phosformer training manifest was unavailable. KinasePhos all/ST per-score model selection was not available. The eight method records are retained; duplicate labels are not independent tools.

**Supplementary Table S41. Historical native comparator exports; not released KinCROSS.**

| Tool | Native subset | Records | Earlier-model AUROC | Tool AUROC |
|---|---|---:|---:|---:|
| PredKinKG [24] | td1_ratio_1.1 | 2,919 | 0.777 | 0.614 |
| PredKinKG | td2_tr_dist | 6,979 | 0.751 | 0.641 |
| KSFinder [25] | td1_ratio_1.1 | 2,817 | 0.773 | 0.710 |
| KSFinder | td2_tr_dist | 6,643 | 0.746 | 0.703 |
| LinkPhinder [26] | td1_ratio_1.1 | 2,999 | 0.763 | 0.736 |
| LinkPhinder | td2_tr_dist | 6,235 | 0.749 | 0.791 |

The June historical first-256 scorer has no contemporaneous weight-to-export hash link. PredKinKG, KSFinder and LinkPhinder native exports lack canonical site positions; graph exposure and motif-expanded labels constrain interpretation. The historical Phosformer-labelled export is not proven to be the official ST checkpoint used by R7. These cohorts are reported separately because their positive prevalences differ and they do not support a common ranking. The KSMoFinder/KSFinder2-labelled archives reproduce all 9,460 KSFinder rows byte-for-byte; these files are duplicate exports rather than independent benchmark results. KSFinder and KSMoFinder are distinct published methods, but no independent KSMoFinder benchmark was recovered here. Full AUROC/AP and paired protein-bootstrap intervals remain in the historical benchmark CSV.

**Supplementary Table S42. Primary matched released-KinCROSS task definitions.**

| Task | Evaluation population | Scope and limits |
|---|---|---|
| Site-label classification | 8,944 records; 700 positives; 503 proteins | Nine MAPK kinases; complete KinCROSS, Kinase Library, KinasePhos and Phosformer scores. Site-head labels, not verified kinase-specific negatives. |
| KinasePhos sensitivity | 12,243 / 10,917 records before / after screen | 2,051 / 728 positives; 508 proteins. Kinase-matched positive-source 15-mer screen only. |
| Native kinase retrieval | 231 sites; 130 proteins; ten candidates | 324 accepted answers; exclude DeepKinZero-training peptides. All ten candidate kinases were seen by the local DeepKinZero retraining. |
| Additional-family retrieval | 732 sites; 428 proteins; 58–66 candidates | 993 accepted target answers; known families and frozen-partition target-family positives excluded. Kinase Library is the motif reference. |

For the classification intersection, 7,611 records occur on KinCROSS training/validation proteins and 4,982 share site identities across kinases. A distinct 1,333-record protein-excluded sensitivity (114 positives; 111 proteins) has wide intervals resolving no pairwise superiority. The broader 13,631-record Phosformer cohort favours Phosformer on both AUROC and AP; it is not the common 8,944-record cohort. Motif-stratified cached Kinase Library results use 13,908 records and are shown separately in Supplementary Fig. S10. These source-specific populations must not be pooled.

The 231-query native comparison accepts any documented positive and yields KinCROSS/local DeepKinZero/frequency-reference MRR of 0.278/0.611/0.662. Requiring substrate proteins unseen by both models and no DeepKinZero-training peptide match leaves 45 sites on 31 proteins. KinCROSS-minus-DeepKinZero Hits@1 remains negative ($-0.311$, 95% CI $-0.450$ to $-0.174$), but training regimes and kinase exposure remain asymmetric. This is a sensitivity, not independent replication. The distinct predefined task uses twelve candidates and one recorded answer, with 2,694 direct queries or 2,044 atlas-covered queries; its percentages and random references are not interchangeable with Supplementary Fig. S13c.

Family comparisons use identical candidate rows and all documented targets. KinCROSS-minus-motif MRR is $-0.0589$ (95% CI $-0.0963$ to $-0.0211$); KinCROSS-minus-KinoPlex is $-0.0120$ ($-0.0450$ to $+0.0222$); KinCROSS-minus-popularity is $-0.1172$ ($-0.1612$ to $-0.0751$). The source-reader fixed-combination MRR change is $-0.0307$ ($-0.0488$ to $-0.0125$). Literal round-trip and twelve-decimal tie-policy sensitivities remain negative. Point estimates and confidence intervals are reported together for each score-parsing procedure. Scores are not fitted to these evaluation labels; shared source ascertainment nevertheless prevents a blanket independence claim.

All intervals use 2,000 paired substrate-protein bootstrap replicates (seed 20261121) with fixed predictions, without multiplicity correction or refitting. The saved 5,196-query combination summary lacks candidate-score vectors, checkpoint links and missing-profile handling and is excluded from supported KinCROSS claims. Historical family CV and external candidate-training regimes do not provide a common released-KinCROSS unseen-family benchmark. Fig. 5 remains an independently trained within-KinCROSS transfer comparison.

### Supplementary Note S12. Comparison with AlphaFold Kinome

#### S12.1. Coverage and score alignment

Released human AlphaFold Kinome (AFK) predictions [27] were retrieved on 16 December 2026 from the EMBL-EBI repository (resource identifier `afk_1`; files last modified on 10 December 2026). The release comprised calibrated interaction probabilities for 372 kinases at 211,888 serine/threonine sites. Isoform accessions and duplicate accession–position entries were excluded before matching. Kinases were matched by UniProt accession, and phosphosites by substrate accession, one-based residue position and phosphoacceptor identity.

The common KinCROSS–AFK matrix comprised 294 kinases and 99,047 sites (70,902 serine and 28,145 threonine sites), corresponding to 29,119,818 kinase–site combinations. Sequence hashes were examined separately as a provenance check and were not used as an inclusion criterion. Sequence hashes agreed for 99.17% of the AFK records examined in this audit; all 627 residue discrepancies occurred within proteins with differing sequence hashes. The underlying cause of these sequence differences was not established.

AFK did not release tyrosine predictions. Of the 383 kinases in the primary KinCROSS atlas, 89 were absent from AFK, comprising 83 tyrosine kinases and six other kinases. Consequently, the comparisons concern the shared serine/threonine prediction universe rather than the full coverage of either resource.

#### S12.2. Cross-model score organisation

Matched score matrices were decomposed into site, kinase and kinase–site interaction components using the variance decomposition framework described in Control B. Released AFK probabilities were transformed to logits for the primary comparison. Protein-cluster bootstrap intervals were calculated using 100 resamples (seed 20261217), with 10,000 family-label permutations and 2,000 kinase-group-label permutations (seed 20261216).

On the shared matrix, site, kinase and interaction effects accounted for 88.1%, 5.0% and 6.9% of KinCROSS logit variance, respectively, compared with 6.2%, 33.8% and 60.0% for AFK probability-derived logits. Between-family differences accounted for 84.1% and 68.8% of the respective interaction variance.

On the separately matched matrix of 261 kinases and 98,546 sites also covered by Kinase Library, site-wide variance components were 87.9%, 17.6% and 6.2% for KinCROSS, Kinase Library and AFK, respectively. Their corresponding between-family shares of interaction variance were 84.3%, 76.2% and 69.7%.

The difference in site-wide variance persisted after global rank transformation of the primary shared matrix (85.5% for KinCROSS and 13.6% for AFK). On the AFK probability scale, the site-wide component accounted for 1.5% of total variance. Alternative transformations therefore affected the magnitude but not the direction of the difference. These comparisons identify differences in the organisation of predicted scores, rather than isolating biological contributions from differences in training objectives, negative sampling or calibration. The full-atlas variance partition reported in the main manuscript concerns a different score matrix.

#### S12.3. Site summaries and subsequent multi-family annotation

Across common sites, the KinCROSS site-wide score ($C_s$) and AFK ETD@10 showed a Spearman correlation of 0.24. ETD@10 is the sum of the ten highest AFK calibrated interaction probabilities at a site and was developed as a measure of confidence in kinase shortlists.

The annotation-gain cohort comprised 6,037 initially single-family sites on 2,236 substrate proteins, with 873 subsequent additional-family annotation events. Standalone AUROCs were 0.657 for $C_s$, 0.651 for the KinCROSS top-ten sigmoid sum, 0.573 for AFK ETD@10, 0.576 for mean AFK probability, 0.552 for mean AFK logit and 0.578 for the mean of the ten highest AFK logits.

Incremental predictive information was evaluated using five-fold substrate-protein-disjoint cross-validation, repeated five times (seeds 100–104). Models were L2-regularised logistic regressions ($C = 1$, maximum 3,000 iterations), with feature standardisation fitted within each training fold. Out-of-fold predictions were averaged across repeats. Covariates comprised log-transformed protein-level site, historical annotation and kinase-family totals, an indicator of whether the substrate was itself a kinase, log-transformed historical site-level kinase and kinase–substrate–site counts, and phosphoacceptor identity.

The covariate-only model achieved AUROC 0.668, increasing to 0.722 with $C_s$, 0.677 with ETD@10 and 0.723 with both scores. Adding $C_s$ to the covariate model containing ETD@10 increased AUROC by 0.045 (95% CI 0.027–0.063), whereas adding ETD@10 to the corresponding model containing $C_s$ changed AUROC by 0.001 (95% CI $-0.002$ to 0.004). Paired AUROC differences were evaluated using 1,000 substrate-protein bootstrap replicates (seed 11).

The analysis identifies complementary predictive information for retrospective annotation gain. ETD@10 was not specifically developed for this endpoint, predicted kinase-family size was not explicitly modelled, and the homology-excluded annotation-gain cohort contained only 12 events. These results do not establish biochemical phosphorylation by additional kinase families.

#### S12.4. Cellular detection breadth

Of the 165 matched phosphosite pairs described in Supplementary Note S6, 164 had AFK predictions available for both sites. The mean difference in cellular detection breadth between high-$C_s$ sites and matched controls was 4.50 cell lines (standardised difference 0.446, 95% CI 0.274–0.636). The corresponding ETD@10 difference was $-0.02$, with a Spearman correlation of 0.05 between the paired ETD@10 and detection-breadth differences.

The association between within-pair differences in $C_s$ and detection breadth was imprecise (regression slope 1.13, 95% CI $-0.22$ to 2.47). These results are descriptive, and the restricted matched cohort and reuse of some control sites limit interpretation of conditional associations.

#### S12.5. Fixed-site kinase and family attribution

Attribution comparisons were restricted to queries for which all candidate scores required for the corresponding comparison were available, without imputation of missing predictions. Scores were ranked directly, with random tie-breaking repeated 20 times per query (seed 5). Confidence intervals used 1,000 substrate-protein bootstrap replicates (seed 9), or 500 replicates for the combination comparisons.

Among 1,962 completely covered queries in the 12-candidate MAPK benchmark, top-1 recovery was 0.9% for KinCROSS, 26.4% for AFK and 29.1% for the January 2026 kinase-annotation-frequency reference. The paired AFK-minus-frequency difference was $-2.7$ percentage points (95% CI $-6.5$ to 0.9). Following kinase-wise score standardisation, AFK top-1 recovery was 8.1%, compared with 8.3% expected under random ranking. Standardisation changes systematic kinase preferences and does not independently establish their biological origin.

On 213 completely covered queries in the separate MAPK paralog retrieval task, top-1 recovery was 6.1% for KinCROSS, 42.3% for AFK, 40.8% for DeepKinZero and 46.9% for the training-frequency reference supplied with that benchmark.

For additional-family retrieval, 1,381 eligible queries were analysed. Mean reciprocal rank was 0.278 for KinCROSS, 0.441 for AFK, 0.417 for the historical family-popularity reference and 0.364 for motif scores. Family popularity was defined using the log-transformed number of unique family–substrate–site annotations in the January 2026 reference. Equal-weight combinations of standardised popularity and AFK scores achieved mean reciprocal rank 0.507, compared with 0.497 after adding KinCROSS. Thus, the incremental predictive contribution of KinCROSS was task-dependent and was not observed in this family-attribution comparison.

##### S12.6. Retrospective annotation prioritisation

The shared prediction universe contained 29,108,420 kinase–site combinations without January 2026 annotations. Among 4,331 overlap-screened experimental-source additions within this universe, top-decile recovery was 59.7% for KinCROSS and 78.6% for AFK.

For the logistic combination analysis, a predefined substrate-protein-disjoint training and evaluation split was used. Historical covariates comprised log-transformed January kinase annotation counts, site-level kinase counts and protein-level annotation counts. L2-regularised logistic regression models ($C = 1$) were fitted using training events and three million sampled unannotated training cells (seed 20261216). The held-out evaluation cohort comprised 2,085 experimental-source additions across 590 event-bearing substrate proteins.

Each method was evaluated using the same top-decile budget within its corresponding evaluation universe. The selection threshold was determined from the prediction-score distribution without reference to evaluation labels. Fractional weighting of tied scores at the threshold maintained the predefined selection budget.

Historical priors alone recovered 78.9% of additions. Combining priors with KinCROSS or AFK increased recovery to 86.8% and 89.3%, respectively. Combining priors with both predictors increased recovery to 91.9%. The paired improvement from adding KinCROSS to priors plus AFK was 2.7 percentage points (95% CI 1.5–3.9), calculated before rounding the individual recovery percentages. Confidence intervals were estimated using 2,000 bootstrap resamples of evaluation-event substrate proteins (seed 20261216).

##### S12.7. Scope and interpretation

The comparisons were conducted using released AFK predictions without retraining either predictor. AFK training and test identifiers were unavailable, preventing systematic assessment of overlap with its development data. The coverage restriction to experimentally catalogued serine/threonine sites and differences in model training and calibration limit interpretation as an independent head-to-head benchmark.

Nevertheless, the shared family-associated organisation of interaction scores and the incremental predictive information provided by the KinCROSS site-wide component support complementary uses of the two predictors. The comparisons do not establish superior exact-kinase attribution by KinCROSS or validate its predictions at sites outside the AFK release.

#### Supplementary Figure Legends

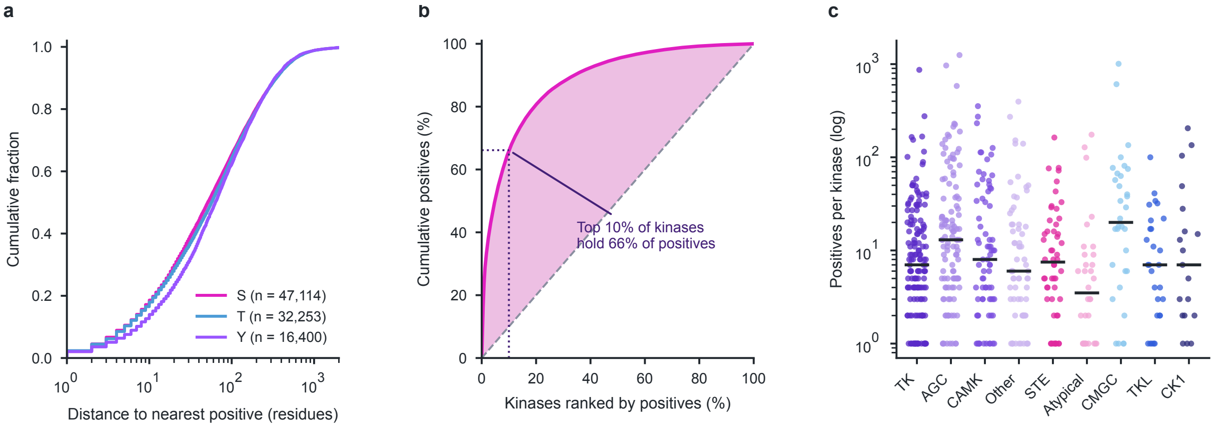

**Supplementary Fig. S1 | Composition of the training corpus. a,** Empirical cumulative distribution of the distance (in residues) from each negative-labelled site to the nearest annotated positive site on the same substrate protein, for serine (n = 47,114), threonine (n = 32,253) and tyrosine (n = 16,400) negatives in the training partition. **b,** Concentration of positive records across kinases: kinases are ranked by their number of positives and the cumulative share of positives is plotted against the share of kinases; the top 10% of kinases hold 66% of positives (dashed diagonal, equal distribution). **c,** Number of positive records per kinase (log scale) for each Manning kinase group; horizontal bars mark group medians and points are individual kinases. Negative labels denote unannotated alternative positions and are not experimentally demonstrated non-substrates.

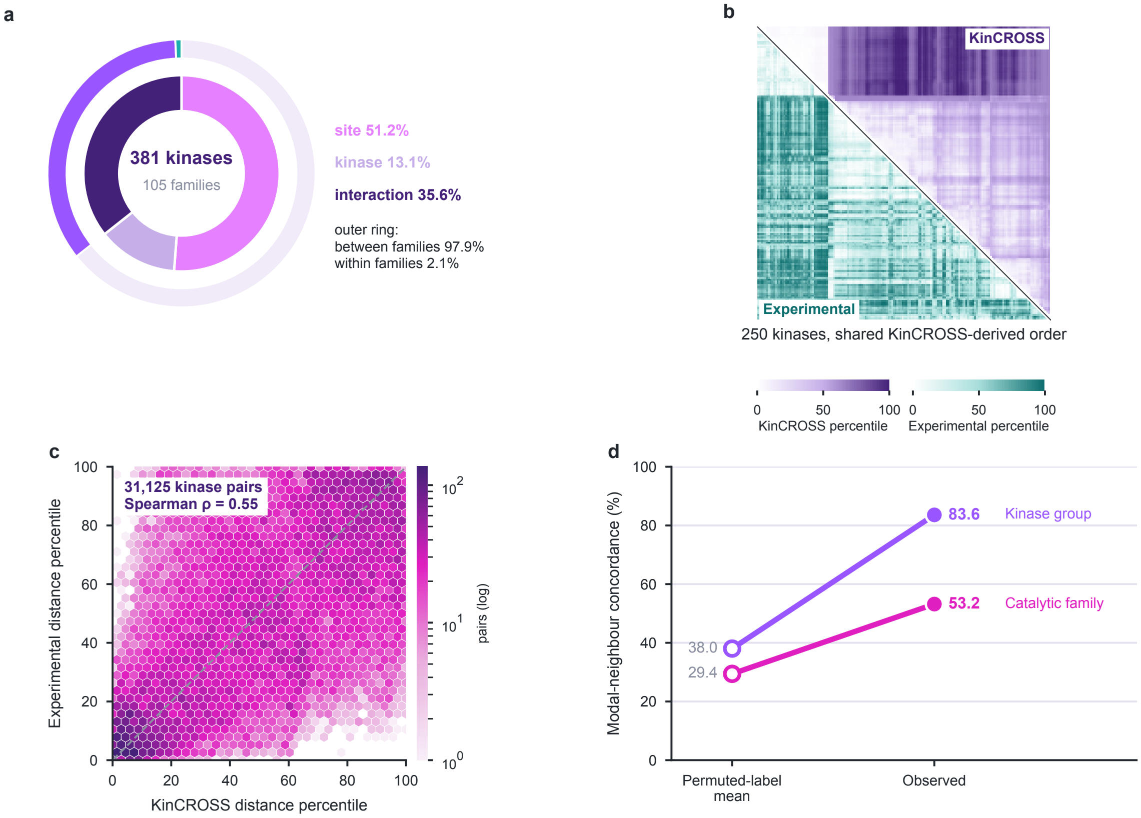

**Supplementary Fig. S2 | Agreement between predicted and experimental kinase specificity distances.** **a,** Nested variance decomposition of the 381 kinases mapped to 105 catalytic families (site 51.2%, kinase 13.1%, interaction 35.6%); the outer ring splits interaction variance into between-family (97.9%) and within-family (2.1%) components. **b,** Distances among 250 experimentally matched kinases in a shared average-linkage order derived from KinCROSS interaction-profile correlation distances. Upper triangle, KinCROSS distance; lower triangle, experimental cosine distance; each metric is converted separately to empirical percentiles over 31,125 pairs. **c,** Hexagonal-bin density of KinCROSS versus experimental distance percentiles for all 31,125 kinase pairs (Spearman $\rho = 0.55$; the dashed line marks equal percentiles). Across the 30,434 pairs from different catalytic families the correlation is $\rho = 0.524$. **d,** Five-neighbour modal-label concordance for kinase groups (83.6%) and catalytic families (53.2%) versus the mean of 200 label permutations (38.0% and 29.4%). Concordance describes neighbourhood organisation and is not exact kinase attribution.

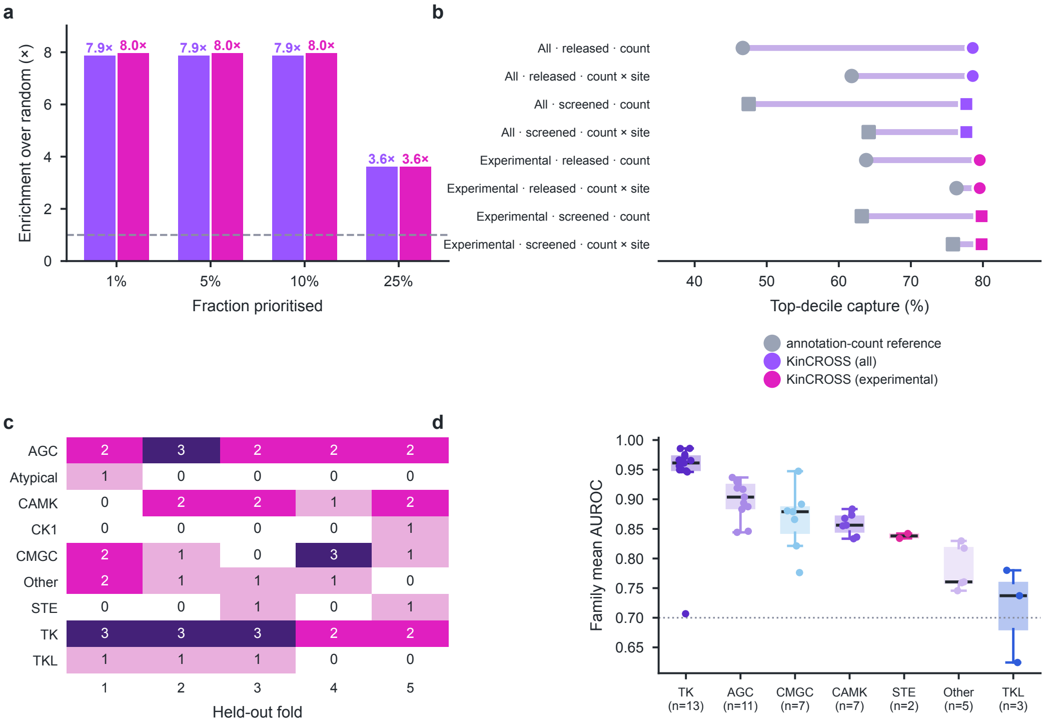

**Supplementary Fig. S3 | Additional details of cross-family transfer and retrospective prioritisation.** **a,** Enrichment over uniform selection of subsequently curated additions (all sources, purple; experimental sources, pink) among the top 1%, 5%, 10% and 25% of KinCROSS-ranked pairs; the dashed line marks no enrichment. **b,** Top-decile capture of subsequently curated additions by KinCROSS and by January annotation-count references (kinase count; kinase-by-site count) for the released and overlap-screened populations (circles, released; squares, screened). Source and screening populations differ and are stated in the Source Data; points carry no uncertainty intervals. **c,** Number of withheld catalytic-family labels per Manning group in each of the five test folds. **d,** Family-mean AUROC for the 50 withheld families by Manning group (points, families; boxes, interquartile range; centre line, median; dotted line, AUROC 0.70). Group composition differs between folds, and the display does not isolate the cause of fold-to-fold differences.

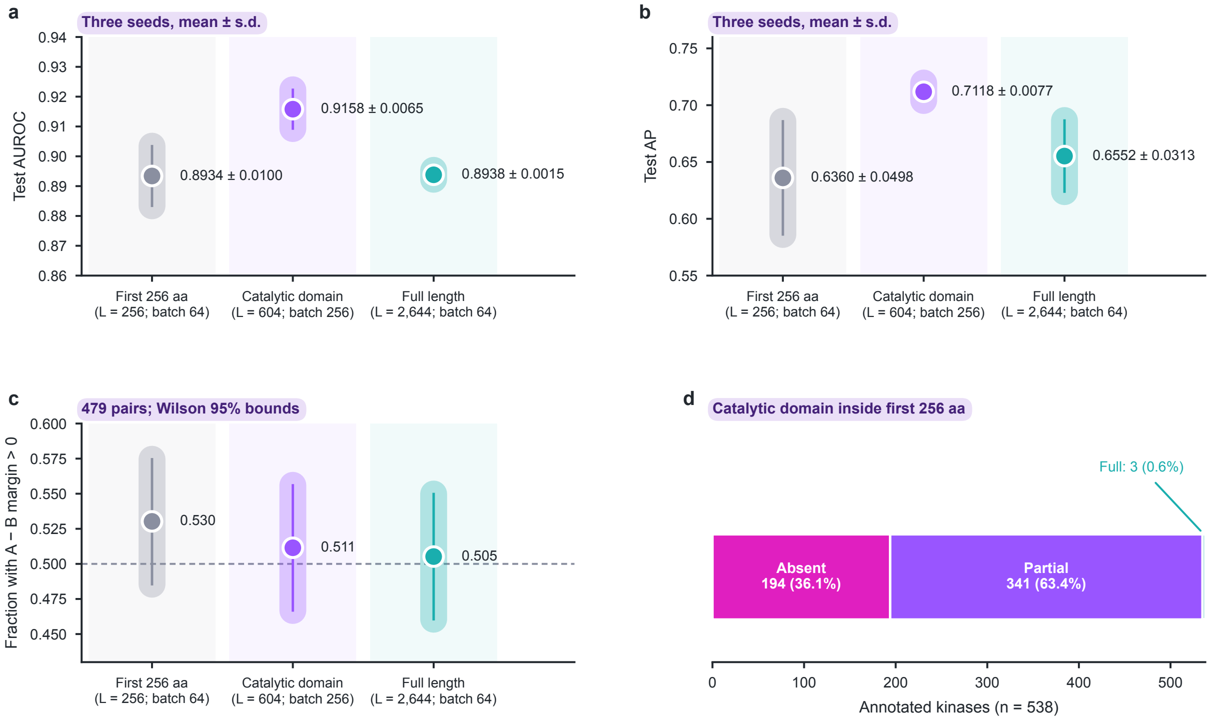

**Supplementary Fig. S4 | Kinase-input configuration and preference between annotated-positive pairs.**

**a,b,** Reported three-seed test AUROC (a) and AUPRC (b), shown as means with one standard deviation, for first-256, complete catalytic-domain and full-length inputs. Values are taken from Supplementary Table S8; individual seed points are not reconstructed. Input lengths and batch sizes are indicated beneath each configuration, so this compares complete configurations rather than isolating domain coverage. **c,** Fraction of 479 pairs with positive three-seed mean candidate-A-minus-B logit margin, with descriptive Wilson 95% bounds. Both candidates were annotated positives at the same site; this is score preference, not correct upstream-kinase attribution. The domain-minus-first-256 mean margin was $-0.0086$. These descriptive bounds do not account for possible pair dependence or training exposure. **d,** Reported domain-coverage counts for the 575-training-kinase roster: absent 194, partial 341 and full 3 among 538 annotated kinases, plus 37 without a domain annotation. Coverage tallies are reported evidence, not a new independent reconstruction.

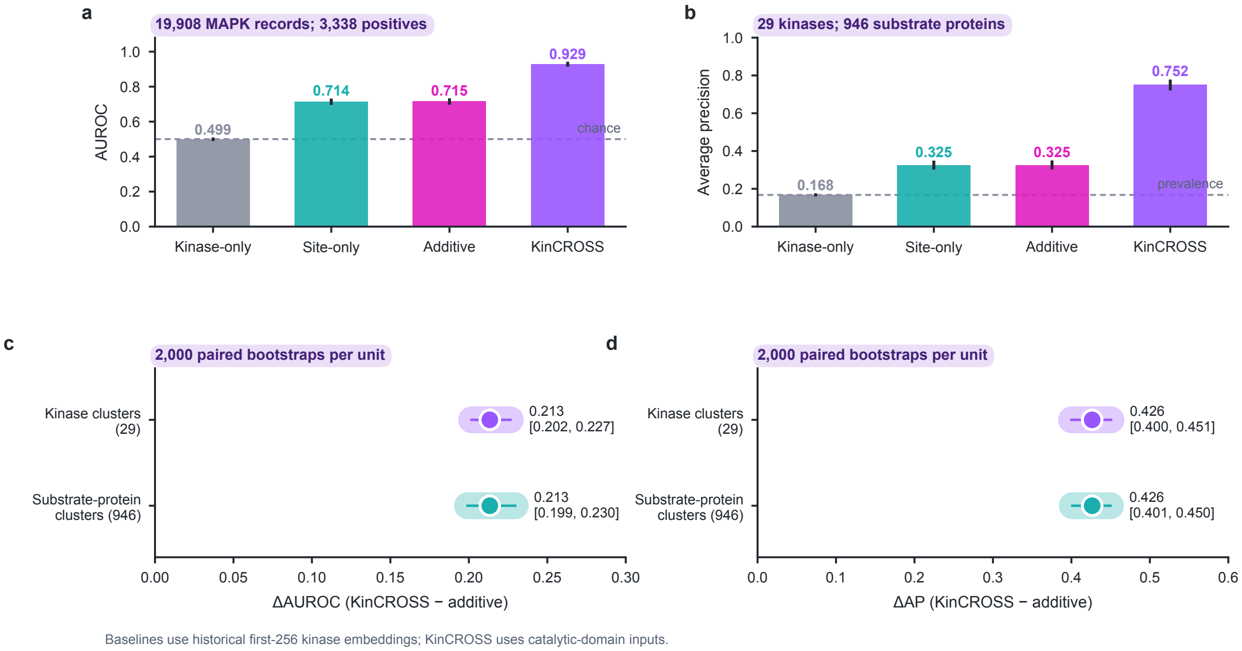

**Supplementary Fig. S5 | Released KinCROSS compared with previously fitted non-interacting references.** **a,b,** AUROC and average precision for the kinase-only, site-only, additive and KinCROSS predictors on the same 19,908 MAPK test records (3,338 site-label positives; 29 kinase accessions; 946 substrate proteins). Coordinates, central residues and labels match across saved exports. The evaluation includes accessions outside the released human atlas and differs from the 8,944-record common competitor cohort in Supplementary Fig. S13b. Points and intervals are observed metrics and 95% intervals from 2,000 kinase-cluster resamples. Dashed lines mark AUROC 0.5 and positive prevalence 3,338/19,908 for AP, respectively. **c,d,** Paired KinCROSS-minus-additive differences under kinase and substrate-protein clustering; zero marks no difference. All intervals replay the original recipe: sorted cluster identifiers, sampling a full set of clusters with replacement for each of 2,000 replicates, and NumPy seed $20261026 + i$ for replicate $i = 0, \ldots, 1999$. The same resampled rows are used for both predictors. Predictions remain fixed; no models are refitted. The additive reference is a previously fitted class-balanced, L2 logistic model of concatenated mean-pooled kinase/site embeddings. Baseline kinase features use the historical first-256 representation, whereas KinCROSS uses catalytic-domain inputs and a different readout. These results compare full pipelines, do not isolate the contribution of attention, and do not establish exact upstream kinase attribution. Source Data contain every matched prediction and the paired estimates for both clustering units.

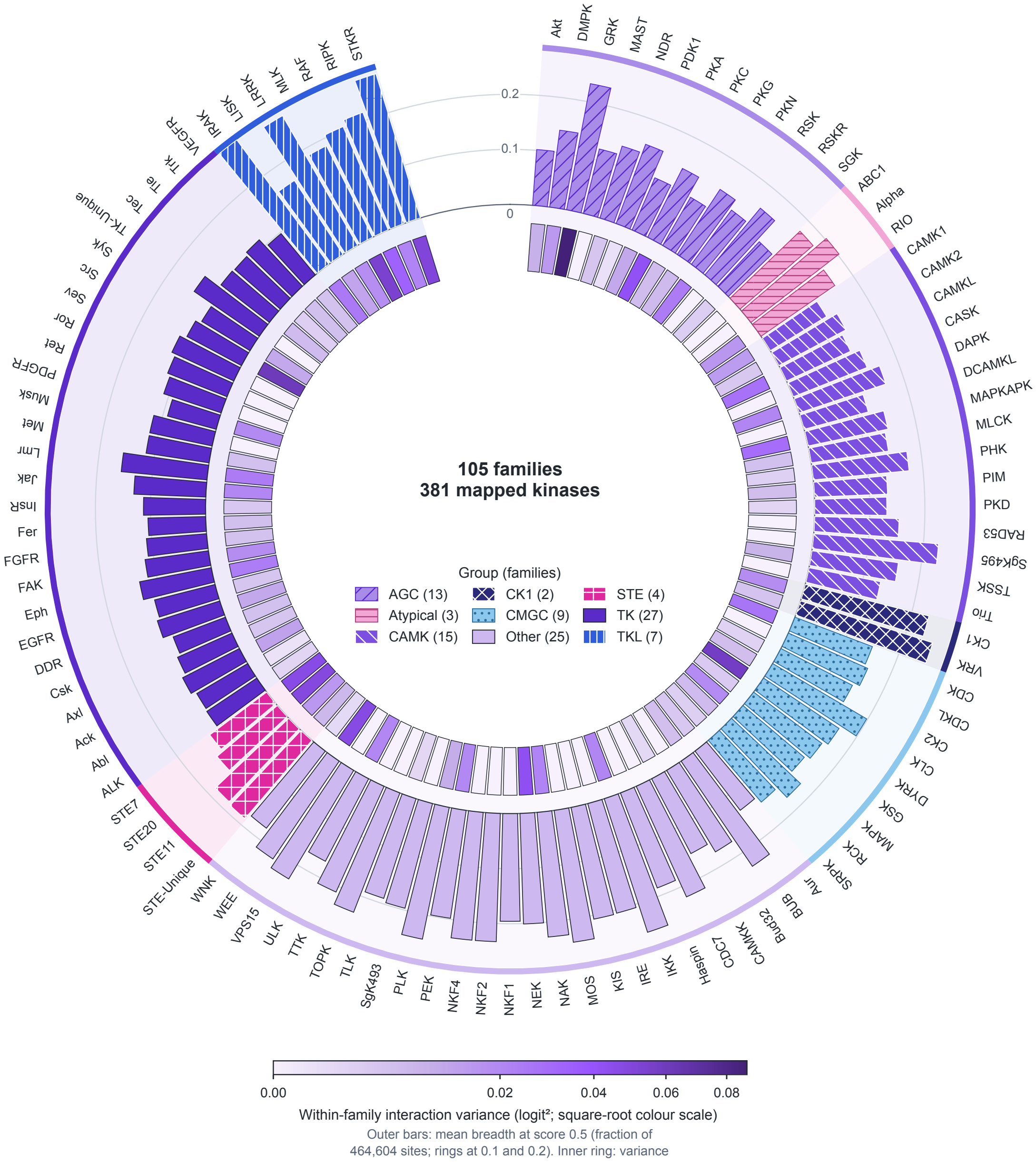

**Supplementary Fig. S6 | Family compatibility breadth and interaction variation.** Outer bars give mean member-kinase breadth at uncalibrated ensemble score 0.5 across 105 families and 381 mapped kinases. The central ruler calibrates radial bar length as a fraction of atlas sites. Families are ordered by group and name, not phylogeny. Colours and hatches redundantly indicate groups. The inner ring shows within-family interaction variance in squared logit units over all 464,604 sites, with square-root colour normalisation over the full observed range; no high-variance families are clipped. Singleton variance is zero by construction, not evidence of perfect attribution. Exact values are provided in the Source Data.

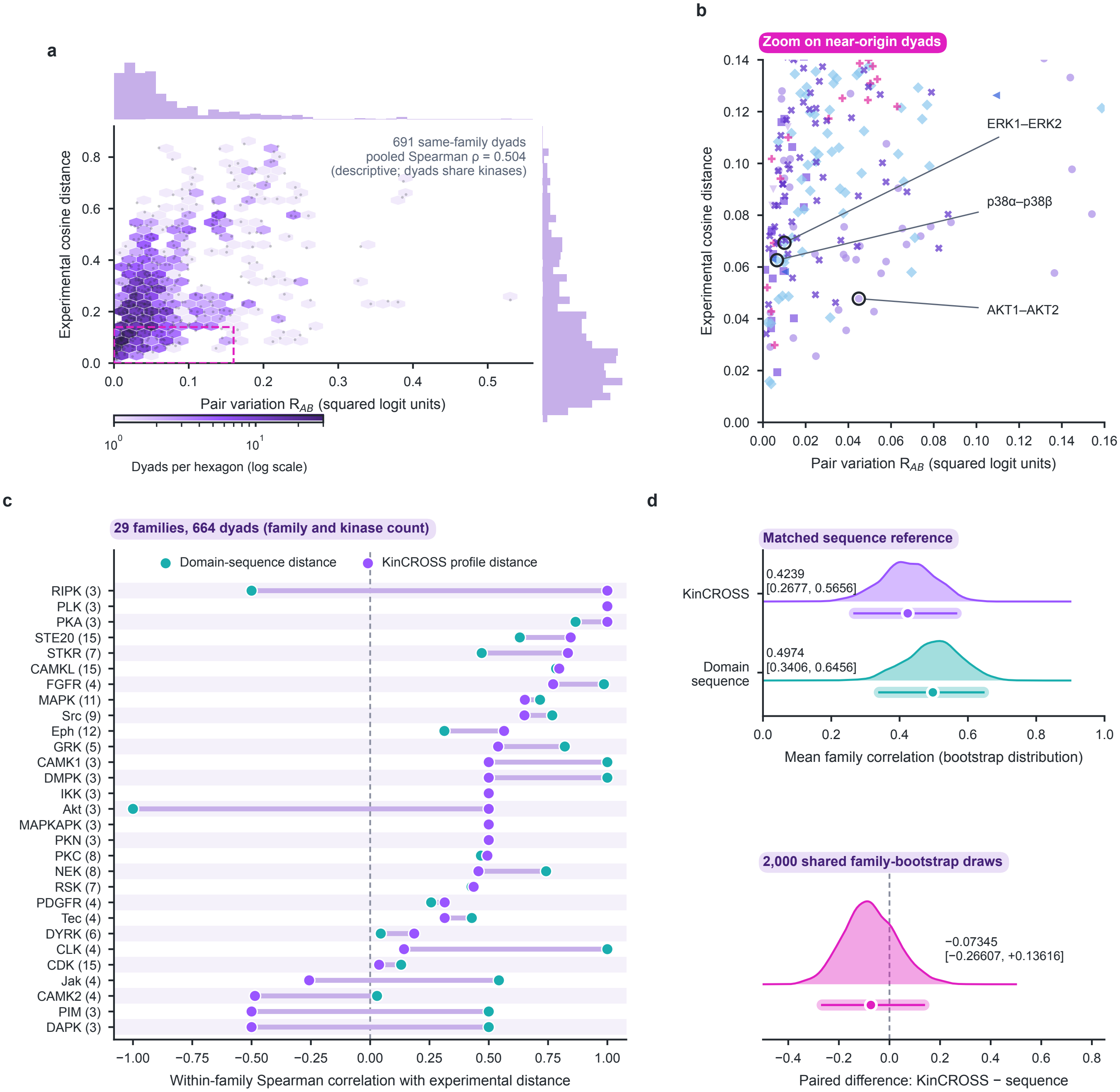

**Supplementary Fig. S7.** Detailed legend on the following page.

**Supplementary Fig. S7 | Model pair variation and family-level biochemical agreement.** **a,b,** Pair variation $R_{AB} = \mathrm{Var}_s(\gamma_{As} - \gamma_{Bs})$ versus experimental specificity-profile cosine distance for 691 same-family dyads among 250 kinases, with a local zoom. The pooled correlation 0.504 is descriptive because dyads share kinases. **c,** Within-family Spearman correlations between KinCROSS interaction-profile correlation distance and experimental cosine distance, alongside saved domain-sequence distance (1−global sequence identity). The identical 664 dyads in 29 families with at least three kinases are used for both predictors; the other 27 dyads in a are two-member-family pairs. Labels give family and kinase count. Eleven families have only three kinases. Points do not have independent-dyad confidence intervals. **d,** Equal-family-weighted mean correlations (KinCROSS 0.4239; sequence 0.4974) and their paired difference −0.07345 (95% CI −0.26607 to +0.13616). Intervals use 2,000 shared catalytic-family bootstrap resamples (seed 20261121), not individual-pair resampling. Panel a's variation statistic differs from the profile correlation distance in c/d. No advantage over sequence identity is established. Exact pairs, family values and draws are in Source Data; no model execution or sequence realignment was performed.

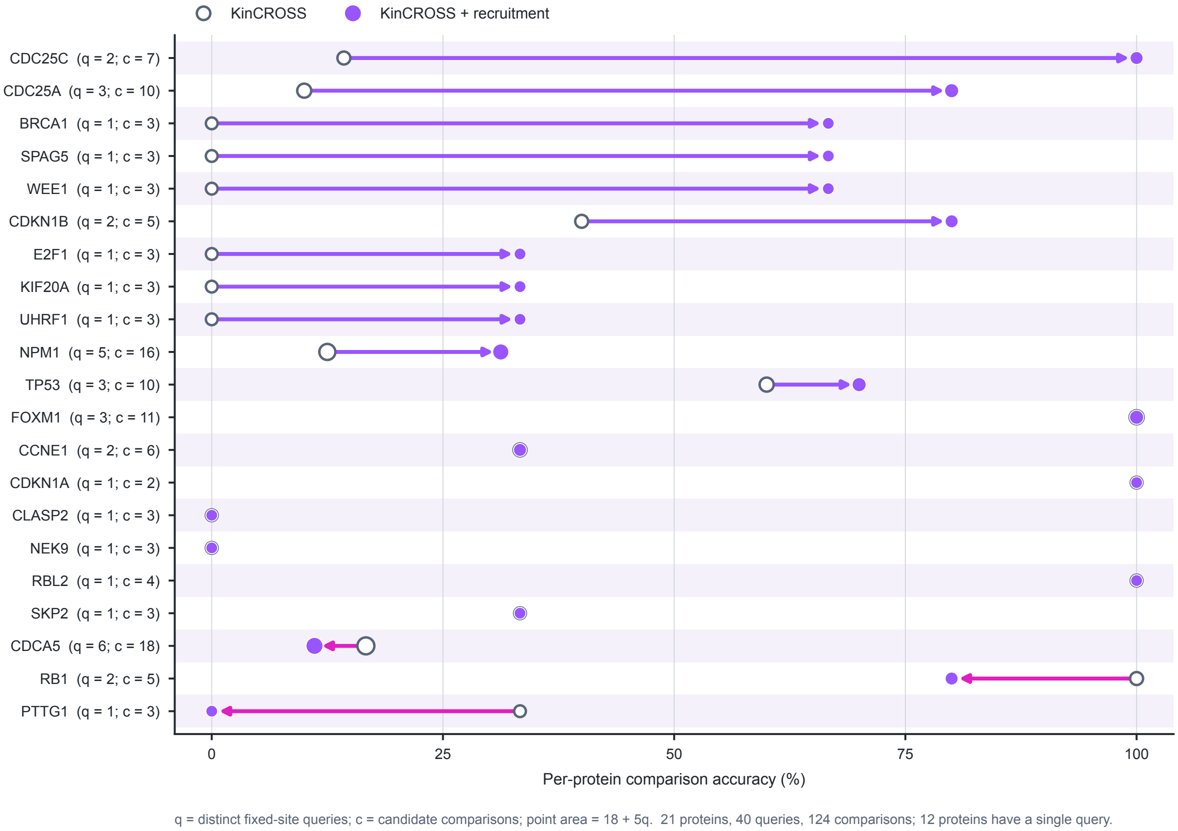

**Supplementary Fig. S8 | Recruitment comparison with explicit per-protein sample counts.** KinCROSS and KinCROSS-plus-recruitment accuracies for all 21 substrate proteins, labelled by gene symbol. Connectors join the same protein. Labels give distinct fixed-site query counts ($q$) and candidate-comparison counts ($c$); point area is $18 + 5q$ squared points. Overall there are 40 queries and 124 comparisons; 12 proteins have only one query. Per-protein percentages are descriptive and not calibrated protein-level effects. Aggregate recruitment-alone and annotation-frequency references and stored substrate-bootstrap intervals are shown in Fig. 4e. Exact counts and accuracies are in `Supp10_recruitment` Source Data.

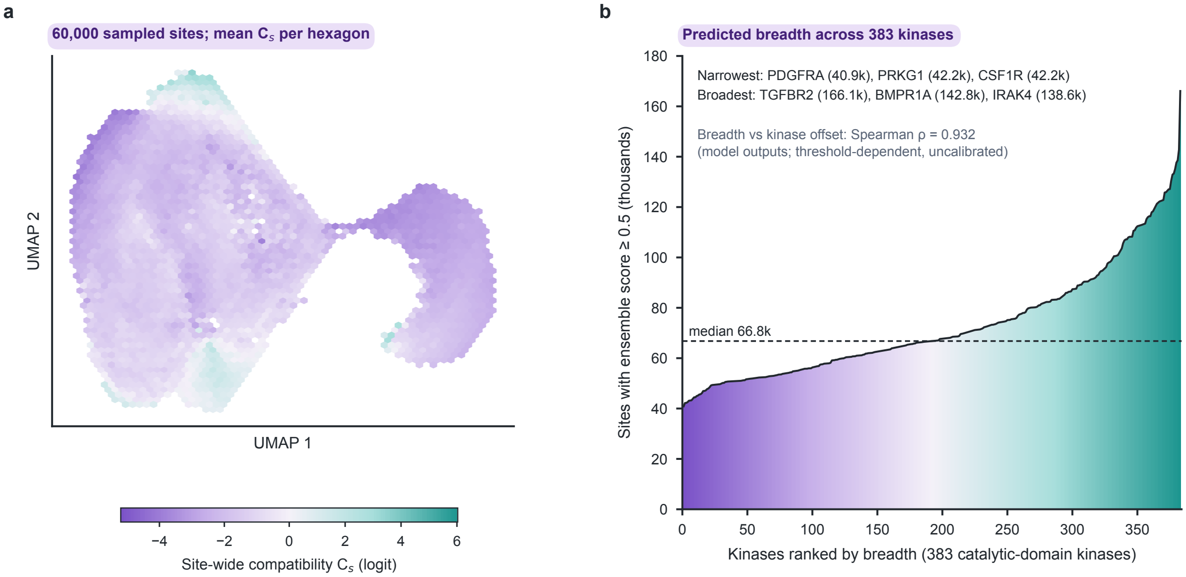

**Supplementary Fig. S9 | Exploratory views of the KinCROSS compatibility landscape. a,** UMAP [28] of 60,000 sites sampled proportionally by residue type and site-wide compatibility quintile from 464,604 atlas sites, coloured by site-wide compatibility over its full sampled range. Each 383-kinase interaction profile has site and kinase main effects removed, is L2-normalised, projected onto 50 principal components (98.72% retained variance), and embedded with UMAP (30 neighbours, minimum distance 0.25, 300 epochs, seed 20261120). The colour gradient is a descriptive association; it does not show that the removed site main effect drives the embedding or establish biological hub sites. **b,** Predicted breadth across all 383 catalytic-domain kinases, ranked by the number of sites with ensemble score at least 0.5 (frozen logit at least zero). Colours follow the lavender–teal figure palette. The threshold is uncalibrated and breadth does not establish biological generalism, specialism or cellular upstream kinase identity. The breadth–kinase-offset Spearman correlation (0.932) describes model outputs, not an independent biological validation.

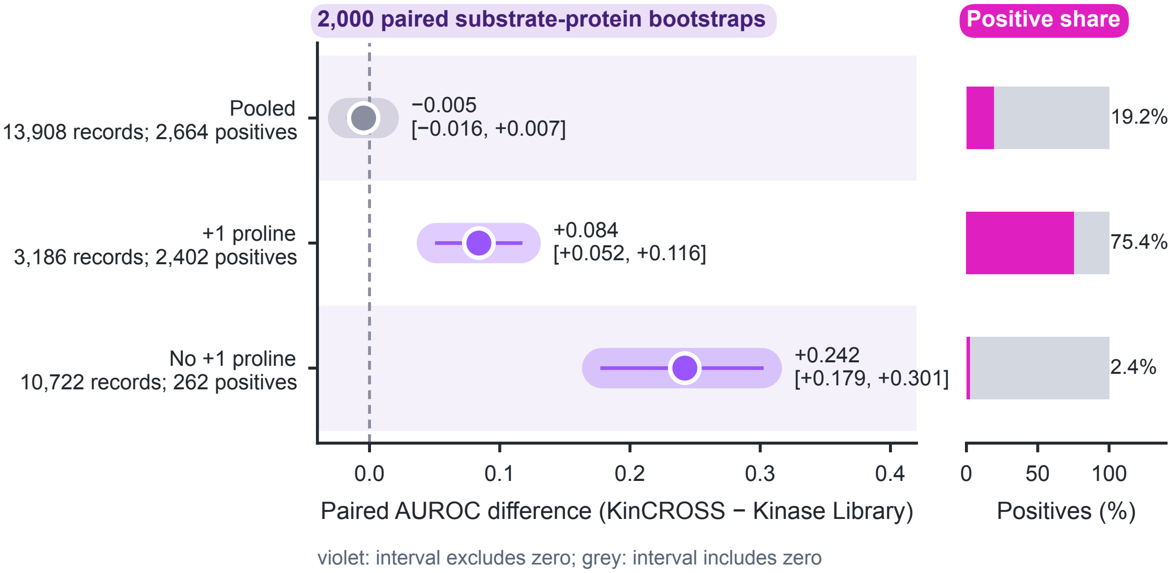

**Supplementary Fig. S10 | Motif-stratified classification on the separate cached Kinase Library cohort.** Paired AUROC differences (KinCROSS minus Kinase Library) for 13,908 cached-inference records, with 2,664 positives, and its +1-proline (3,186 records; 2,402 positives) and non-proline (10,722 records; 262 positives) strata. Whiskers use the 2,000 paired substrate-protein bootstrap resamples (seed 20261121). This cohort differs from the 8,944-record direct-atlas common-method intersection in Supplementary Fig. S13b and from fixed-site retrieval in Fig. 6a,b. Right bars: share of positives in each stratum (2,664/13,908; 2,402/3,186; 262/10,722). Stratified and pooled AUROCs address different questions; no fusion or universal superiority is implied.

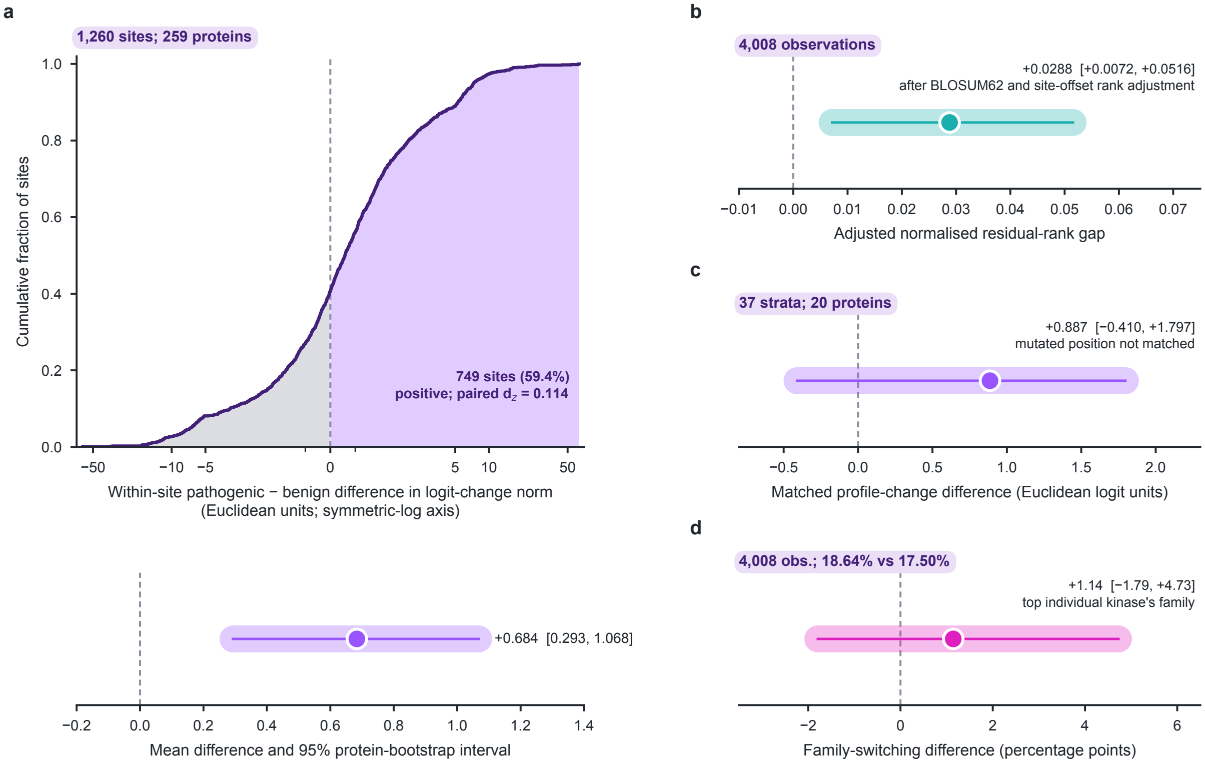

**Supplementary Fig. S11 | Exploratory sequence-variant sensitivity of predicted compatibility profiles.** The historical matched variant cohort is scored with released KinCROSS without mutant-specific structural modelling. Central-phosphoacceptor-destroying substitutions are excluded. **a,** Empirical cumulative distribution of all 1,260 within-site pathogenic-minus-benign differences in the Euclidean norm of the 383-kinase logit change, from 259 proteins. Positive differences occur at 749 sites (59.4%); mean 0.684 (10,000-replicate protein-bootstrap 95% CI 0.293–1.068); paired $d_z = 0.114$. A separate point-and-interval axis shows the mean difference; site-independent nominal tests are omitted. **b,** Normalised residual-rank gap after rank adjustment for BLOSUM62 and absolute site offset across 4,008 observations; the adjustment is recomputed in protein bootstrap replicates (95% CI 0.00715–0.05156). **c,** Same-site, same-substitution-class sensitivity: 37 strata from 20 proteins, mean 0.887 (95% CI $-0.410$ to $+1.797$). Mutated residue position is not matched; exact-position matching yields no eligible strata. **d,** Difference in switching of the highest-scoring individual kinase's family: 18.64% versus 17.50%, or $+1.14$ percentage points (protein-bootstrap 95% CI $-1.79$ to $+4.73$). This is not switching of the highest family-average score. Axes in b–d have distinct units and are not directly comparable. These model-score changes do not demonstrate mutant structural effects, independent pathogenicity effects, signalling rewiring or direct kinase reassignment (Supplementary Note S8).

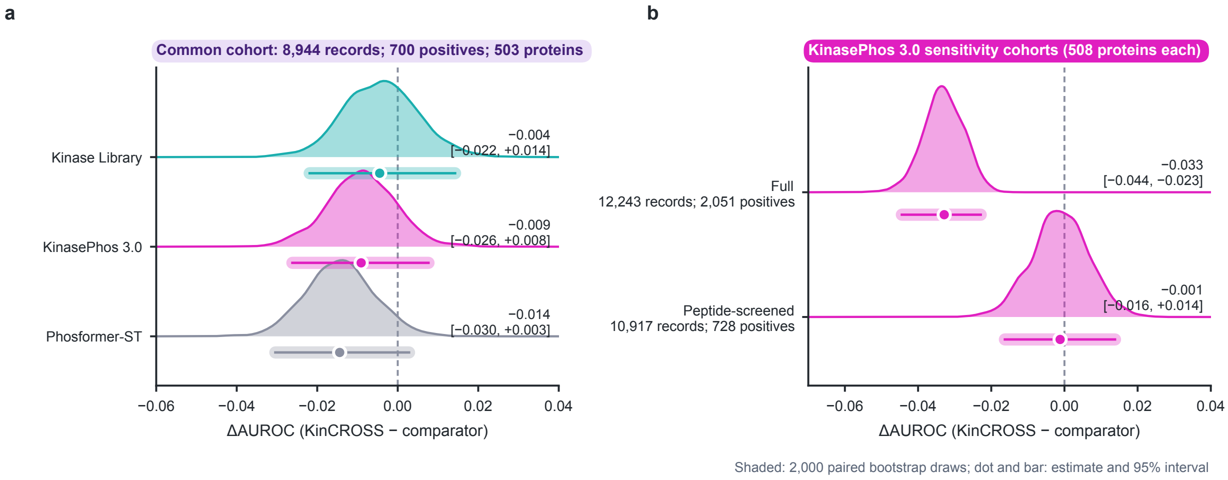

**Supplementary Fig. S12 | Paired AUROC differences for the benchmark classification populations.** **a,** KinCROSS minus Kinase Library, KinasePhos 3.0 and Phosformer-ST on the same 8,944 complete records used for the AP half-eyes in Supplementary Fig. S13b (700 positives; 503 proteins). **b,** KinCROSS minus KinasePhos on the full 12,243-record population and the 10,917-record positive-source-peptide-screened population (2,051 and 728 positives; 508 proteins each). Points and horizontal intervals are paired differences and percentile 95% intervals from 2,000 substrate-protein bootstrap draws (seed 20261121). Zero marks equal AUROC. These differently selected cohorts are kept separate, and the overlap proxy is not proof of independent training. All values and draws are in Source Data.

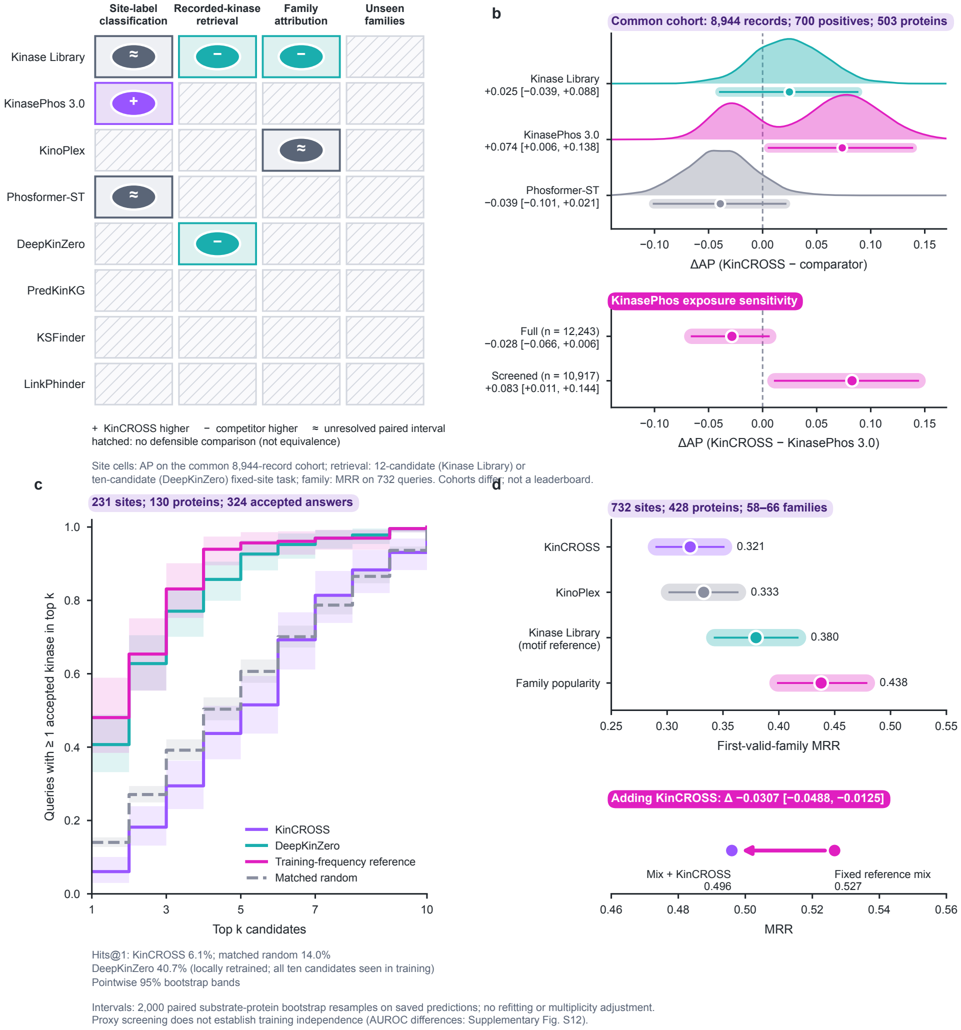

**Supplementary Fig. S13 | Task-specific benchmarking of KinCROSS against published predictors.** (a) Evidence map for eight tools across four tasks. Site-label cells summarise average precision on the common 8,944-record cohort; recorded-kinase cells use the 12-candidate fixed-site task for Kinase Library and the ten-candidate native task for DeepKinZero; family cells use mean reciprocal rank on 732 queries. Symbols indicate KinCROSS higher, competitor higher or an unresolved paired interval; hatched cells indicate that no defensible comparison could be made, not equivalent performance. Cells use distinct task-specific cohorts and are not a pooled leaderboard. No common external unseen-family benchmark was established. (b) Paired average-precision differences with their bootstrap distributions on the 8,944-record cohort, and the KinasePhos 3.0 sensitivity analysis on its full and screened cohorts. (c) Cumulative Hits@k curves on 231 phosphosites. (d) Family-attribution mean reciprocal rank on 732 sites, and the effect of adding KinCROSS to the fixed reference mix. Further detail is in Supplementary Note S11 and Supplementary Fig. S12. Intervals use 2,000 paired substrate-protein bootstrap resamples conditional on saved predictions, without refitting or multiplicity adjustment.
